# Decoding context-specific DNA methylation from local chromatin across human tissues and cancers

**DOI:** 10.64898/2026.12.16.774684

**Authors:** Zihao Ding, Yuan Xu, Yurong Qin, Maolin Wang, Songhao Liu, Yuzhi Yuan, Pengyu Chen, Jilong Cong, Yanze Niu, Zhiyuan Yang, Yingying Yu, Dayu Hu, Xicheng He, Changwei Lin, Ziwei Su, Chi Sum Leung, Hao Li, Xiangtao Li, Chang Ye, Tianchi Lu

**Affiliations:** School of Mathematics and Statistics, Lanzhou University, Lanzhou 730107, China; School of Medicine, The Chinese University of Hong Kong, Hong Kong, China; Shenzhen Polytechnic University, Shenzhen, China; City University of Hong Kong, Hong Kong, China; Cuiying Honors College, Lanzhou University, Lanzhou 730107, China; Northeastern University, Shenyang, China; The Hong Kong Polytechnic University, Hong Kong, China; Jilin University, Changchun, China

**Keywords:** DNA methylation, chromatin accessibility, context-specific methylation, deep learning, ASCA–meQTL, pan-cancer methylome atlas, zero-shot epigenomic transfer

## Abstract

DNA sequence provides a baseline for methylation prediction, whereas local chromatin profiles contain information about tissue and tumour state. We investigated whether combining these inputs supports single-CpG prediction across biological contexts. Because DNA methylation and local chromatin are bidirectionally coupled at steady state, we asked how well a 10-kb chromatin neighbourhood predicts context-specific single-CpG methylation. Conditioning compact sequence decoders (ChromaMethyl, 0.31–1.54 M parameters) on local chromatin outperformed 40–78 M sequence-only models across 38 human cell types and exceeded a matched 10-kb sequence-only control. Without retraining, ChromaMethyl outperformed a chromatin-matched gradient-boosted baseline across 19/19 external samples and recovered differential methylation direction across 20/20 within-donor tissue pairs. Supplying allele-specific chromatin accessibility improved regulatory variant prediction over sequence-only and ATAC-conditioned baselines (*r* = 0.650). Across 404 TCGA tumours (23 cancer types), an ATAC-conditioned decoder generalized to unseen cancer lineages (*ρ* = 0.841), captured cross-sample variation on top variable CpGs (*r* = 0.399), and outperformed per-donor retrained DeepMethylation across 16/16 BRCA donors (AUROC 0.939 versus 0.796). Perturbation and sparsity tests identify limitations under acute 24-h chromatin loss, sparse single-cell ATAC-seq and within-cancer patient heterogeneity.

## 1 Introduction

CpG cytosine methylation records developmental lineage, *cis*-regulatory enhancer competence, transcriptional silencing and somatic tumour heterogeneity [1–3]. Base-resolution methylomes anchor cell-type deconvolution [4–6], epigenetic clocks [7], methylation quantitative trait locus (meQTL) mapping [8–10] and pan-cancer taxonomy [1,11]. Across consortium resources including IHEC, ENCODE, Roadmap Epigenomics, BLUEPRINT, EN-TEx and TCGA [12–18], however, epigenomic profiling remains structurally asymmetric: chromatin accessibility (ATAC-seq or DNase-seq) and core histone modifications (H3K27ac, H3K4me1, H3K27me3) are widely available across primary tissues and clinical tumours that lack paired whole-genome bisulfite sequencing (WGBS) or methylation arrays [11,12,19–22].

Existing predictive frameworks use different sources of information. Sequence-only models, including DeepCpG [23], CpG Transformer [24], 40.3 M-parameter Melody [25], Enformer [26] and 78.16 M-parameter Wreath [27], use genomic sequence to predict methylation. Multi-output models can learn differences among predefined cell types, but a fixed output cannot distinguish samples with identical sequence inputs. Matrix-based epigenomic imputers such as ChromImpute [28], PREDICTD [29], Avocado [30] and eDICE [31] reconstruct 25–200-bp binned tracks from observed assay compendia. Their inputs and resolution differ from the sequence-conditioned, single-CpG transfer setting studied here. More recent cross-modal approaches target complementary tasks: Corgi [32] conditions 524-kb sequence models on whole-transcriptome RNA-seq at 64-bp resolution, Methven [33] predicts relative SNP methylation shifts from DNA language embeddings and ATAC-seq, MethylSeqNet [34] predicts chromatin accessibility and transcription from DNA methylation in the reverse direction, scBOND [35] translates between single-cell transcriptomes and methylomes, and per-sample classifiers such as DeepMethylation [36] provide a reference for methylation classification within individual samples.

DNA methylation and chromatin state are bidirectionally coupled. At steady state, this relationship motivates the use of local chromatin profiles as predictors of context-specific methylation. Here we ask how much dynamic single-CpG methylation is encoded within a 10-kb local chromatin neighbourhood across normal cell types, solid organs, genetic variants and primary cancers, and how predictive performance varies across these settings (**Fig. 1a,b**). ChromaMethyl adapts one compact 10-kb encoder–decoder backbone (0.31–1.54 M parameters; Supplementary Note 1) to three input regimes: multi-mark ENCODE chromatin tracks for the 39-cell-type normal panel (ChromaMethyl-multi, M3), a cell-type-agnostic four-mark decoder for zero-shot organ transfer and allelic variant analysis (ChromaMethyl-8ch, 8ch→1), and a single-track ATAC decoder for pan-cancer tumours where histone ChIP-seq is unavailable (ChromaMethyl-ATAC, 5ch). Pairing these models with matched 10-kb sequence-only controls (M0 and 4ch), chromatin-matched tabular models (Ridge and HistGBM) and published sequence or epigenomic baselines (Wreath, Melody, DeepMethylation and Methven), we map both the performance and limitations of steady-state chromatin-conditioned decoding (Supplementary Notes 1–5, Supplementary Figs. 1–10 and Supplementary Tables 1–24).

**Fig. 1.**
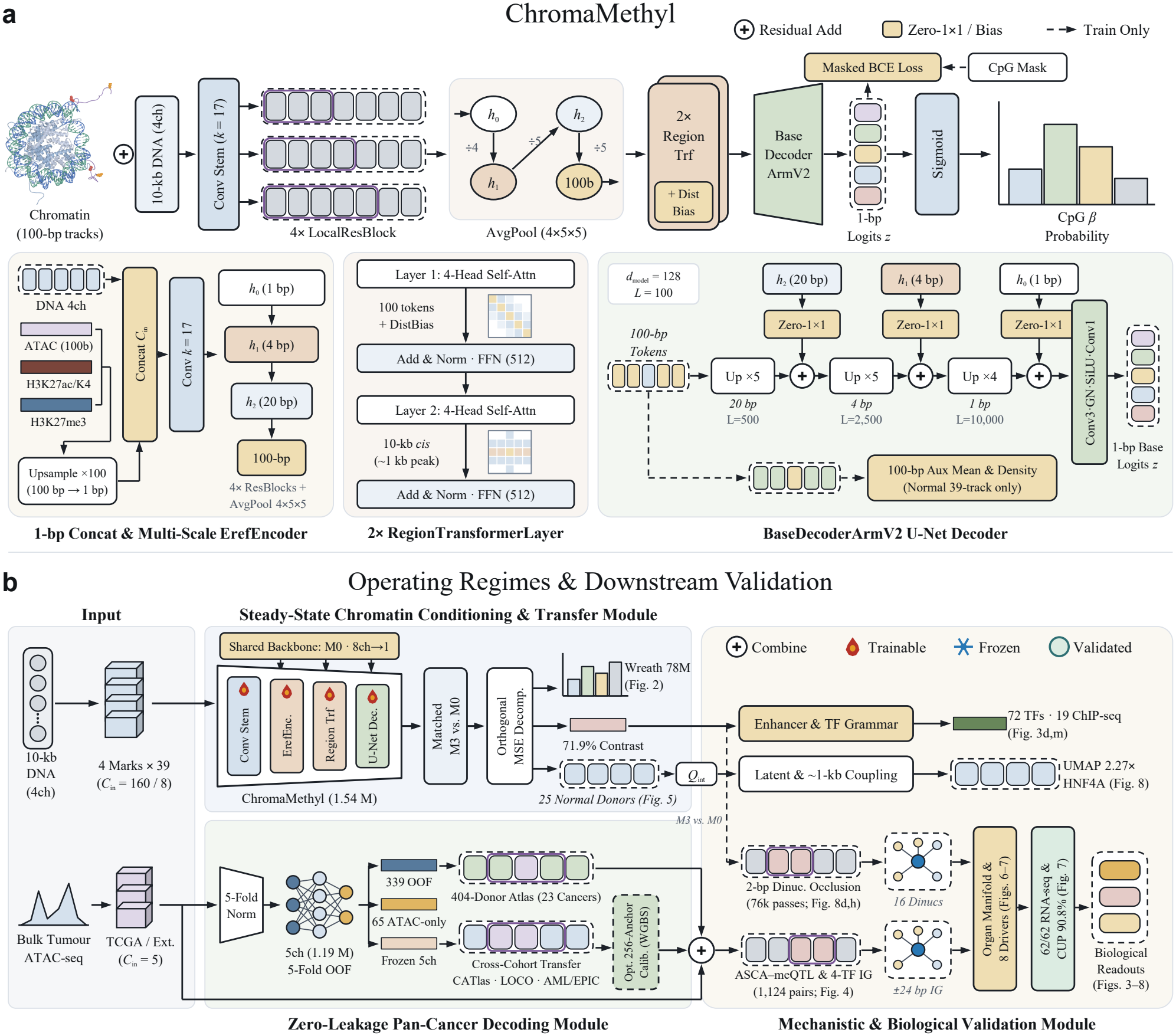
ChromaMethyl architecture, operating regimes and downstream validation (a–b). **a**, End-to-end 10-kb architecture: GRCh38 DNA (4ch) and 100-bp chromatin tracks (upsampled × 100 to 1-bp resolution) are concatenated (*C*_in_ ∈ {160, 8, 5}) and processed through a wide-kernel convolutional stem (Conv *k* = 17), four LocalResBlock stages interleaved with AvgPool (4 × 5 × 5; retaining multi-scale skips *h*_0_ [1 bp], *h*_1_ [4 bp] and *h*_2_ [20 bp]), two 4-head RegionTransformerLayer blocks (*d*_model_ = 128, *L* = 100, FFN 512) with learned DistanceBias capturing ∼1-kb *cis*-coupling, and a BaseDecoderArmV2 U-Net decoder fusing *h*_2_*/h*_1_*/h*_0_ to base-resolution CpG *β* probabilities. **b**, Three operating modules sharing one compact backbone (*<* 7 GB GPU memory): steady-state chromatin conditioning and zero-shot transfer across 39 normal cell types and 25 five-modality donors, zero-leakage 404-donor pan-cancer decoding across 23 TCGA cancers, and mechanistic *cis*-grammar, ASCA–meQTL and latent-coupling validation. Complete cohort inventory appears in Supplementary Table 1.

## 2 Results

### 2.1 Local chromatin improves methylation prediction over DNA-only baselines

To quantify how much context-specific methylation variation lies beyond germline DNA sequence, we benchmarked our 1.54 M-parameter four-mark ChromaMethyl panel model (M3: 10-kb DNA plus 100-bp ATAC-seq, H3K27ac, H3K4me1 and H3K27me3) against matched DNA-only M0 (identical 1.54 M architecture with chromatin channels zeroed) alongside two larger DNA-only reference models: 40.3 M-parameter Melody [25] and 78.16 M-parameter Wreath [27] (**Fig. 2a–n**, Supplementary Fig. 1, Supplementary Tables 2,5,6,10). Across all 38 exact-matched GSE186458 primary human cell types on held-out chr8/9, ChromaMethyl improves every individual track (38/38 wins over both Wreath and Melody; paired Wilcoxon *P <* 10^−10^; Supplementary Table 5), raising macro Spearman correlation to 0.7615 (0.9433 AUROC, 0.1394 MAE) versus 0.7239 for released 1M-step Melody (0.9221 AUROC, 0.1496 MAE), 0.7028 for 78.16 M Wreath (0.9119 AUROC, 0.1410 MAE) and 0.6968 for matched M0 (**Fig. 2a**). Per-track improvements span every developmental lineage, from hematopoietic B cells, T cells, NK cells, monocytes and granulocytes to hepatocytes, cardiomyocytes, vascular endothelia and neural lineages, with preserved calibration on constitutively methylated or unmethylated CpG islands (Supplementary Fig. 1).

**Fig. 2.**
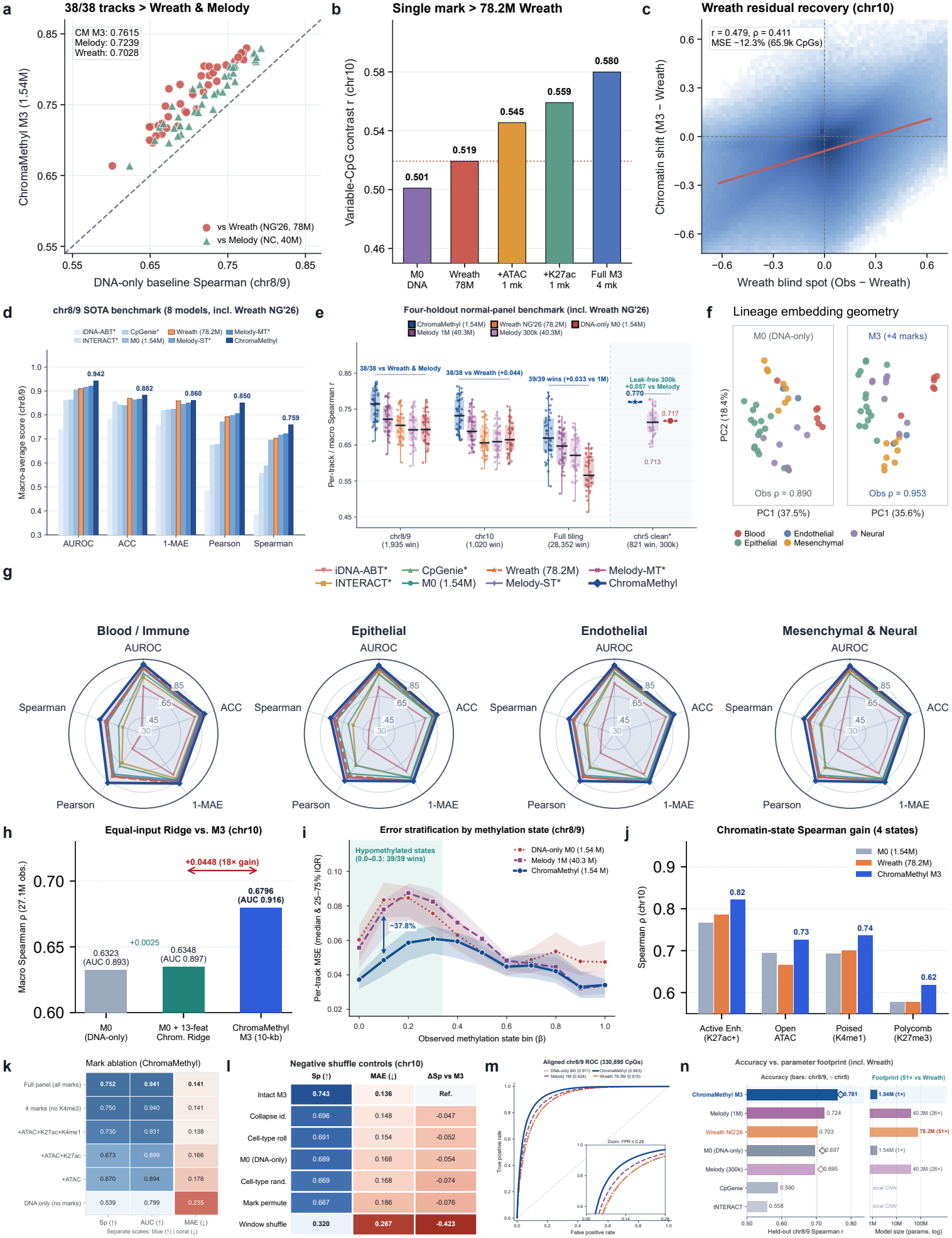
Local chromatin recovers sequence-unexplained methylation beyond 78 M DNA-only models (a–n). **a**, Held-out chr8/9 38-track parity scatter comparing 1.54 M ChromaMethyl M3 against 78.16 M Wreath (coral) and 40.3 M Melody (teal; 38/38 wins). **b**, Held-out chr10 variable-CpG contrast Pearson *r* showing single-mark +ATAC (0.546) and +H3K27ac (0.559) surpassing 78.16 M Wreath (0.519), reaching 0.580 with four marks. **c**, 2D log-density map of Wreath’s true blind spot 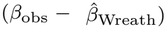 versus ChromaMethyl’s chromatin shift 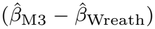 across 65,972 variable chr10 CpGs (*r* = 0.479, MSE − 12.3%). **d**, Eight-model five-metric chr8/9 macro benchmark including 78.2 M Wreath. **e**, Four-holdout Spearman benchmark including Wreath on shared held-out chr8/9 and chr10 plus leak-free chr5 clean. **f**, M0 versus M3 five-lineage 2D PCA embedding geometry (*ρ* = 0.890 → 0.953). **g**, Polar radar envelopes across four developmental lineages (eight models incl. Wreath). **h–j**, Targeted mechanistic benchmarks: equal-input 13-feature local chromatin Ridge versus end-to-end M3 across 27.1 M chr10 observations (18-fold larger rank gain, **h**), 11-bin methylation-state MSE breakdown (**i**) and four-state chromatin Spearman comparison vs. Wreath and M0 (**j**). **k–l**, Six-subset chromatin mark ablation heatmap (**k**) and negative alignment-shuffle matrix on the 39-track chr10 shuffle panel (**l**). **m–n**, Pooled aligned chr8/9 ROC curves with zoomed inset (**m**) and paired accuracy versus log-scale parameter footprint scorecard (**n**).

Evaluating cell-type-specific contrast after removing each CpG’s cross-track mean on held-out chr10 (38 matched tracks) quantifies cell-type-specific prediction performance (**Fig. 2b**, Supplementary Table 6). Across variable CpGs (s.d. *>* 0.10, *n* = 65,972 sites), DNA-only M0 reaches contrast Pearson *r* = 0.501 and 78.16 M Wreath reaches *r* = 0.519, providing a reference for evaluating chromatin conditioning. Conditioning our compact 1.54 M model on a *single* local chromatin mark surpasses 78.16 M Wreath (+ATAC: *r* = 0.546; +H3K27ac: *r* = 0.559), while integrating all four marks reaches *r* = 0.580 (macro Spearman 0.7094 versus 0.6652 for Wreath, 38/38 tracks improved; chr10 is included in Wreath’s training split; **Fig. 2b**). Residual analysis shows that the prediction difference between ChromaMethyl and Wreath 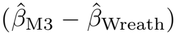 quantitatively tracks Wreath’s prediction residual 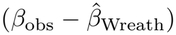 across all 65,972 variable CpGs (*r* = 0.479, Spearman *ρ* = 0.411), cutting variable-CpG mean squared error by 12.3% (0.0670 → 0.0588; **Fig. 2c**).

Eight-model benchmarking on aligned chr8/9 windows shows that ChromaMethyl leads all seven DNA-only comparators including 78.16 M Wreath, released 1M Melody, 300k-step retrained Melody, Melody-ST, CpGenie [37], INTERACT [38] and matched M0 across all five macro metrics (AUROC, ACC, 1 − MAE, Pearson and Spearman; **Fig. 2d**). Across four nested chromosome holdouts—shared held-out chr8/9, chr10, 28,352-window genome-wide full tiling and training-budget-matched chr5 (821 windows, where released 1M Melody pretrained on chr5 and is omitted)—ChromaMethyl improves 39/39 tracks (0.7701 versus 0.7127 for chr5-excluded 300k Melody and 0.7173 for M0; **Fig. 2e**) and increases agreement between predicted and observed WGBS lineage embedding geometry (*ρ* = 0.890 → 0.953; **Fig. 2f** ). Stratified polar radar envelopes across four developmental lineages (eight models; **Fig. 2g**) summarize performance across all lineages. Three complementary analyses assess end-to-end 10-kb sequence–chromatin fusion: across 27.1 million held-out chr10 observations (1,355,721 CpGs × 20 primary cell types), augmenting DNA-only M0 with a chr7-fitted 13-feature local chromatin Ridge model adds +0.0025 macro Spearman (0.6323 → 0.6348), whereas end-to-end M3 reaches 0.6796 (+0.0448, 18-fold larger rank gain; **Fig. 2h**); 11-bin methylation-state MSE decomposition confirms that error reductions concentrate at dynamic intermediate-*β* sites (*β* ∈ [0.2, 0.8]; **Fig. 2i**); and chromatin-state stratification across active enhancers (K27ac+), open ATAC, poised (K4me1) and Polycomb (K27me3) domains shows consistent Spearman gains over both M0 and 78.2 M Wreath (**Fig. 2j**, full 8-metric state radars in Supplementary Fig. 1e). Systematic six-subset mark ablation (**Fig. 2k**) shows complementary contributions from accessibility and active/repressive histones, while seven-condition negative alignment-shuffle controls on the 39-track chr10 shuffle panel (**Fig. 2l**; intact Spearman 0.743 decreasing to 0.669 under cell-type randomization, 0.667 under mark permutation and 0.320 under window shuffle) show reduced performance when local chromatin is misaligned across loci or cell types. Chromatin conditioning improves pooled aligned chr8/9 ROC separation (0.943 versus 0.924 Melody, 0.911 M0 and 0.910 Wreath; pooled curves in **Fig. 2m**; macro-average AUROCs in Supplementary Table 2) with 51-fold fewer parameters than Wreath and 26-fold fewer than Melody (**Fig. 2n**).

### 2.2 Single-locus enhancer recovery, experimental TF polarity and 72-TF motif grammar

Multi-regime per-track distributions, locus-scale single-CpG tracks and experimental transcription factor ChIP-seq demonstrate how local chromatin translates into biologically coherent regulatory specificity (**Fig. 3a–m**). Across transfer settings (full 39-track panel, single-track target and zero-chromatin control; **Fig. 3a**), four chromosome/enhancer splits comparing six models including 78.2 M Wreath (**Fig. 3b**), chromatin mark subsets (**Fig. 3f** ), reference panel sizes (*N* = 3 → 39; **Fig. 3g**) and four-model chr8/9 head-to-head bars (**Fig. 3h**), chromatin conditioning yields monotonic AUROC gains across every held-out split with positive mean and median shifts across 1,924 held-out 10-kb loci (mean +0.0095, median +0.0096; **Fig. 3e**). At single-CpG resolution, a held-out Aorta-Endothel distal enhancer locus (chr9:134,439,060–134,443,060, 137 CpGs) illustrates the contribution of chromatin conditioning at a cell-type-specific enhancer: within the shaded endothelial dELS (134,441,860–134,442,460), observed endothelial WGBS drops sharply to a demethylated valley (mean *β* = 0.19), which ChromaMethyl M3 recovers (*β* = 0.23), whereas all three DNA-only models predict constitutive hypermethylation (0.81 for 40.3 M Melody, 0.81 for 78.2 M Wreath and 0.73 for M0; **Fig. 3c**).

**Fig. 3.**
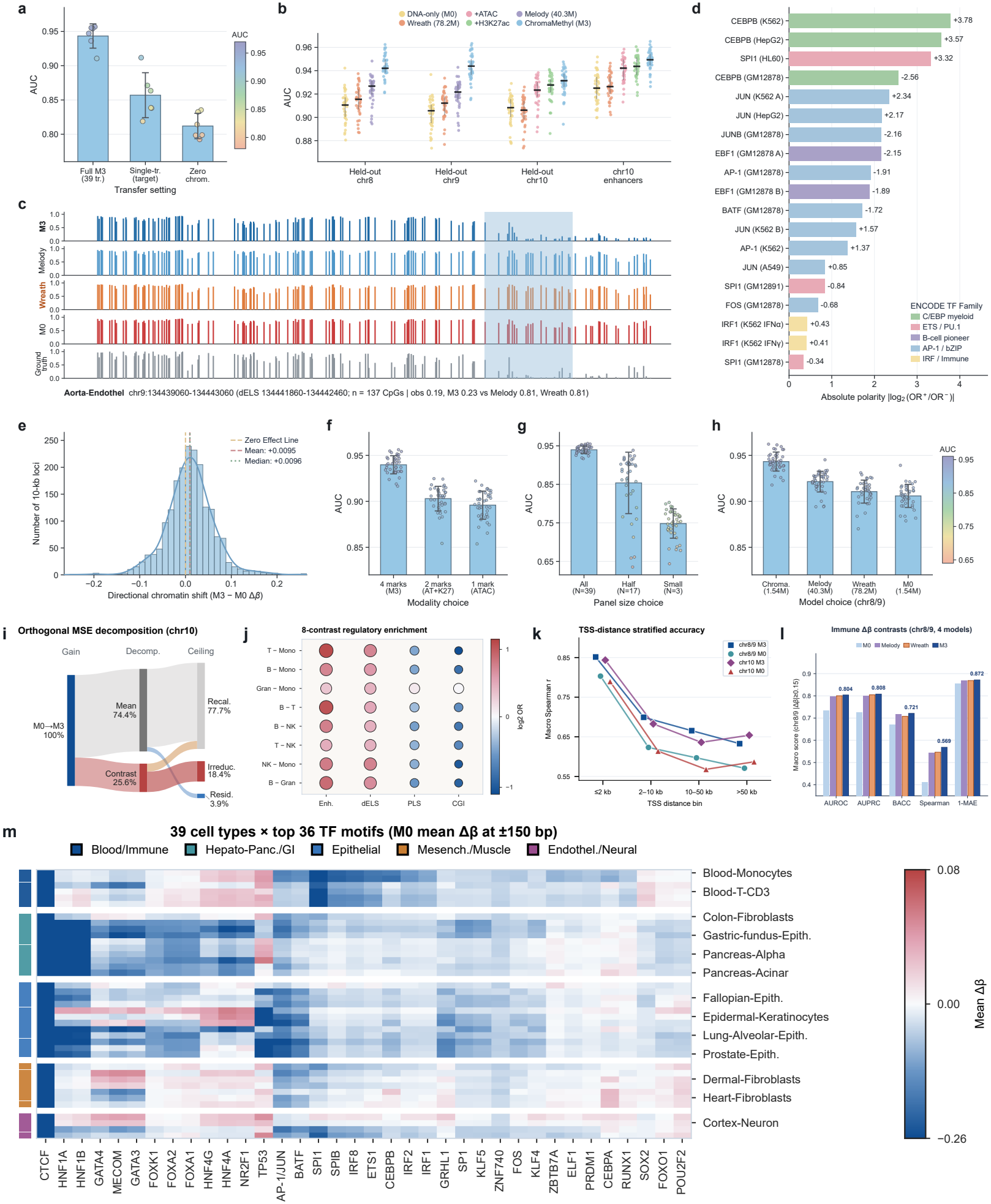
Multi-split AUC distributions, single-locus enhancer recovery, 19-TF ENCODE ChIP-seq polarity and 72-TF motif grammar (a–m). **a–b**, Transfer-setting AUC distributions (**a**) and per-cell-type AUC swarms across chr8, chr9, chr10 and chr10 enhancers comparing six models including 78.2 M Wreath (**b**). **c**, Held-out Aorta-Endothel single-CpG locus (chr9:134.439–134.443 Mb, 137 CpGs) comparing M3 (0.23), Melody (0.81), Wreath (0.81), M0 (0.73) and observed WGBS (0.19) across the shaded endothelial dELS. **d**, All 19 experimental ENCODE TF ChIP-seq regulators ranked by |log_2_(OR^+^*/*OR^−^)| across five TF families on B − Monocyte. **e–h**, Window-level chromatin shift distribution (**e**), modality ablation (**f** ), reference panel-size scaling (**g**) and four-model chr8/9 AUC comparison including Wreath (**h**). **i**, Orthogonal MSE decomposition (18.4% of total gain; 71.9% of contrast). **j**, 8 × 4 immune contrast regulatory enrichment matrix. **k**, TSS-distance stratified macro Spearman accuracy across ≤ 2 kb to *>* 50 kb bins on chr8/9 and chr10. **l**, Strictly held-out chr8/9 differential immune Δ*β* four-model benchmark (|Δ*β*_obs_| ≥ 0.15; M3 leads Wreath and Melody across 5/5 metrics). **m**, Dual Ward-clustered 39 × 36 TF motif response heatmap resolving five developmental modules.

Independent ENCODE TF ChIP-seq binding profiles across 19 datasets spanning myeloid/erythromyeloid (K562, HL60), B-lymphoblastoid (GM12878) and non-haematopoietic reference (HepG2, A549) cell lines reproduce sharp lineage polarity on B − Monocyte contrast-gain sites (**Fig. 3d**): myeloid pioneers and bZIP factors (K562 CEBPB +3.78, HepG2 CEBPB +3.57, HL60 SPI1/PU.1 +3.32, K562/HepG2 JUN/AP-1) strongly enrich on B-hypermethylated (monocyte-hypomethylated) sites, whereas B-cell lineage pioneers (GM12878 EBF1 −2.15, JUNB −2.16, BATF −1.72) enrich on B-hypomethylated sites, while interferon-responsive IRF1 remains near neutral (+0.41 to +0.43). Orthogonal squared-error decomposition (Supplementary Note 2) estimates that 71.9% (95% CI 65.7–77.5%) of chromatin-driven contrast gain is not explained by the tested chr7→chr10 affine, local-ridge or nonlinear recalibration (**Fig. 3i**, Supplementary Table 10).

Comparing local chromatin regression using the same input modalities across all 1,355,721 held-out chr10 CpGs × 20 primary human cell types (27.1 million CpG–track observations) shows the additional gain from end-to-end 10-kb sequence–chromatin fusion: augmenting the full 1.54 M DNA-only M0 backbone with a chr7-fitted 13-feature local chromatin Ridge model (all four chromatin marks plus local GC) reduces MAE (MAE 0.1521 → 0.1274) with smaller gains in rank correlation and discrimination (macro Spearman 0.6323 → 0.6348, +0.0025; AUROC 0.8935 → 0.8973, +0.0038), whereas end-to-end 10-kb ChromaMethyl M3 achieves macro Spearman 0.6796 (+0.0448 over M0+chromatin Ridge, an 18-fold larger rank gain) and AUROC 0.9165 (+0.0192; Supplementary Table 2).

Across all eight pairwise immune contrasts, top contrast-gain CpGs concentrate 17–25-fold in active distal enhancers (Roadmap CMH OR 1.66–2.13, ENCODE4 dELS OR 1.36–1.68) while depleting in constitutive promoters and CpG islands (OR 0.47–0.79; **Fig. 3j**), expanding monotonically at distal *>* 50 kb TSS offsets on both chr8/9 and chr10 (**Fig. 3k**). On held-out chr8/9 differential immune Δ*β* contrasts (*n* = 145,196, |Δ*β*_obs_| ≥ 0.15), ChromaMethyl M3 leads both DNA-only reference models across all 5/5 macro metrics (Spearman 0.569 versus 0.547 Wreath and 0.545 Melody; **Fig. 3l**). Finally, systematic *in silico* insertion of 72 canonical JASPAR/Vierstra human TF motifs resolves directional −600 to +600 bp spatial decay peaking within ±150 bp (Supplementary Fig. 2, Supplementary Note 2), while dual Ward clustering of the 39 × 36 active motif matrix recovers five cohesive human developmental modules—blood/immune, epithelial, endothelial, mesenchymal/muscle and neural/endocrine—without explicit cell-type ontology supervision (**Fig. 3m**).

### 2.3 Genetic variant boundaries, ASCA–meQTL coupling and four TF-superfamily perturbation cases

Conditioning on chromatin affects genetic variant prediction (**Fig. 4a–i**, Supplementary Fig. 3, Supplementary Note 4, Supplementary Tables 4,9). When evaluated on 1,331 GTEx WholeBlood *cis*-meQTLs [8] under *frozen static reference chromatin*, ChromaMethyl M3 trails DNA-only M0 and 78.16 M Wreath at proximal ≤ 100 bp variants (*r* = 0.53 versus 0.55 and 0.61; **Fig. 4a**). Holding reference chromatin fixed while changing the DNA sequence presents the model with a mutated motif and unchanged chromatin; this may attenuate predicted SNP effects. At distal *>* 1 kb meQTLs (*n* = 548), correlations for all static-chromatin and DNA-only models approach zero (545/548 SNPs fall outside Wreath’s 2,048-bp receptive field; **Fig. 4a**, Supplementary Note 4).

**Fig. 4.**
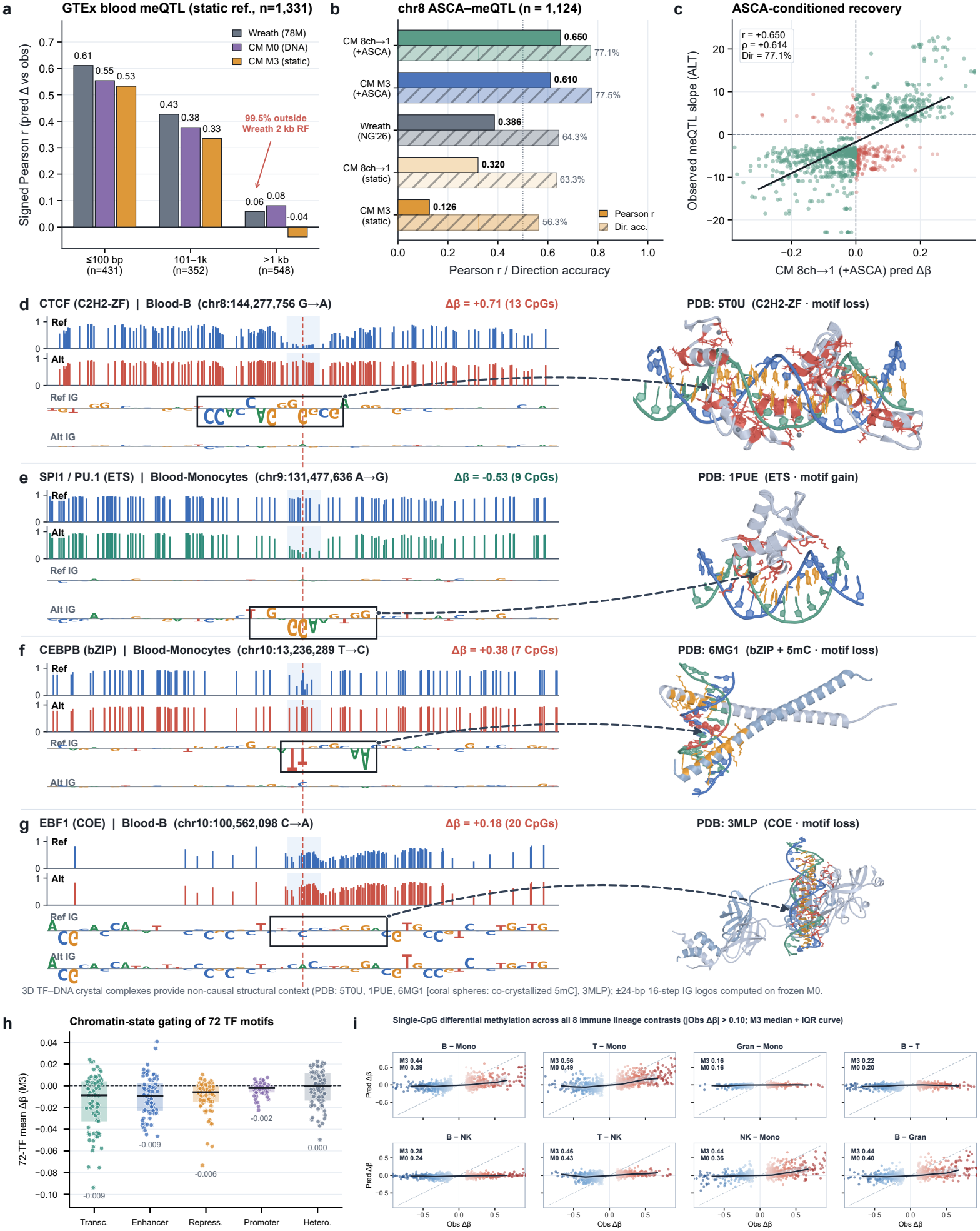
Genetic variant boundaries, held-out chr8 ASCA–meQTL coupling, four TF-superfamily perturbation cases and chromatin gating (a–i). **a**, Distance-stratified GTEx WholeBlood meQTL benchmark (*n* = 1,331) under frozen static reference chromatin. **b**, Held-out chr8 enhancer ASCA–meQTL benchmark (*n* = 1,124, FDR *<* 0.05) comparing static chromatin, 78.16 M Wreath (*r* = 0.386) and ASCA-conditioned ChromaMethyl (M3 *r* = 0.610, 77.5% dir.; 8ch→1 *r* = 0.650, 77.1% dir.). **c**, Observed meQTL slope versus ChromaMethyl 8ch→1 (+ASCA) predicted Δ*β*. **d–g**, Four distinct TF-superfamily endogenous held-out SNP cases showing 3.6-kb Ref/Alt CpG tracks, ± 24-bp 16-step IG logos on frozen M0 and uniform PyMOL crystal complexes as non-causal structural context: CTCF (**d**, 5T0U), SPI1/PU.1 (**e**, 1PUE), CEBPB with 5mC coral spheres (**f**, 6MG1) and EBF1 (**g**, 3MLP). **h**, Learned chromatin-state gating across 72 TF motifs in frozen M3. **i**, Single-CpG observed versus M3-predicted differential methylation across all eight immune lineage contrasts.

To assess *allele-specific chromatin state*, we analysed held-out chr8 same-cohort enhancer allele-specific chromatin accessibility and meQTL pairs (*n* = 1,124 FDR *<* 0.05 pairs spanning 1,002 unique SNPs and 497 unique enhancer peaks across 18 brain cell types, T2T-CHM13v2→GRCh38 liftover, 98.0% allele-verified [39]; **Fig. 4b,c**, Supplementary Fig. 3, Supplementary Table 4). Empirically, allelic chromatin opening anti-correlates with observed meQTL slope (*r* = −0.642), consistent with steady-state coupling between enhancer accessibility and local demethylation. Under frozen static reference chromatin, ChromaMethyl shows lower effect-size correlations (*r* = 0.126 for M3, *ρ* = 0.137, 56.3% direction accuracy; *r* = 0.320 for 8ch→1, *ρ* = 0.248, 63.3%), trailing DNA-only Wreath (*r* = 0.386, *ρ* = 0.353, 64.3% direction accuracy; **Fig. 4b**). With matched allele-specific accessibility (+ASCA), ChromaMethyl reaches *r* = 0.610 (M3, *ρ* = 0.619, 77.5% direction accuracy) and *r* = 0.650 (frozen 0.31 M 8ch→1 zero-shot, *ρ* = 0.614, 77.1% direction accuracy), outperforming 78.16 M Wreath by +0.264 Pearson *r* and +12.8–13.2 percentage points in directional concordance while using 252-fold fewer parameters (**Fig. 4b,c**). The two chromatin models differ in their conditioning: whereas multi-track M3 (*C*_in_ = 160) conditions simultaneously on all 39 cell-type chromatin tracks and thus learns cross-track relative contrast, cell-type-agnostic 8ch→1 (*C*_in_ = 8) decodes methylation directly from a single sample’s absolute local chromatin profile, which may account for its greater response to single-sample allele-specific accessibility perturbations. Benchmarking against a direct raw − ASCA-only baseline (*r* = 0.642, *ρ* = 0.644, 79.6% direction accuracy; *R*^2^ = 0.412; Supplementary Table 4) quantifies the contribution beyond raw accessibility: controlling for raw ASCA, ChromaMethyl 8ch→1 (+ASCA) retains a residual association with observed meQTL effects (partial *r* = 0.334, *P* = 1.1 × 10^−30^; M3 partial *r* = 0.172, *P* = 6.1 × 10^−9^; joint *R*^2^ = 0.477), exceeds raw −ASCA by +0.089 Pearson *r* on weak/moderate ASCA variants (|AI| *<* 0.25, *n* = 534: *r* = 0.518 versus 0.429), and correctly predicts direction for 20.1% (46/229) of variants where raw −ASCA disagrees with observed meQTL direction (deduplicating to one entry per unique SNP [*n* = 1,002] or enhancer peak [*n* = 497] preserves the advantage over Wreath: *r* = 0.628 versus 0.416 and 0.645 versus 0.513, respectively).

In a supplementary comparison against the ATAC-conditioned variant model Methven [33] across 1,091 lifted-over hg19 pairs (Supplementary Note 5, Supplementary Table 22), static 8ch→1 (*r* = 0.317, 63.2% direction accuracy) exceeded Methven in effect-size correlation (*r* = −0.092, 61.6% against a 65.9% majority-class baseline) while approaching Wreath (*r* = 0.384), and supplying +ASCA lifted ChromaMethyl to *r* = 0.650 and 77.5% direction accuracy.

To visualize base-resolution sequence grammar across four distinct DNA-binding superfamilies selected *a priori* on held-out chromosomes (chr8/9/10) with high-resolution crystal structures, we computed 3.6-kb Reference versus Alternate CpG tracks and 16-step Integrated Gradients [40] (±24 bp zoomed logos) on frozen DNA-only M0, paired alongside uniform matte PyMOL crystal structures as structural context (**Fig. 4d–g**, Supplementary Table 9): (i) CTCF (C2H2 zinc finger, chr8:144,277,756 G→A in Blood-B; PDB 5T0U, motif-loss hypermethylation Δ*β* = +0.71 across 13 focal CpGs; **Fig. 4d**); (ii) SPI1/PU.1 (ETS winged-HTH, chr9:131,477,636 A→G in Blood-Monocytes; PDB 1PUE, motif-gain demethylation Δ*β* = −0.53 across 9 CpGs; **Fig. 4e**); (iii) CEBPB (bZIP leucine zipper, chr10:13,236,289 T→C in Blood-Monocytes; PDB 6MG1 co-crystallized with 5-methylcytosine highlighted in coral spheres, Δ*β* = +0.38 across 7 CpGs; **Fig. 4f** ); and (iv) EBF1 (COE dimer, chr10:100,562,098 C→A in Blood-B; PDB 3MLP, Δ*β* = +0.18 across 20 CpGs; **Fig. 4g**). In every case, high-attribution nucleotides localize sharply to the canonical DNA-recognition core. Evaluating all 72 canonical TF motifs inside frozen four-mark M3 across five ChromHMM states [41] further shows learned chromatin-state gating (active enhancers and transcribed domains amplify motif-driven demethylation, whereas heterochromatin silences it to median Δ*β* = −0.0003; **Fig. 4h**), and M3 improves single-CpG differential methylation concordance across all 8/8 pairwise immune lineage contrasts (**Fig. 4i**).

### 2.4 Zero-shot generality across unrelated individuals, solid organs and reliability regimes

We tested zero-shot transfer across unseen donors, solid organs and open-chromatin assays using our 309k-parameter cell-type-agnostic 8ch→1 model on held-out chr10 across 19 independent EN-TEx [18] and ENCODE five-modality normal human samples (8 EN-TEx ATAC-seq and 11 ENCODE DNase-seq samples, bringing our paired five-modality normal cohort to *n* = 25 including 6 primary BLUEPRINT myeloid donors; **Fig. 5a–k**, Supplementary Tables 3,7,8,12).

**Fig. 5.**
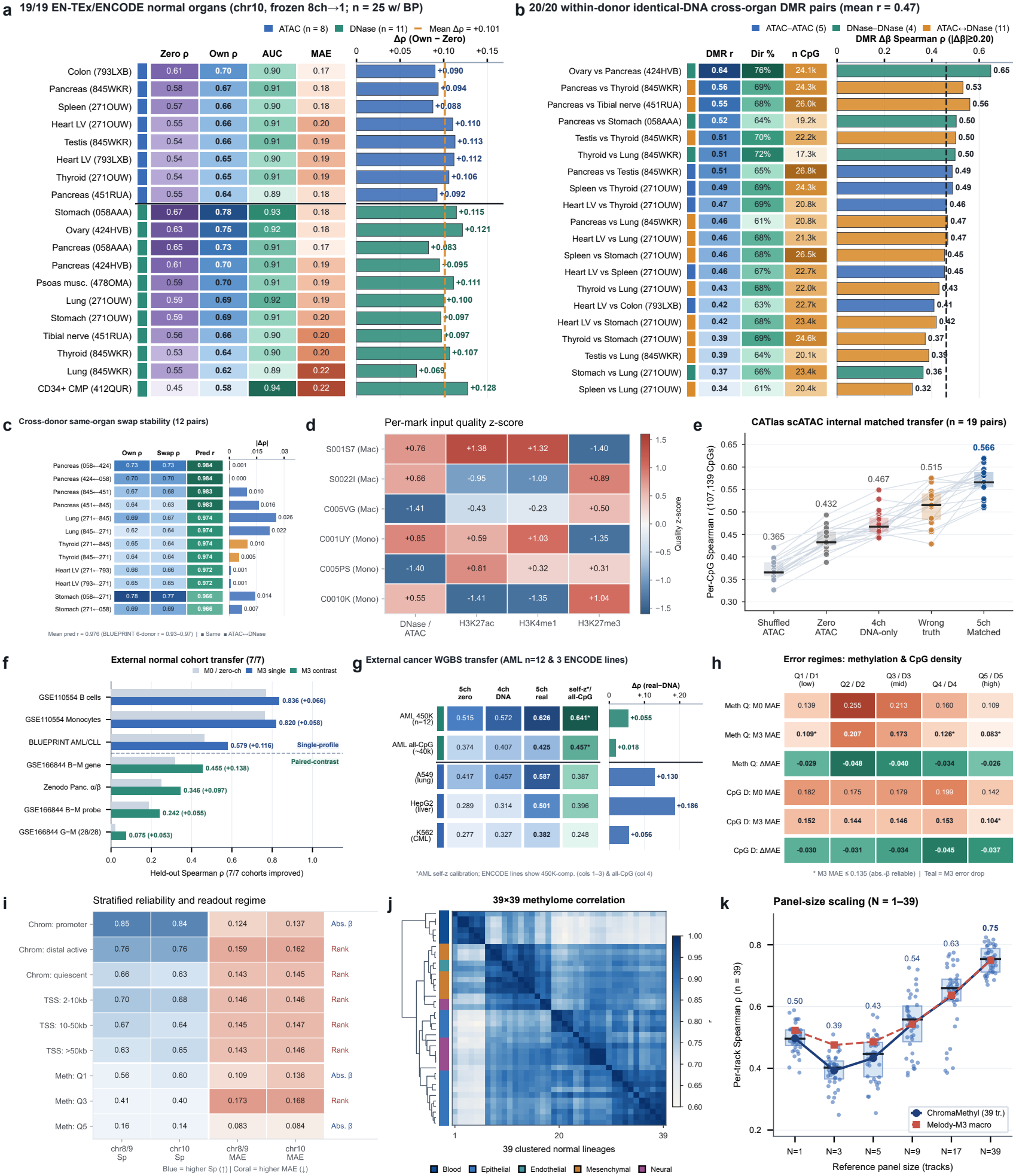
Zero-shot generality across unrelated individuals, solid organs, external cohorts and reliability regimes (a–k). **a**, Multi-metric heatmap (Zero *ρ*, Own *ρ*, AUC, MAE) and Δ*ρ* gain bars across all 19 EN-TEx ATAC-seq and ENCODE DNase-seq normal organs/progenitors on held-out chr10 (19/19 improved; *n* = 25 total w/ BLUEPRINT). **b**, Multi-metric matrix (DMR *r*, Dir %, *n* CpG) and Spearman Δ*β* bars across 20 within-donor identical-DNA cross-organ pairs (|Δ*β*| ≥ 0.20). **c–d**, Cross-donor same-organ chromatin swap stability matrix (12 directed pairs; mean *r* = 0.976, **c**) and BLUEPRINT six-donor per-mark input quality z-score heatmap (**d**). **e**, CATlas 19-pair adult pseudobulk scATAC matched-lineage transfer (*P* = 1.3 × 10^−4^). **f–g**, Unified external normal cohort transfer (7/7 cohorts, **f** ) and cross-platform cancer WGBS tonal heatmap matrix plus Δ*ρ* gain bars across 12 primary AML donors (GSE152136) and 3 ENCODE cancer lines (**g**). **h–i**, Dual-stratum error regime tile matrix across observed methylation quintiles and CpG density (**h**) and stratified reliability readout matrix (**i**). **j–k**, 39 × 39 clustered normal methylome correlation heatmap (**j**) and 39-track panel-size scaling swarm (*N* = 1 → 39, **k**).

Conditioning on each sample’s own four chromatin marks improves held-out chr10 Spearman correlation in 19/19 independent samples (mean Δ*ρ* = +0.1015; ATAC-seq mean *ρ* = 0.6618 versus 0.5612 zero-chromatin; DNase-seq mean *ρ* = 0.6859 versus 0.5839 zero-chromatin, Δ = +0.1021; Supplementary Table 7), showing consistent zero-shot transfer across both ATAC-seq and DNase-seq open-chromatin platforms without platform-specific fine-tuning (**Fig. 5a**). Gains span diverse solid tissues and progenitors—including stomach, ovary, pancreas, transverse colon, psoas muscle, lung, tibial nerve, spleen, heart left ventricle, testis, thyroid and CD34+ common myeloid progenitors—with every individual donor-organ pair achieving positive Δ*ρ* (+0.069 to +0.128).

We compared the 10-kb sequence–chromatin model with chromatin-matched tabular baselines (Global Ridge and HistGBM on 22 multiscale 4-mark chromatin plus local DNA GC/CpG features), trained on the EN-TEx/ENCODE chr10 organs under eight-donor leave-one-donor-out (LODO) cross-validation (Supplementary Figs. 4d–e, 5c, Supplementary Table 7). Evaluated without training on chr10 or any EN-TEx/ENCODE donor, frozen 0.31 M 8ch→1 ChromaMethyl outperforms both in-domain LODO tabular baselines on all 19/19 samples in rank correlation and discrimination (mean *ρ* = 0.6757, AUROC 0.9092 versus LODO HistGBM 0.5307 / 0.8658, Δ*ρ* = +0.1450, and LODO Ridge 0.4673 / 0.8483, Δ*ρ* = +0.2084; paired Wilcoxon *P* = 3.8 × 10^−6^; in-domain LODO models had lower uncalibrated MAE, 0.1568–0.1728 versus 0.1908).

Comparing distinct organs profiled from the *same donor* (shared personal germline DNA, 20 within-donor cross-organ pairs across 6 multi-organ donors; **Fig. 5b**, Supplementary Table 8) shows that local chromatin conditioning recovers organ-specific differential methylation on |Δ*β*| ≥ 0.20 DMRs (diff Pearson *r* = 0.335– 0.636, direction accuracy 61.1–75.6%), where a germline DNA-only model without tissue inputs predicts no difference.

Conversely, swapping all four chromatin tracks between unrelated donors for the *same organ* (12 directed pairs, including cross-platform ATAC↔DNase thyroid swaps at *r* = 0.974; **Fig. 5c**, Supplementary Fig. 5d, Supplementary Table 8) yields tightly concordant methylome predictions (mean prediction Pearson *r* = 0.976, mean |Δ*ρ*| = 0.009), mirroring our six-donor BLUEPRINT myeloid leave-one-donor-out analysis (same-cell prediction *r* = 0.93–0.97, with residual inter-donor variation associated with label-free per-mark input quality *Q*_int_, *ρ* = +0.943; **Fig. 5d**, Supplementary Fig. 4).

Transferring frozen single-track 5ch across 19 same-lineage CATlas adult pseudobulk scATAC pairs (internal matched transfer on chr10, 107,139 CpGs) improves 19/19 pairs (0.4673 → 0.5660, paired Wilcoxon *P* = 1.3×10^−4^; **Fig. 5e**, Supplementary Fig. 5) while mismatched-truth (0.5155) and window-shuffled ATAC (0.3654) controls verify alignment specificity, replicated on 3/3 chr8/9 pairs (∼658,000 CpGs/track). External normal cohort transfer was evaluated on 7/7 independent cohorts spanning GSE110554 purified blood, BLUEPRINT AML/CLL, Zenodo pancreatic *α/β* islets and GSE166844 blood EPIC (*n* = 28; **Fig. 5f**, Supplementary Table 12). External cross-platform cancer WGBS evaluation extends to both primary AML (GSE152136 [42], *n* = 12: 0.5717 → 0.6264 on 450K-compatible sites, 0.6410 under self-z, ∼20% all-CpG MAE drop with 256– 1,024 anchors and 90.7% donor-swap retention; Supplementary Fig. 6) and 3/3 ENCODE cancer cell lines (A549 0.587, HepG2 0.501, K562 0.382; **Fig. 5g**). Stratifying error across methylation quintiles and CpG density identifies absolute-*β* (MAE ≤ 0.135) versus rank-reliable intermediate-*β* regimes (**Fig. 5h,i**), the 39 × 39 hierarchically clustered normal methylome correlation matrix preserves global lineage architecture (**Fig. 5j**), and 39-track reference panel-size scaling (*N* = 1 → 39) documents smooth convergence toward full-atlas accuracy (**Fig. 5k**).

**Fig. 6.**
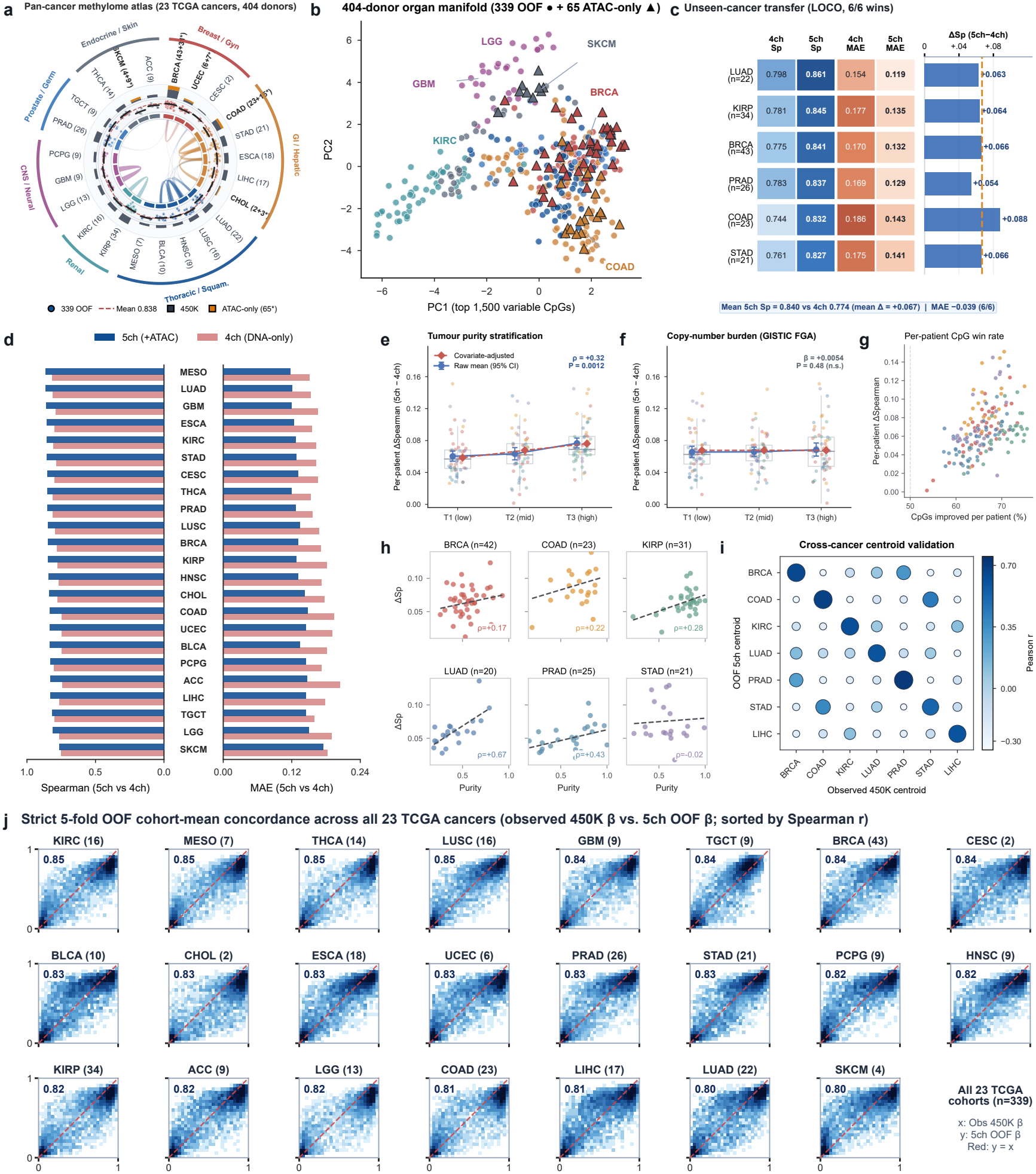
Zero-leakage 404-donor pan-cancer methylome atlas across 23 TCGA cancers (a–j). **a**, Radial Circos overview of all 404 QC-passed TCGA primary tumours across seven organ systems (339 strict-OOF donors, macro *ρ* = 0.838, plus 65 ATAC-only). **b**, 404-donor organ-system PCA embedding 65 ATAC-only tumours (triangles) inside native measured cohorts (circles). **c**, Leave-one-cancer-out (LOCO) zero-shot transfer matrix and ΔSpearman bars across 6/6 unseen cancers (mean 5ch 0.8405 versus 4ch 0.7736; MAE −0.039). **d**, Mirrored 23-cancer Spearman and MAE butterfly comparison (5ch ATAC versus matched 4ch DNA-only; 23/23 wins). **e–h**, Clinical confounder audit across 169 primary tumours: ABSOLUTE tumour purity tertiles (*ρ* = +0.32, *P* = 0.0012, **e**), GISTIC copy-number FGA tertiles (*P* = 0.48 n.s., **f** ), per-patient CpG win rate versus ΔSpearman scatter (**g**) and six-cancer cohort-specific purity regression grid (**h**). **i**, 7 × 7 cross-cancer strict-OOF 5ch versus observed 450K centroid bubble matrix. **j**, Cohort-mean observed 450K versus strict-OOF 5ch density grids across all 23 TCGA cohorts.

### 2.5 Single-modality tumour ATAC-seq supports a 404-donor pan-cancer atlas

Using a single bulk ATAC-seq profile tests methylation prediction in tumours with heterogeneous cell populations and somatic alterations (**Fig. 6a–j**, Supplementary Note 3, Supplementary Figs. 6,7, Supplementary Tables 3,11,14). Integrating 404 QC-passed TCGA-ATAC primary tumours across 23 cancer types and seven organ systems—partitioned into 339 five-fold out-of-fold (OOF) measured donors (102,928 windows, 473,789 mapped 450K CpGs) and 65 ATAC-only inferred donors lacking 450K arrays—our 1.19 M-parameter 5ch model raises held-out macro Spearman from 0.7848 (matched 4ch DNA-only) to 0.8432 (MAE 0.1710 → 0.1337), improving all 23/23 cancers (including rare cohorts with *<* 10 donors: 0.8342 versus 0.7793) and all 54/54 held-out test patients (*P* = 1.6 × 10^−10^; **Fig. 6a,d**, Supplementary Table 11). Under five-fold cancer-stratified OOF validation with fold-specific training-only ATAC normalization, 5ch achieves 0.8384 macro Spearman (0.1361 MAE).

**Fig. 7.**
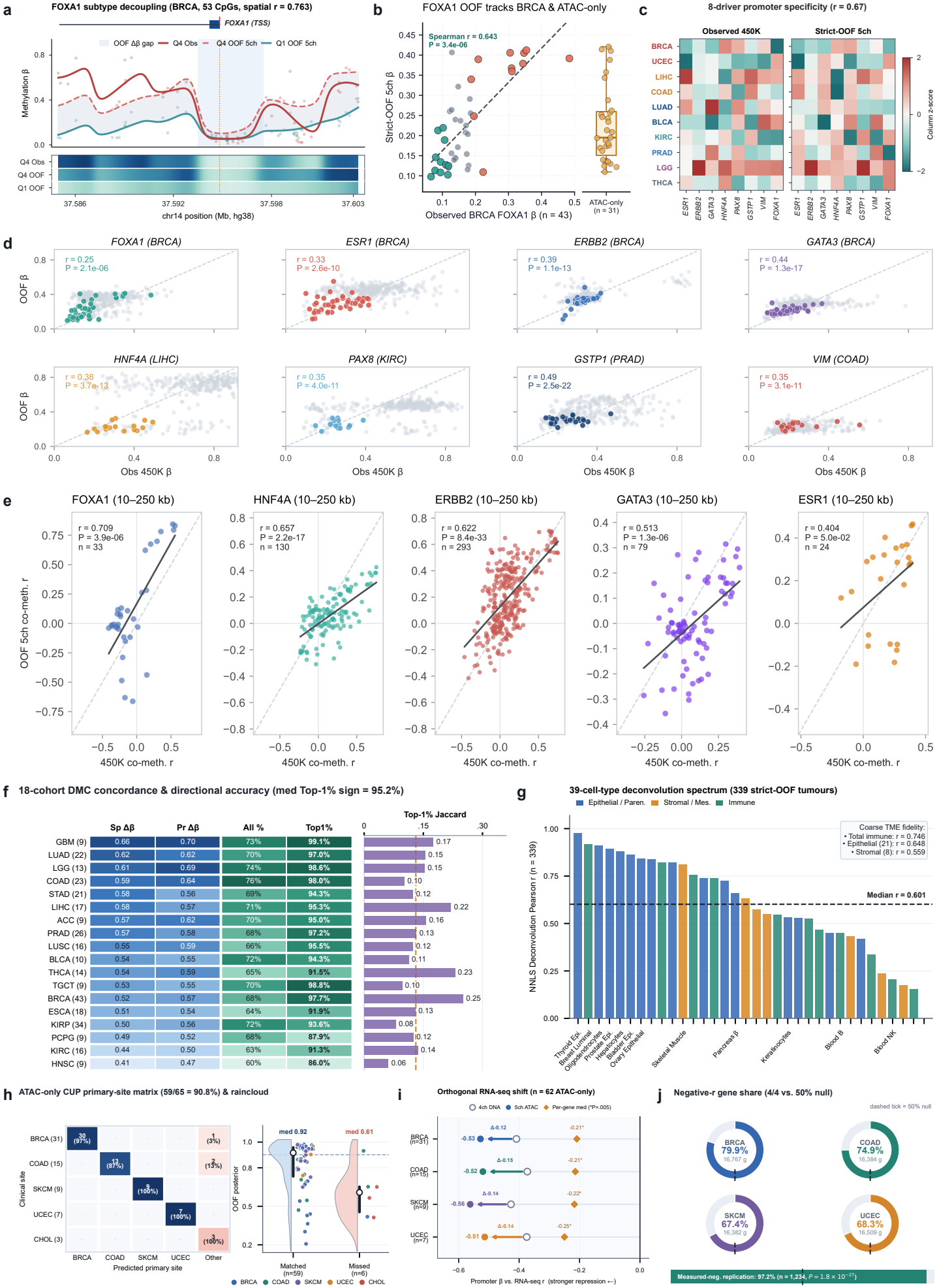
Single-locus oncology biology, long-range co-methylation, primary-site classification and orthogonal RNA-seq validation (a–j). **a–b**, Base-resolution *FOXA1* subtype decoupling in BRCA (53 CpGs, spatial *r* = 0.763, **a**) and patient-level OOF regression (*r* = 0.643, *P* = 3.4 × 10^−6^) with 31 ATAC-only marginal KDE (**b**). **c–d**, Eight-driver oncology promoter mirror heatmap across ten cancers (*r* = 0.67, **c**) and 2 × 4 pan-cancer OOF versus 450K scatter grid (**d**). **e**, Five-driver 10–250 kb *cis* co-methylation scatter strip (*FOXA1* 0.709, *HNF4A* 0.657, *ERBB2* 0.622, *GATA3* 0.513, *ESR1* 0.404). **f**, 18-cohort DMC four-metric concordance matrix (median top-1% sign 95.2%) and top-1% Jaccard overlap bars. **g**, Full 39-cell-type NNLS deconvolution waterfall across 339 strict-OOF tumours (median *r* = 0.601; coarse TME inset). **h**, ATAC-only primary-site CUP 5 × 5 confusion matrix (59/65 = 90.8%) and cancer-stratified OOF posterior KDE raincloud. **i–j**, Orthogonal paired TCGA RNA-seq validation across 62 ATAC-only tumours: paired 4ch DNA → 5ch ATAC cross-gene promoter repression shift arrows with per-gene median *r* diamonds (*P* = 0.005, **i**) and 2 × 2 cohort donut-ring gauges of genome-wide negative-gene share versus 50% null with 97.2% measured-gene replication (**j**).

On the 5,000 deconvolution reference CpGs under equal-input probe-free evaluation (no CpG identity features), uncalibrated ChromaMethyl OOF (Spearman 0.440, MAE 0.247) has higher per-CpG rank correlation than Global Ridge (0.371, MAE 0.261) and similar correlation to Global HistGBM (0.450, MAE 0.249) while surpassing both in downstream 39-type deconvolution correlation (0.392 versus 0.351 and 0.358); adding train-only per-CpG calibration raises ChromaMethyl deconvolution accuracy above the fixed-probe Per-CpG Ridge reference (0.443 versus 0.425; calibrated ChromaMethyl Spearman 0.586 versus Per-CpG Ridge 0.592), showing the effect of CpG-specific calibration (Per-CpG Ridge correlation drops to 0.406 under cross-cancer LOCO evaluation; Supplementary Fig. 7, Supplementary Table 14). The 404-donor organ-system embedding places all 65 ATAC-only tumours within their corresponding measured organ clusters (**Fig. 6b**).

Cross-cancer evaluation and clinical-covariate analyses assess transfer across cohorts (**Fig. 6c–j**). Under leave-one-cancer-out (LOCO) zero-shot transfer, 5ch outperforms matched 4ch on all 6/6 held-out cancer types (BRCA, COAD, KIRP, LUAD, PRAD and STAD; mean Spearman 0.8405 versus 0.7736, +0.0669; MAE 0.1332 versus 0.1717; **Fig. 6c**), closely mirroring the 23/23 cohort-level Spearman and MAE butterfly gains (**Fig. 6d**). Across 169 primary tumours with matched ABSOLUTE purity/ploidy [43] and GISTIC somatic copy-number burden (FGA) [44], ATAC gain is positively associated with tumour purity (*ρ* = +0.32, *P* = 0.0012; **Fig. 6e**), shows no detected association with copy-number burden (*β* = +0.0054, *P* = 0.48; **Fig. 6f** ) and clinical stage (Supplementary Fig. 6), improves the majority of CpGs within every individual patient (**Fig. 6g**) and persists across individual cancer purity regressions (multivariable OLS +0.0646 to +0.0709, Supplementary Fig. 6, Supplementary Table 11; **Fig. 6h**). OOF 5ch centroids achieve 7/7 exact diagonal recovery against observed 450K centroids (**Fig. 6i**), and cohort-mean observed versus OOF 5ch density grids show agreement across all 23 TCGA cohorts without systematic high- or low-*β* saturation (**Fig. 6j**).

Additional analyses assess cross-sample variation and sensitivity to ATAC input (Supplementary Note 5, Supplementary Tables 21 and 23): across the top 10% most variable CpGs (*n* = 41,141) in the 339 measured donors, 5ch achieved a per-CpG across-sample Pearson *r* = 0.399 (versus zero cross-sample variance for DNA-only 4ch by construction); zero-masking ATAC outside central ±1–2 kb on a held-out BRCA donor reduced Pearson correlation from 0.896 to 0.529–0.567 (input-masking sensitivity); and OOF 5ch outperformed per-donor retrained DeepMethylation [36] across all 16/16 tested BRCA donors (mean AUROC 0.939 versus 0.796, *P* = 9.8 × 10^−15^).

### 2.6 Single-locus oncology biology, long-range co-methylation and orthogonal RNA-seq repression

Using out-of-fold predictions for the 339 measured tumours and ensemble predictions for the 65 ATAC-only donors, the 404-donor atlas captures variation at cancer-associated loci and supports downstream analyses (**Fig. 7a–j**, Supplementary Figs. 8,9, Supplementary Tables 13–18). At the luminal pioneer factor *FOXA1* in breast cancer (53 mapped CpGs across ±10 kb), OOF 5ch reproduces base-resolution subtype decoupling between top-quartile and bottom-quartile tumours (spatial Δ*β r* = 0.763; **Fig. 7a**) and quantitative patient-level promoter variation across all 43 measured BRCA tumours (*r* = 0.643, *P* = 3.4×10^−6^) while projecting all 31 ATAC-only BRCA tumours onto the matching bimodal density (**Fig. 7b**). Extending this base-resolution audit across eight canonical oncology drivers selected *a priori* to span hormone-receptor, lineage-pioneer, metabolic and EMT programmes (*FOXA1, ESR1, ERBB2, GATA3, HNF4A, PAX8, GSTP1, VIM* ; Supplementary Fig. 8), both the ten-cancer mirror heatmap (*r* = 0.67; **Fig. 7c**) and the pan-cancer 2 × 4 patient-level scatter grid (**Fig. 7d**) show agreement between predicted and measured lineage-specific promoter states across distinct organ systems.

**Fig. 8.**
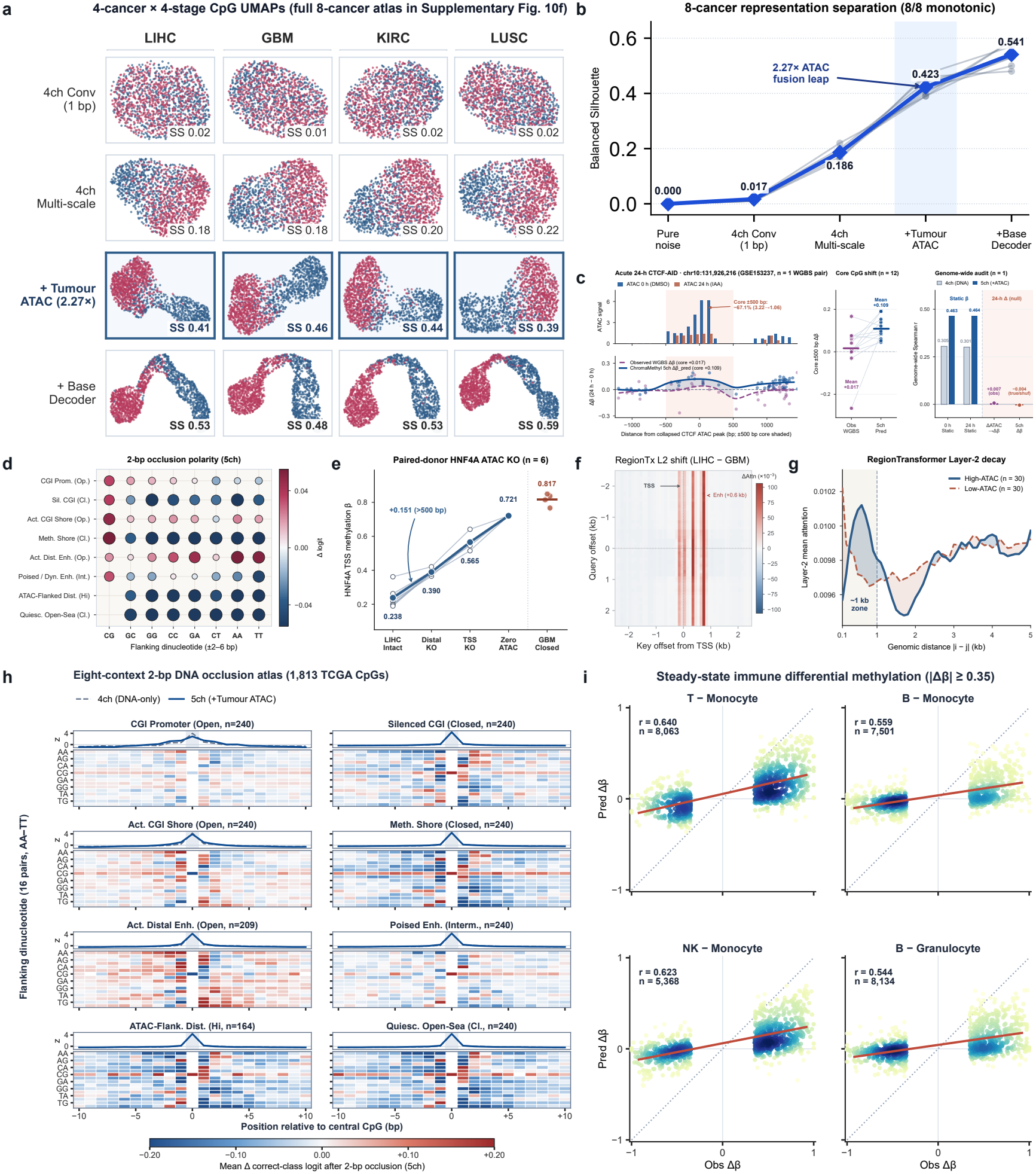
Chromatin fusion rewires latent representations, ∼1-kb transformer attention, 8-context dinucleotide grammar and steady-state versus acute kinetics (a–i). **a**, Compact 16-panel UMAP progression across four representative organ-system cancers (LIHC, GBM, KIRC, LUSC) and four representation stages (4ch *h*_0_ → 4ch h_2_ → 5ch +Tumour ATAC → 5ch decoder; full 8-cancer 40-panel atlas in Supplementary Fig. 10f). **b**, Quantitative 8-cancer Balanced Silhouette trajectory confirming monotonic separation on 8/8 cohorts and a 2.27-fold jump immediately upon ATAC fusion (0.186 → 0.423 → 0.541). **c**, Acute 24-h CTCF-AID degron control (GSE153237) establishing the steady-state equilibrium boundary (static baseline intact at *ρ* = 0.463*/*0.464, whereas 24-h ΔATAC is kinetically uncoupled from Δ*β*). **d**, 8 × 8 dinucleotide occlusion polarity-reversal summary across eight chromatin contexts. **e**, Paired *in silico HNF4A* ATAC peak knockout progression in LIHC versus GBM (0.238 → 0.721). **f**, 100 × 100 RegionTransformer Layer-2 attention shift heatmap (LIHC − GBM) across ±2.5 kb around the *HNF4A* TSS. **g**, High-ATAC versus Low-ATAC Layer-2 attention distance decay mapping the ∼1-kb coupling radius. **h**, Complete eight-context 16-dinucleotide 2-bp DNA occlusion atlas (76,146 forward passes; 4ch dashed versus 5ch solid *z*-scores above diverging Δlogit heatmaps). **i**, Steady-state differential methylation density scatters (|Obs Δ*β*| ≥ 0.35) across four major immune contrasts.

Beyond local promoters, OOF completions preserve long-range 10–250 kb *cis* co-methylation structure across all five oncology drivers (*FOXA1 r* = 0.709, *HNF4A* 0.657, *ERBB2* 0.622, *GATA3* 0.513, *ESR1* 0.404; **Fig. 7e**). This coherence over 10–250 kb is consistent with shared accessibility patterns across independently decoded 10-kb windows; the model does not directly process a 250-kb window. Cohort-level differential methylation across 18 cancers aligns with measured 450K across all four concordance metrics (median Spearman Δ*β* = 0.546, Pearson 0.568, 95.2% top-1% sign consistency reaching 97.0–99.1% in GBM, LGG, COAD and LUAD; **Fig. 7f**, Supplementary Table 13), while full 39-cell-type NNLS deconvolution delineates high-fidelity epithelial/parenchymal lineages (*r* = 0.85–0.99; median *r* = 0.601; coarse total immune across all immune lineages 0.746, epithelial 0.648, stromal 0.559; **Fig. 7g**, Supplementary Table 13) from regime-limited rare subsets.

An OOF multiclass classifier trained strictly on the 339 measured donors assigns 59/65 (90.8%, median posterior 0.92 for correct calls versus 0.61 for misses; BRCA 30/31, COAD 13/15, SKCM 9/9, UCEC 7/7; all 3 CHOL tumours misclassified, with *n* = 2 training samples in the 339-donor OOF set) ATAC-only tumours to their true clinical primary site (**Fig. 7h**, Supplementary Table 17).

Orthogonal transcriptomic validation across all 62/62 evaluable ATAC-only tumours with paired TCGA RNA-seq shows stronger negative cross-gene correlations between predicted promoter methylation and expression after conditioning on tumour ATAC (*r* = −0.373–−0.427 for 4ch DNA-only to −0.514–−0.562 for 5ch; Δ*r* = −0.12 to −0.15) and reproduces negative per-gene promoter methylation–expression correlation in 4/4 cancers (median *r* = −0.209 to −0.250, permutation *P* = 0.005 in every cohort; **Fig. 7i**, Supplementary Tables 15–16), with 67.4–79.9% of ∼16,500 protein-coding genes displaying negative correlation versus the 50% null and 97.2% directional replication across 1,234 measured-negative genes (*P* = 1.8 × 10^−27^, cross-role *ρ* = 0.287 across 13,904 genes, *P* = 5.9 × 10^−261^; **Fig. 7j**, Supplementary Fig. 9, Supplementary Table 18). These associations support consistency between predicted promoter methylation and expression. Because ATAC accessibility is itself associated with expression, they do not independently validate the methylation predictions.

### 2.7 Chromatin fusion alters latent representations and local attention patterns

Probing frozen 4ch and 5ch checkpoints characterizes how methylome representations differ with ATAC input (**Fig. 8a–i**, Supplementary Fig. 10). Across eight diverse TCGA cancers (1,500 balanced held-out 450K CpGs per cohort; four representative organ-system cohorts shown in **Fig. 8a**, full 40-panel eight-cancer atlas in Supplementary Fig. 10f), representation separation increases across the evaluated stages in 8/8 cohorts (**Fig. 8b**): mean Balanced Silhouette Score rises from Pure noise (0.000) through 4ch convolutions (*h*_0_ = 0.017, *h*_2_ = 0.186), is 2.27-fold higher at the corresponding layer with tumour ATAC input (5ch *h*_2_ = 0.423), and reaches 0.541 at the base decoder (5ch dec). Contrasting this equilibrium coupling against an acute 24-h CTCF-AID degron perturbation (GSE153237 [45]; **Fig. 8c**, Supplementary Note 4, Supplementary Table 20) shows similar static baseline correlations (*ρ* = 0.463*/*0.464, +0.16 over DNA-only) while acute 24-h ΔATAC is kinetically uncoupled from 24-h Δ*β*.

Exact 2-bp DNA occlusion (−10 to +10 bp) across 1,813 real TCGA CpGs spanning eight chromatin contexts (76,146 forward passes; **Fig. 8d,h**) shows that ATAC fusion reduces sensitivity to central-CpG occlusion in open promoters (*z*(0): 3.98 → 2.88) and exposes a sharp context-dependent polarity reversal across flanking dinucleotides (GC, GG and CG support unmethylated states in open enhancers/promoters but invert in closed domains; **Fig. 8d,h**). At the 10-kb *HNF4A* locus (LIHC *n* = 6 versus GBM *n* = 4), paired *in silico* ATAC knockouts elevate predicted TSS methylation stepwise (0.238 → 0.390 → 0.565 → 0.721; **Fig. 8e**), while 100 × 100 RegionTransformer Layer-2 attention-difference heatmaps (**Fig. 8f** ) and distance-decay curves (**Fig. 8g**) localize chromatin-associated attention concentration within ∼1 kb of the TSS. Together with quantitative steady-state differential methylation concordance across all four major immune contrasts (T − Mono *r* = 0.640, B − Mono 0.559, NK − Mono 0.623, B − Gran 0.544; **Fig. 8i**), these probes suggest complementary contributions: sequence motifs and dinucleotides contribute directional responses, while local chromatin modifies these responses in a context-dependent manner.

## 3 Discussion

Our results show that chromatin profiles within 10 kb of each CpG support prediction of tissue- and cancer-lineage-specific methylation, with variable sensitivity to differences among donors (**Figs. 1–8**, Supplementary Tables 1–24). Four analyses assess the contribution of chromatin beyond sequence-only prediction. First, ChromaMethyl outperformed a matched 10-kb sequence-only control (M0) on held-out chromosomes, and 71.9% of its contrast error reduction could not be explained by chr7→chr10 post-hoc recalibration (**Fig. 3i**, Supplementary Table 10); on chr10 variable CpGs, conditioning our 1.54 M model on a single local chromatin track (+ATAC or +H3K27ac) surpassed 78.16 M Wreath and directly tracked Wreath’s prediction residual (*r* = 0.479, variable-CpG MSE −12.3%; **Fig. 2b,c**). Second, across 20 within-donor organ pairs sharing the same germline genome where a sequence-only model with a fixed output and identical inputs predicts no sample difference, local chromatin conditioning recovered the direction of differential methylation in every pair (**Fig. 5b**, Supplementary Table 8). Third, across 339 TCGA tumours, the ATAC-conditioned decoder achieved a per-CpG cross-sample correlation of *r* = 0.399 on the top 10% most variable CpGs (*n* = 41,141), whereas the matched 4ch DNA-only model has zero cross-sample variance (Supplementary Table 23). Fourth, input-masking sensitivity on a held-out BRCA donor showed that restricting ATAC input to ±1–2 kb degraded correlation from *r* = 0.896 to 0.529–0.567. This sensitivity suggests a contribution from chromatin beyond the immediate CpG flank. Because masking changes the input distribution, it does not establish a causal interaction radius.

ChromaMethyl captures context-specific methylation with 0.31–1.54 M parameters, compared with 40–78 M for the sequence-only reference models. The normal-panel implementation uses *<* 7 GB GPU memory and runs at ∼6–7 ms per 10-kb window. Across normal and tumour models alike, local DNA sequence encodes directional motif and dinucleotide polarity—corroborated by 19 ENCODE TF ChIP-seq tracks (**Fig. 3d**; EBF1 versus CEBPB/SPI1 [46,47]), 72-TF insertion grammar (**Fig. 3m**, Supplementary Fig. 2), four TF-superfamily endogenous SNP attribution cases (**Fig. 4d–g**, Supplementary Table 9) and 76,146-pass 2-bp dinucleotide occlusion (**Fig. 8d,h**)—while steady-state chromatin accessibility modifies these responses, with attention concentrated within ∼1 kb (**Fig. 8a,b,e–g**, Supplementary Fig. 10).

Comparisons with models using additional modalities assess task-specific performance. Across 16 BRCA donors on identical chromosome splits, out-of-fold ChromaMethyl outperformed per-donor retrained DeepMethylation [36] in all 16/16 donors (mean AUROC 0.939 versus 0.796; Supplementary Table 21). On 1,091 lifted-over chr8 ASCA–meQTL pairs, comparing static and allele-specific chromatin inputs measures their contribution to variant-effect prediction: under static chromatin, our 0.31 M 8ch→1 decoder (*r* = 0.317, direction accuracy 63.2%) approached 78.16 M Wreath (*r* = 0.384, 64.1%) and exceeded official small-weight Methven [33] in effect-size correlation (*r* = −0.092, direction accuracy 61.6% against a 65.9% majority-class baseline; Supplementary Table 22). When measured allele-specific chromatin accessibility is provided (+ASCA), ChromaMethyl integrates allelic chromatin with local sequence to reach *r* = 0.650 and 77.5% direction accuracy, retaining partial *r* = 0.334 after controlling for raw ASCA alone. Other recent epigenomic models address related tasks: MethylSeqNet [34] conditions on CpG methylation to predict chromatin accessibility and transcription in the reverse direction, scBOND [35] translates between single-cell transcriptomes and single-cell methylomes, and matrix-imputation methods such as Avocado [30] and eDICE [31] do not ingest DNA sequence. Corgi [32] was assessed for technical compatibility, but differences in its input modality, output scale and resolution prevented a direct single-CpG *β*-value comparison (Supplementary Note 5, Supplementary Table 24).

Four limitations guide the use of chromatin-conditioned methylation inference. First, methylation and accessibility changes can occur on different timescales. In our acute 24-h CTCF-AID degron control (GSE153237 [45]), static baseline correlations were similar (*ρ* = 0.463/0.464) while 24-h ΔATAC decoupled from Δ*β* (**Fig. 8c**, Supplementary Note 4, Supplementary Table 20), supporting interpretation of the model as a steady-state predictor, with limited sensitivity to acute methylation changes. Mechanistically, this lag is consistent with active TET/TDG oxidative turnover and replication-coupled dilution of 5mC/5hmC intermediates requiring hours to cell divisions, while standard WGBS scores 5mC and 5hmC identically. Exploratory reverse decoding from sparse local methylation back to sharp 10-kb chromatin peaks was less informative than forward prediction, suggesting that localized ATAC peaks anchor active regulatory elements more sharply than bulk methylation backgrounds. Second, bulk-trained checkpoints degrade on sparse single-cell ATAC-seq (GSE319461, *ρ* = 0.2035; Supplementary Table 20) whereas performance is higher on CATlas pseudobulk profiles (*ρ* = 0.5660), leaving native single-cell decoding as a separate sparse-modeling problem. Third, because pan-cancer 5ch is supervised on 450K arrays and inherits the 450K methylation prior and sparse distal probe coverage, external all-CpG WGBS transfer benefits from 256–1,024-anchor linear calibration (∼20% MAE reduction, 0.2384 → 0.1903; Supplementary Fig. 6, Supplementary Table 12), and open-set 23-cancer classification on external pure-450K cohorts remains bounded by lineage overlap. Finally, while pan-cancer decoding generalizes across unseen cancer lineages (*ρ* = 0.841) and resolves chromatin-driven driver loci such as BRCA *FOXA1* and *ERBB2* (patient-level *r* = 0.64–0.68), high cross-donor same-organ swap concordance (*r* = 0.976 in normal organs; 90.7% gain retention in primary AML), near-zero unsupervised subtype clustering in GBM and COAD (Supplementary Table 13) and weak chronological age recovery indicate that bulk local ATAC tracks primarily capture shared lineage and cancer-type regulatory programmes rather than subtle within-cancer patient drift. For applications supported by these evaluations, ChromaMethyl and its single-GPU command-line package support efficient single-CpG methylation prediction from local chromatin profiles.

## 4 Methods

### 4.1 Data sources, preprocessing and quality control

All primary study cohorts, assay modalities and evaluation protocols are catalogued in Supplementary Table 1 (extended sensitivity and stress-test cohorts appear in Supplementary Tables 18–24). Normal-panel DNA methylation across 39 primary human cell types spanning five major biological lineages (blood/immune, epithelial, endothelial, mesenchymal/muscle and neural/endocrine) was obtained from the Loyfer et al. reference atlas (GSE186458 [4]) and paired with four lineage-matched GRCh38 chromatin tracks (ATAC-seq/DNase-seq, H3K27ac, H3K4me1 and H3K27me3) curated from ENCODE and Roadmap Epigenomics [13,14,21,22,48,49]. Evaluation followed strict chromosome-level holdouts across four nested benchmarks: 1,935 chr8/9 SAMPLE_TEST windows (10 kb each), 1,020 chr10 windows, 28,352 genome-wide full-tiling windows and 821 chr5 holdout windows. For cross-individual and solid-organ zero-shot evaluation, we curated 19 five-modality normal human tissue/progenitor samples (8 EN-TEx ATAC-seq and 11 ENCODE DNase-seq samples) from EN-TEx [18] and ENCODE with matched GRCh38 WGBS, open chromatin (ATAC-seq or DNase-seq), H3K27ac, H3K4me1 and H3K27me3, alongside 6 primary BLUEPRINT myeloid donors (EGAD00001005199 [15]; total *n* = 25 paired five-modality normal donors). Additional external normal and exploratory disease benchmarks comprised GSE110554 [50] (sorted B cells and monocytes), GSE166844 (*n* = 28 primary blood EPIC donors across 60,018 chr8/9 CpGs), Zenodo 18656854 (pancreatic *α/β*-cell contrasts), CATlas adult pseudobulk scATAC (GSE184462, 111 adult tracks, 19+3 matched-lineage pairs) and BLUEPRINT exploratory AML/CLL (*n* = 20).

For pan-cancer primary tumours, we integrated open-access TCGA-ATAC bigWig signal tracks [12] with matched GDC TCGA Illumina HumanMethylation450K *β*-value matrices across 23 cancer types. Starting from 485 GDC TCGA-ATAC manifest records, strict quality control removed 81 records with missing or corrupt bigWig tracks, duplicate aliquot-to-donor mappings or invalid coverage, yielding exactly 404 QC-passed unique primary tumour donors: 339 donors with paired 450K methylation truth and 65 ATAC-only donors lacking 450K arrays (BRCA *n* = 31, COAD *n* = 15, SKCM *n* = 9, UCEC *n* = 7, CHOL *n* = 3). Genome-wide tiling produced 102,928 10-kb windows covering 473,789 mapped CpGs embedded within the canonical 486,427-row truth matrix (measured_beta.npy, measured_mask.npy). External cross-platform tumour validation used primary AML WGBS (GSE152136 [42], *n* = 12 paired bulk ATAC-seq and WGBS donors), sparse scATAC-to-WGBS profiling (GSE319461 [51], 15 AML and 2 normal donors across 1,018 clean 1:1 +-strand liftOver windows of length 9,999–10,036 bp) and ENCODE A549, HepG2 and K562 cell lines; orthogonal transcriptomic validation used paired GDC TCGA RNA-seq expression profiles available for 62/62 evaluable ATAC-only donors (the 3 CHOL ATAC-only donors lacked paired RNA-seq).

### 4.2 Model architecture and multi-scale chromatin fusion

All three ChromaMethyl operating regimes share a compact 10-kb encoder–decoder design (ErefEncoder + BaseDecoderArmV2; Supplementary Note 1)—echoing multi-scale sequence–feature fusion paradigms established in biological modification-site prediction [52,53]—with model-specific input channel width *C*_in_, hidden dimension *d*_model_ and output track count:

- **Normal 39-track panel model** (1,541,399 parameters, *d*_model_ = 128): *C*_in_ = 160, concatenating 4 one-hot GRCh38 DNA sequence channels with 39 × 4 = 156 cell-type-specific chromatin channels (ATAC-seq/DNase-seq, H3K27ac, H3K4me1, H3K27me3).
- **Zero-shot cell-type-agnostic transfer model** (8ch→1; 309,707 parameters, *d*_model_ = 64): *C*_in_ = 8 (4
- DNA + 4 target chromatin marks) outputting a single target methylome track without cell-type identity embeddings.
- **Pan-cancer single-modality tumour model** (1,194,315 parameters, *d*_model_ = 128): *C*_in_ = 5 (5ch: 4 DNA + 1 bulk tumour ATAC-seq channel) paired against a strictly matched *C*_in_ = 4 (4ch: DNA-only) control.

Chromatin signals binned at 100-bp resolution are upsampled to base resolution via np.repeat(…, 100) and channel-concatenated with one-hot DNA sequence 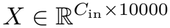; accordingly, while DNA encoding and CpG methylation outputs operate at 1-bp resolution, effective local chromatin input resolution is 100 bp and the direct *cis* receptive field is fixed at 10 kb (excluding direct *>* 10-kb distal *cis* or *trans* interactions). The encoder applies a wide-receptive-field stem convolution (Conv1d(*C*_in_, *d*_model_, kernel_size=17, padding=8)), followed by four LocalResidualBlock stages interleaved with three AvgPool1d downsampling steps (strides 4 → 5 → 5, cumulative 100× compression to 100 region tokens), retaining multi-scale skip feature maps *h*_0_ (1 bp, length 10,000), *h*_1_ (4 bp, length 2,500) and *h*_2_ (20 bp, length 500). At the 100-token bottleneck, two RegionTransformerLayer blocks (4 attention heads, feed-forward width 4*d*_model_, dropout 0.0) with learned symmetric DistanceBias couple local accessibility peaks with distal regulatory elements across the full 10-kb window. The upsampling decoder progressively restores base resolution while fusing skip maps through zero-initialized 1 × 1 residual projections (up_h2_res, up_h1_res, up_h0_res), concluding with Conv1d → GroupNorm(1, *d*_model_) → SiLU → Conv1d(*d*_model_, *n*_track_, k=1) to produce per-CpG logits *z*_*i,t*_ and predicted methylation probabilities 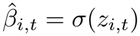.

### 4.3 Training schedules, matched attribution and 5-fold OOF protocol

All models were trained with a base-resolution masked binary cross-entropy objective restricted strictly to valid, finite observed CpG positions (*m*_*i,t*_ ∈ {0, 1}):

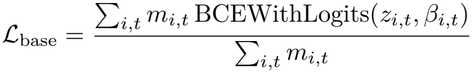

For normal-panel models, two 100-bp auxiliary heads (**Fig. 1a**)—a 100-bp Regional Aux head predicting bin-averaged methylation *µ*_bin_ over bins with valid mask *m*_bin_ = I(*n*_CpG,bin_ *>* 0), and a CpG Density Head regressing valid CpG counts *n*_CpG,bin_—were jointly supervised via *L*_region_ = ∑ [(aux_*r*_ − *µ*_bin_)^2^*m*_bin_]*/*∑*m*_bin_ and *L*_count_ = mean[(aux_*c*_ − *n*_CpG,bin_)^2^], giving total loss *L* = *L*_base_ + 1.0 *L*_region_ + 0.1 L_count_. Pan-cancer and 8ch→1 transfer models supervised only the base-resolution logit head (*L* = *L*_base_).

For normal-panel attribution, M0 (156 chromatin channels zeroed) and M3 (156 chromatin channels active) shared identical architecture, initialization, data ordering and 300,000-step optimization schedules; an independent random-seed replicate and seven-condition negative chromatin-alignment shuffle controls verified input-aligned signal attribution. On a single NVIDIA RTX 4090 (batch size 16, *<* 7 GB GPU memory), frozen 39-track inference across 2,955 held-out 10-kb windows completes in 18.5–19.1 s (∼6–7 ms/window).

For pan-cancer tumours, raw ATAC-seq signal *x* was log-transformed via 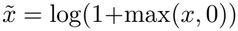, standardized per cohort using strictly training-only finite mean and standard deviation (*µ*_train_, *σ*_train_), and clipped to [−10, 10]:

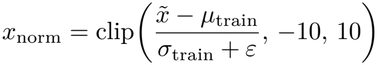

Pan-cancer models were trained with AdamW [54] (learning rate 3 × 10^−4^, seed 20261116). For out-of-fold evaluation of the 404-donor pan-cancer atlas (Supplementary Note 3), the 339 measured donors were partitioned into five cancer-stratified folds (68/68/68/68/67 donors). Each fold model was trained for a fixed 5 epochs (batch size 32; 16,085 optimizer steps) using fold-specific training-only ATAC normalization and evaluated exclusively on its held-out fold across all 102,928 windows (float16, metadata flag in_sample = false). The 65 ATAC-only donors were inferred using the five-fold ensemble (predicted_only = true). The fold-0 capacity ablation doubled *d*_model_ from 128 to 256 (∼4.5 M parameters) under the identical fold-0 split and 16,085-step schedule (Supplementary Fig. 7).

### 4.4 Wreath and Melody benchmarking and residual analysis

Because 78.16 M-parameter Wreath [27] (2,048-bp receptive field, variant-effect-oriented architecture, official checkpoint) and 40.3 M-parameter Melody-MT-39 [25] take DNA sequence alone whereas ChromaMethyl M3 (1.54 M; 51-fold smaller than Wreath and 26.1-fold smaller than Melody) conditions on DNA plus four local chromatin tracks, comparisons against Wreath, Melody and short-window DNA models (CpGenie [37], INTERACT [38], iDNA-ABT [55], MEDNA-DFM [56]) assess task-level performance on identical GRCh38 CpG masks. The matched M3 versus M0 and 5ch versus 4ch comparisons estimate the contribution of chromatin within each architecture. On the 38 exact-matched GSE186458 tracks (chr8/9 strictly held out for both Wreath and ChromaMethyl; chr10 held out for ChromaMethyl and in-sample for Wreath; the sole excluded 39th track is Bone marrow erythrocyte progenitors (GSM5652274), which is absent from Wreath’s 296 released targets, whereas Melody-only chr5 clean retains all 39 tracks), Wreath, official 1M-step Melody-MT-39 and ChromaMethyl were scored on identical GRCh38 CpG masks (Supplementary Tables 2, 5–6). To control for training budget (300k versus 1M steps), we additionally trained the 40.29 M Melody-MT-39 architecture from scratch for 300,000 steps on identical chromosome splits (chr8/9/10 and chr5 held out; seed 31, cosine schedule 3 × 10^−4^ → 1 × 10^−5^). On held-out chr10 (38 tracks), cell-type-specific contrast was isolated by subtracting each CpG’s cross-track mean across variable sites (s.d. *>* 0.10, *n* = 65,972), and Wreath residual recovery correlated Wreath’s prediction residual 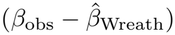 directly against the prediction difference between ChromaMethyl and Wreath 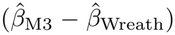. Strictly held-out chr8/9 differential immune Δ*β* benchmarking (**Fig. 3l**) evaluated all four models on identical masked contrasts (*n* = 145,196, |Δ*β*_obs_| ≥ 0.15).

### 4.5 Squared-error decomposition, post-hoc recalibration and CpG ambiguity analysis

To separate global baseline rescaling from cell-type-specific prediction gains on chr10 (Supplementary Note 2), the M0-to-M3 squared-error reduction at CpG *i* across tracks *t* ∈ {1, …, *T* } was decomposed orthogonally into a shared cross-track mean component and a zero-mean cell-type contrast component:

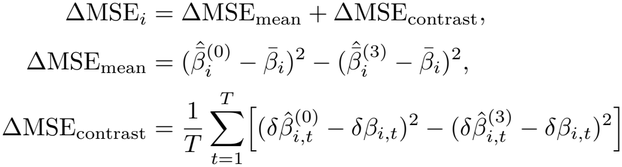

where 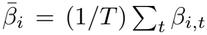 and 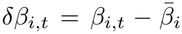. To test whether contrast gains could be mimicked by post-hoc calibration, affine, local ridge and nonlinear probe recalibrators were fitted strictly on independent chr7 predictions and applied frozen to held-out chr10 (with nonlinear probes evaluated on held-out 1-Mb blocks; Supplementary Table 10).

### 4.6 Regulatory localization, ENCODE ChIP-seq, 72-TF grammar and ASCA–meQTLs

Top-10% contrast-gain CpGs across all eight immune lineage contrasts were tested for enrichment in ENCODE4 cCREs (dELS, PLS, CGI) [13,57] and hg38-lifted Roadmap enhancers [14] via Cochran–Mantel–Haenszel (CMH) stratified odds ratios against feature-matched background CpGs. Sequence motif scanning (JASPAR 2024 [58]) and orthogonal experimental ENCODE TF ChIP-seq binding overlaps across 19 hematopoietic regulators (**Fig. 3d**) were evaluated against 1:5 GC-, CpG-density- and baseline-matched backgrounds, quantifying directional polarity as log_2_(OR_hyper_*/*OR_hypo_). Systematic *in silico* insertion of 72 canonical JASPAR/Vierstra human consensus motifs centered at position 5,000 within 14 held-out chr8/9/10 windows profiled sequence-intrinsic activity on frozen M0_seed31_300k (±150 bp core mean Δ*β*, −600 to +600 bp spatial decay in Supplementary Fig. 2, and dual Ward clustering of the 39 × 36 active motif matrix in **Fig. 3m**), while chromatin-state gating (**Fig. 4h**) evaluated all 72 motifs inside frozen four-mark M3_seed31_300k across five ChromHMM states [41].

For genetic variant boundaries (Supplementary Note 4), 1,331 GTEx WholeBlood *cis*-meQTLs [8] were stratified by SNP–CpG distance (≤ 100 bp, 101–1,000 bp, *>* 1 kb) under frozen static reference chromatin.

Held-out chr8 same-cohort enhancer ASCA–meQTL pairs (*n* = 1,124 FDR *<* 0.05, Zenodo 19630321 [39], lifted from T2T-CHM13v2 to GRCh38 with 98.0% allele verification) were evaluated under static chromatin, 78.16 M Wreath and allele-specific chromatin scaling (+ASCA) on both M3 and frozen 8ch→1 (**Fig. 4b,c**, Supplementary Fig. 3, Supplementary Table 4). For the four distinct TF-superfamily endogenous held-out SNP cases (CTCF chr8:144,277,756 G→A; SPI1/PU.1 chr9:131,477,636 A→G; CEBPB chr10:13,236,289 T→C; EBF1 chr10:100,562,098 C→A; Supplementary Table 9), 3.6-kb Reference versus Alternate CpG stem tracks and 16-step Integrated Gradients [40] (±24 bp zoomed from a uniform 0.25 nucleotide baseline) were computed on frozen M0_seed31_300k; canonical RCSB PDB crystal assemblies (5T0U, 1PUE, 6MG1, 3MLP) were raytraced in uniform matte PyMOL style as structural context. External ATAC-conditioned variant benchmarking against Methven [33] (hg19 liftover, official small 20-kb weights, 1,091 matched and 1,095 audited pairs) is detailed in Supplementary Note 5 and Supplementary Table 22.

### 4.7 Zero-shot normal organs, BLUEPRINT quality scoring and external inference protocol

For each of the 19 EN-TEx/ENCODE five-modality normal samples, GRCh38 chr10 100-bp bigWig signals (ATAC-seq or DNase-seq, H3K27ac, H3K4me1, H3K27me3) were 99th-percentile normalized to [0, 1] and evaluated with frozen 8ch1_unseen_shared_s31_300k.pt against matched WGBS CpGs (coverage ≥ 5) on the 107,172 held-out chr10 CpG panel (Supplementary Table 7). For equal-input normal-organ benchmarking across the same 19 samples, Global Ridge (*α* = 10) and HistGBM (max_iter=200, max_depth=6) were trained under eight-donor leave-one-donor-out (LODO) cross-validation using 22 identical-input local features per CpG: 99th-percentile-normalized centre 100-bp bin, ±200 bp, ±500 bp and ±1,500 bp means plus ±500 bp max across all four chromatin marks (20 features) combined with local DNA GC content and CpG density (2 features). Within-donor cross-organ contrasts correlated observed versus predicted Δ*β* on |Δ*β*_obs_| ≥ 0.20 DMRs across 20 identical-DNA organ pairs; cross-donor same-organ swaps exchanged all four chromatin tracks across 12 directed pairs between unrelated donors of the same organ (Supplementary Table 8). For the six primary myeloid BLUEPRINT donors [15], the label-free panel-compatibility quality score *Q*_int_ averaged within-cell-type z-scores of panel-wide mean-track Spearman correlation, negated absolute binary-breadth gap (−|Δbreadth|) and intermark correlation across the four chromatin tracks (Supplementary Fig. 4).

Frozen cross-platform external tumour evaluation on primary AML WGBS (GSE152136 [42], *n* = 12) and ENCODE cancer cell lines (A549, HepG2, K562) used canonical 23-cancer checkpoints pan_cancer_5ch_best.pt (SHA256 6b6f80ee…) and pan_cancer_4ch_best.pt (SHA256 d6ba103e…) across 256 deterministic chr10 windows with fixed pooled TCGA training-only ATAC normalization (*µ* = 1.1944, *σ* = 0.8680, clipped to [−10, 10]; transductive self-z and 256–1,024-anchor linear recalibration recorded separately; Supplementary Fig. 6, Supplementary Table 12). Clinical confounder auditing across 169 six-cancer tumours adjusted for ABSOLUTE purity/ploidy [43], GISTIC FGA [44], stage, age and sex via multivariable OLS and tertile models with 1,000-iteration bootstrap 95% CIs. Equal-input tabular baselines (Global Ridge, Global HistGBM and Per-CpG Ridge) were trained on identical 5-fold splits across 5,000 deconvolution reference CpGs using multiscale DNA (±100, ±500, ±2,000 bp GC/CpG density) and multiscale ATAC summaries (Supplementary Fig. 7, Supplementary Table 14). Full protocols for per-donor DeepMethylation [36] retraining across 16 BRCA donors, cross-sample variable-CpG correlation (*n* = 41,141), held-out BRCA ATAC input-masking sensitivity (TCGA-A2-A0SV) and the Corgi [32] 524-kb technical compatibility audit are provided in Supplementary Note 5 and Supplementary Tables 21–24.

We evaluated the 524-kb RNA-conditioned model Corgi [32] in a technical compatibility test. Its internal atac and wgbs channels showed expected inverse promoter coupling (*r* = −0.223). Its uncalibrated non-negative wgbs coverage output (0.48–1.15 on chr10), 64-bp bin resolution, RNA-seq conditioning modality and incompatibility with our standardized TCGA ATAC feature cache (maximum *r* = 0.125 across 169 donors, while our local EN-TEx cache lacked matched RNA-seq) prevented a direct single-CpG *β*-value benchmark (Supplementary Note 5, Supplementary Table 24).

### 4.8 CATlas scATAC transfer, downstream pan-cancer atlas and RNA-seq validation

For the CATlas 111-cell adult pseudobulk scATAC pilot (GSE184462, 111 adult bigWigs out of 186 total tracks), 100-bp ATAC tracks across 1,020 held-out chr10 windows (111 × 1,020 × 100) were scored with frozen pan_cancer_5ch_best.pt, 4ch DNA-only and zero-ATAC controls; 19 same-lineage chr10 pairs (107,139 CpGs) and 3 chr8/9 pairs (∼658,000 CpGs/track) were evaluated against the 39-track reference panel alongside mismatched-truth and window-shuffled controls (Supplementary Fig. 5). Five-fold OOF downstream biological evaluation across 339 measured tumours comprised: (i) pan-cancer KMeans (*k* = 23) on the 50,000 most variable CpGs; (ii) 18-cohort DMC concordance; (iii) 39-cell-type NNLS deconvolution [4,5] aggregated into epithelial/tumour (21), stromal (8) and total immune (all immune lineages) compartments (Supplementary Table 13); (iv) single-locus ±10 kb promoter case studies across eight canonical drivers (*FOXA1, ESR1, ERBB2, GATA3, HNF4A, PAX8, GSTP1, VIM* ; Supplementary Fig. 8); (v) long-range 10–250 kb *cis* co-methylation across five drivers with 1,000-resample bootstrap CIs; and (vi) a 23-cancer multiclass logistic primary-site classifier trained strictly on the 339 OOF donors and evaluated on the 65 ATAC-only tumours (Supplementary Table 17).

For the 62/62 evaluable ATAC-only donors with paired TCGA RNA-seq, promoter methylation (TSS ±1.5 kb) was correlated against gene expression via per-gene Spearman correlation (200 patient-label permutations per cohort, *P* = 0.005) and per-donor cross-gene Spearman correlation comparing 5ch versus 4ch (Supplementary Tables 15–16). Cross-role directional replication mapped each 450K CpG to the nearest deduplicated GENCODE v47 protein-coding TSS within ±2 kb (13,904 genes with ≥ 5 promoter CpGs), mean-centering promoter *β* and log_2_(TPM + 1) within each cohort separately across disjoint measured (*n* = 216, 20 non-BRCA cohorts) and ATAC-only (*n* = 62) arms and testing replication of measured-negative genes (*ρ*_meas_ ≤ −0.20, *n* = 1,234) via one-sided exact binomial and two-sample Mann–Whitney *U* tests (Supplementary Fig. 9, Supplementary Table 18).

### 4.9 Representation geometry, dinucleotide occlusion and latent-coupling probes

For progressive representation-geometry analysis (**Fig. 8a**), frozen 4ch and 5ch checkpoints were evaluated across 360 CpG-rich 10-kb windows in eight TCGA cohorts (LIHC, LGG, GBM, KIRC, LUSC, ESCA, THCA, BLCA); 128-dimensional activations at five stages (Pure noise, 4ch *h*_0_, 4ch *h*_2_, 5ch *h*_2_, 5ch dec) were projected via 2D UMAP [59] (n_neighbors=35, min_dist=0.68, spread=1.35, cosine metric) over 1,500 balanced held-out CpGs per cohort and scored by exact 2D Balanced Silhouette Score. For the 16-dinucleotide occlusion atlas (**Fig. 8d,h**), 1,813 interior CG CpGs across eight chromatin contexts (*n* = 164–240 per context, packed at ≥ 320 bp separation, crosstalk *<* 2.1 × 10^−5^) underwent non-overlapping 2-bp zero-occlusion across −10 to +10 bp identically in frozen 4ch and 5ch (76,146 forward passes). For *in silico HNF4A* peak knockouts and attention hooks (**Fig. 8e–g**, Supplementary Fig. 10), frozen 5ch was evaluated across chr20:44,350,700– 44,360,700 (61 TSS CpGs) in LIHC (*n* = 6) versus GBM (*n* = 4) under intact, distal (*>* 500 bp), TSS-core (±500 bp), sliding-band and all-zero ATAC knockouts, extracting 100 × 100 RegionTransformer Layer-2 attention matrices via Q/K forward hooks plus learned DistanceBias. Extended temporal (acute 24-h CTCF-AID GSE153237 [45]), depth-thinning and fine-mapped chr10 variant audits are documented in Supplementary Fig. 10 and Supplementary Tables 19–20.

## Supporting information

This is the supplementary material.

## 5 Data and code availability

Publicly accessible source datasets include GSE186458 (39-cell-type atlas), EN-TEx and ENCODE five-modality normal tissues (https://www.encodeproject.org/), Roadmap Epigenomics, CATlas (GSE184462), GSE166844, GSE152136, GSE153237, GTEx meQTLs, Zenodo 19630321 (ASCA–meQTLs), Zenodo 18656854 (islets) and NCI GDC TCGA-ATAC/450K/RNA-seq; BLUEPRINT myeloid tracks are under controlled EGA access (EGAD00001005199). The canonical 404-donor OOF pan-cancer atlas, frozen checkpoints, standalone CLI (chromamethyl), Colab notebook and reproducible analysis scripts are hosted on GitHub (https://github.com/oyama-mahiro-0828/ChromaMethyl, with the complete data and checkpoint bundle attached to release v1.0.0) and will be archived on Zenodo upon publication.

## 6 Acknowledgements

We thank the contributors of TCGA, ENCODE, EN-TEx, Roadmap Epigenomics, BLUEPRINT, Loyfer et al., Wreath, Melody and the public GEO/Zenodo cohorts. [Funding sources to be completed prior to submission.]

## 7 Author contributions

Z.D., Y.X. and Y.Q. contributed equally. X.L., C.Y. and T.L. conceived and supervised the study and acquired funding. Z.D. designed the computational framework, developed the core software and analysis pipeline, performed the primary analyses, prepared the figures and drafted the manuscript. Y.X. and Y.Q. contributed to study design, data curation, benchmarking, validation and manuscript revision. M.W., S.L., Yuzhi Yuan, P.C., J.C., Y.N., Z.Y., Yingying Yu, D.H., X.H., C.L., Z.S., C.S.L. and H.L. assisted with data curation, analysis, validation and figure preparation. X.L., C.Y. and T.L. critically revised the manuscript with input from all authors. All authors discussed the results and approved the final manuscript.

