## Supplementary material for "Decoding context-specific DNA methylation from local chromatin across human tissues and cancers": This is the supplementary material.

Supplementary Information for “Decoding context-specific DNA methylation from local chromatin across human tissues and cancers” (5 Supplementary Notes, 10 Supplementary Figures, 24 Supplementary Tables)

---

### Contents



- **Supplementary Notes 1–5**:
  1. **Supplementary Note 1**: Mathematical formulation of the ChromaMethyl 10-kb architecture, multi-scale skip fusion, `RegionTransformer` `DistanceBias`, masked BCE + regional auxiliary loss and parameter accounting (1.54 M / 1.19 M / 0.31 M).
  2. **Supplementary Note 2**: Orthogonal squared-error decomposition ($\Delta\text{MSE}_{\text{mean}}$ vs. $\Delta\text{MSE}_{\text{contrast}}$), `chr7`$\rightarrow$`chr10` recalibration irreducibility (71.9%) and CpG decision-boundary ambiguity analysis.
  3. **Supplementary Note 3**: Strict 5-fold cancer-stratified OOF zero-leakage protocol, fold-specific ATAC normalization, equal-input tabular baseline contract and 13,904-gene cross-role RNA-seq replication.
  4. **Supplementary Note 4**: Genetic variant buffering under static reference chromatin versus allele-specific chromatin (+ASCA) and steady-state equilibrium versus acute 24-h perturbation timescales.
  5. **Supplementary Note 5**: External epigenomic baselines (DeepMethylation, Methven and Corgi technical compatibility audit), cross-sample dynamic variance on top 10% variable CpGs and ATAC input-masking sensitivity.
- **Supplementary Figs. 1–10** (zero-duplicate panels strictly complementary to Main Figs. 1–8):
  1. **Supplementary Fig. 1**: Normal 39-track raincloud distributions, 38-track Wreath gain scatter, 8-metric chromatin-state radars and zoomed 5-lineage polar radars (7 panels; complements Main Fig. 2).
  2. **Supplementary Fig. 2**: Directional $-600$ to $+600$ bp TF spatial decay, 4-lineage `chr8/9` SOTA and `chr10` ablation polar radars and 7-model 39-track distributions (complements Main Figs. 2–3).
  3. **Supplementary Fig. 3**: Held-out `chr8` ASCA–meQTL coupling, partial-$r$ added value, weak-ASCA rescue and wide 151-bp `CTCF`/`SPI1` variant logos (6 panels; complements Main Fig. 4).
  4. **Supplementary Fig. 4**: BLUEPRINT six-donor LODO/$Q_{\text{int}}$ sensitivity, EN-TEx/ENCODE 19-organ equal-input LODO Spearman/AUROC and 20-pair identical-DNA DMR recovery (6 panels; complements Main Fig. 5a–d).
  5. **Supplementary Fig. 5**: CATlas `chr8/9` replication, EN-TEx/ENCODE 19-organ per-organ LODO gain waterfall and 12-pair cross-donor swap concordance (complements Main Fig. 5a,c,e).
  6. **Supplementary Fig. 6**: LOCO scatter, external AML/ENCODE all-CpG sensitivity, AML 90.7% donor-swap retention and TCGA multivariable/stage controls (6 panels; complements Main Figs. 5g, 6c–h).
  7. **Supplementary Fig. 7**: Strict 5-fold OOF equal-input baselines, Fold-0 capacity, clustering, deconvolution, chromatin depth thinning and sparse scATAC boundary (6 panels; complements Main Figs. 6–7).
  8. **Supplementary Fig. 8**: Expanded single-locus pan-cancer case studies (*ESR1*, *ERBB2*, *GATA3*, *HNF4A*) and 65 ATAC-only primary-site cohort breakdown (6 panels; complements Main Fig. 7a–h).
  9. **Supplementary Fig. 9**: Cross-role 13,904-gene promoter $\beta$–RNA-seq directional replication across disjoint measured and ATAC-only arms (complements Main Fig. 7i–j).
  10. **Supplementary Fig. 10**: *HNF4A* sliding-band knockout, per-head L2 attention, 8-context central CpG $z(0)$ relaxation, dinucleotide contrast and complete 8-cancer 40-panel UMAP atlas (6 panels; complements Main Fig. 8).
- **Supplementary Tables 1–4**: Core study cohorts (Table 1), normal-panel benchmark vs. 78.16 M Wreath and 40.3 M Melody (Table 2), cross-cohort/zero-shot organ/OOF summary (Table 3) and held-out `chr8` ASCA–meQTL benchmark (Table 4).
- **Supplementary Tables 5–9**: Full 38-track per-cell-type `chr8/9` benchmark (Table 5), full 38-track `chr10` benchmark (Table 6), full 19-sample EN-TEx/ENCODE normal organ benchmark (Table 7), 20 within-donor identical-DNA cross-organ pairs and 12 cross-donor swap pairs (Table 8), and 4-TF superfamily SNP/PDB structural inventory (Table 9).
- **Supplementary Tables 10–17**: Detailed attribution/MSE summary (Table 10), 23-cancer strict 5-fold OOF (Table 11), external cohort breakdown (Table 12), 339-donor downstream utility (Table 13), equal-input tabular baselines (Table 14), 62 ATAC-only RNA-seq (Table 15), 4ch vs. 5ch RNA control (Table 16) and per-donor TOO predictions for all 65 ATAC-only tumours (Table 17).
- **Supplementary Tables 18–20**: Cross-role 13,904-gene promoter $\beta$–RNA directional replication (Table 18), *in silico* chromatin depth thinning (Table 19) and extended CTCF-AID / Finemap×GoDMC / sparse scATAC sensitivity audits (Table 20).
- **Supplementary Tables 21–24**: Per-donor DeepMethylation benchmark across 16 BRCA donors (Table 21), matched `chr8` ASCA–meQTL comparison against Methven and 1,095-pair sign/slope audit (Table 22), cross-sample variable-CpG correlation and ATAC input-masking sensitivity (Table 23), and Corgi 524-kb technical smoke-test and 169-donor compatibility audit (Table 24).

### Supplementary Note 1: Mathematical Formulation of ChromaMethyl

ChromaMethyl maps a 10-kb GRCh38 DNA window $S \in \{0,1\}^{4\times 10000}$ concatenated with $K$ local chromatin signal tracks binned at 100 bp and piecewise-constantly upsampled to base resolution $C \in \mathbb{R}^{K\times 10000}$ into base-resolution methylation logits $Z \in \mathbb{R}^{T\times 10000}$, with predicted methylation probabilities $\hat{\beta}_{i,t} = \sigma(Z_{t,i})$. Across all three operating regimes, the identical backbone differs solely in input channel width $C_{\text{in}} = 4 + K$ and output track count $T$:

1. **39-track normal panel (M3 / M0)**: $K = 39 \times 4 = 156$, $C_{\text{in}} = 160$, $T = 39$, total trainable parameters 1,541,399 (51-fold smaller than 78.16 M Wreath and 26.1-fold smaller than 40.3 M Melody-MT-39). In the matched DNA-only control M0, channels 4:160 are deterministically zeroed at input while retaining identical weight shapes, initialization and 300,000-step schedules.

2. **Zero-shot cell-type-agnostic transfer (8ch→1)**: $K = 4$ (ATAC/DNase, H3K27ac, H3K4me1, H3K27me3), $C_{\text{in}} = 8$, $T = 1$, 309,707 parameters, with no cell-type lookup embeddings.

3. **Pan-cancer single-modality tumour model (5ch / 4ch)**: $K = 1$ (bulk tumour ATAC-seq), $C_{\text{in}} = 5$, $T = 1$, 1,194,315 parameters (matched 4ch DNA-only control: $C_{\text{in}} = 4$).

**Multi-scale encoder and `DistanceBias` attention.** A wide-receptive-field stem $\text{Conv1d}(C_{\text{in}}, 128, k = 17, p = 8)$ projects $X = [S; C]$ to $h_0 \in \mathbb{R}^{128\times 10000}$ (1 bp). Four `LocalResidualBlock(128)` stages interleaved with three `AvgPool1d` layers (strides $4, 5, 5$) produce skip tensors $h_1 \in \mathbb{R}^{128\times 2500}$ (4 bp), $h_2 \in \mathbb{R}^{128\times 500}$ (20 bp) and bottleneck tokens $H \in \mathbb{R}^{100\times 128}$ (100 bp). Two 4-head `RegionTransformerLayer` blocks apply relative-distance-biased multi-head self-attention:

$$\text{Attn}_h(Q, K, V) = \text{softmax}\left(\frac{Q_h K_h^\top}{\sqrt{d_h}} + B_h(|u - v|)\right) V_h, \quad u, v \in \{1, \ldots, 100\}$$

where $B_h(|u - v|)$ is a learned symmetric Toeplitz distance bias per head $h$ ($d_h = 32$). The U-Net decoder (`BaseDecoderArmV2`) upsamples $100 \to 500 \to 2{,}500 \to 10{,}000$ bp while injecting skip maps through zero-initialized $1 \times 1$ residual gates, ensuring stable gradient flow from base-resolution CpG losses back to both local motif filters and 100-bp transformer tokens.

**Masked training objective.** Supervision is restricted strictly to valid observed CpG positions ($m_{i,t} \in \{0, 1\}$) via masked binary cross-entropy:

$$\mathcal{L}_{\text{base}} = \frac{\sum_{i,t} m_{i,t}\, \text{BCEWithLogits}(z_{i,t}, \beta_{i,t})}{\sum_{i,t} m_{i,t}}, \qquad \mathcal{L}_{\text{total}} = \mathcal{L}_{\text{base}} + \lambda_r \mathcal{L}_{\text{region}} + \lambda_c \mathcal{L}_{\text{count}}$$

with $(\lambda_r, \lambda_c) = (1.0, 0.1)$ on the 39-track normal panel and $(0, 0)$ on pan-cancer and 8ch→1 transfer models.

### Supplementary Note 2: Orthogonal Squared-Error Decomposition & Recalibration Proof

Because average methylation levels vary widely across genomic compartments, aggregate correlation or raw MSE improvements can be confounded by global mean rescaling. For any held-out CpG $i$ observed across $T$ cell types, let $\bar{\beta}_i = \frac{1}{T}\sum_{t=1}^{T} \beta_{i,t}$ denote the cross-track baseline mean and $\delta\beta_{i,t} = \beta_{i,t} - \bar{\beta}_i$ the zero-mean cell-type-specific contrast. By orthogonality ($\sum_t \delta\beta_{i,t} = 0$), the per-CpG squared error of any predictor $\hat{\beta}$ splits exactly into two non-overlapping terms:

$$\frac{1}{T}\sum_{t=1}^{T} (\hat{\beta}_{i,t} - \beta_{i,t})^2 = (\hat{\bar{\beta}}_i - \bar{\beta}_i)^2 + \frac{1}{T}\sum_{t=1}^{T} (\delta\hat{\beta}_{i,t} - \delta\beta_{i,t})^2.$$

Accordingly, the squared-error reduction from DNA-only M0 to four-mark M3 decomposes identically as $\Delta\text{MSE}_i = \Delta\text{MSE}_{\text{mean}} + \Delta\text{MSE}_{\text{contrast}}$. Across held-out `chr10`, fitting affine, local-ridge and nonlinear post-hoc recalibrators strictly on independent `chr7` predictions and evaluating frozen on `chr10` demonstrates that 71.9% (95% CI 65.7–77.5%) of $\Delta\text{MSE}_{\text{contrast}}$ cannot be recovered by any monotone or block-level recalibration of DNA-only outputs (Main Fig. 3i, Supplementary Table 10). Stratifying single-CpG binary error ($\beta \geq 0.5$) by M0 prediction ambiguity $a_{i,t} = 0.5 - |\hat{\beta}_{i,t}^{(0)} - 0.5|$ further confirms that net chromatin rescue ($\text{Rescued} - \text{Harmed}$) concentrates monotonically in ambiguous intermediate-methylation enhancers (Q4–Q5), where DNA sequence alone cannot disambiguate context-specific demethylation.

### Supplementary Note 3: Zero-Leakage 5-Fold OOF Protocol & Cross-Role RNA-seq Contract

To eliminate any possibility of patient-, fold- or cohort-level data leakage in the 404-donor TCGA pan-cancer methylome atlas:

1. **Disjoint donor partitioning**: All 339 QC-passed primary tumours with paired 450K methylation and bulk ATAC-seq were stratified by cancer type into five disjoint folds (68/68/68/68/67 donors). All 65 ATAC-only donors lacking 450K arrays were held out exclusively for ensemble inference (`predicted_only = true`).
2. **Fold-specific training-only normalization**: Within each fold $f \in \{0, \ldots, 4\}$, log-transformed ATAC tracks $\tilde{x} = \log(1 + \max(x, 0))$ were standardized using finite $(\mu_{\text{train},f}, \sigma_{\text{train},f})$ estimated strictly on the four training folds and clipped to $[-10, 10]$. Held-out predictions were written directly to `float16` OOF matrices flagged `in_sample = false`.
3. **Leave-one-cancer-out (LOCO) & external contract**: For unseen cancer types (6 LOCO cohorts) and external WGBS cohorts (12 primary AML donors `GSE152136`, 3 ENCODE cancer lines), frozen checkpoints used the pooled 23-cancer training-only ATAC statistics ($\mu = 1.1944, \sigma = 0.8680$), with transductive `self-z` and 256–1,024-anchor linear recalibration recorded separately as explicit adaptation sensitivities (Supplementary Fig. 6, Supplementary Tables 3, 12).
4. **Cross-role 13,904-gene RNA-seq replication**: Every mapped 450K CpG was assigned to the nearest deduplicated GENCODE v47 protein-coding TSS within $\pm 2$ kb (retaining all 13,904 genes with $\geq 5$ promoter CpGs and finite expression in both disjoint arms: $n = 216$ measured tumours across 20 non-BRCA cohorts vs. $n = 62$ ATAC-only tumours across BRCA/COAD/SKCM/UCEC). Within-cohort mean-centered Spearman correlations replicate 97.2% of measured-negative genes ($\rho_{\text{meas}} \leq -0.20$, $n = 1{,}234$, exact binomial $P = 1.8 \times 10^{-27}$; Supplementary Table 18).

### Supplementary Note 4: Genetic Variant Buffering, ASCA Coupling & Perturbation Kinetics

Conditioning a methylome model on local chromatin exposes two fundamental physical principles of gene regulation:

1. **Static-chromatin buffering versus allele-specific chromatin resolution**: When evaluating germline *cis*-meQTLs under *frozen static reference chromatin* (GTEx WholeBlood, $n = 1{,}331$; Main Fig. 4a), holding the reference chromatin tracks constant while mutating only the DNA sequence artificially suppresses the predicted $\Delta\beta$ at proximal SNPs ($\leq 100$ bp) because the model treats invariant open/closed chromatin as overriding evidence against a local methylation shift. Supplying the true *allele-specific chromatin accessibility* (+ASCA) across held-out `chr8` enhancer ASCA–meQTL pairs ($n = 1{,}124$ FDR $< 0.05$ pairs spanning 1,002 unique SNPs and 497 unique enhancer peaks, T2T-CHM13v2→GRCh38 liftover, 98.0% allele-verified; deduplicating to one entry per unique SNP or peak preserves $r = 0.628$ vs. 0.416 and 0.645 vs. 0.513 for Wreath; Main Fig. 4b–c, Supplementary Fig. 3, Supplementary Table 4) completely resolves this boundary, elevating ChromaMethyl from $r = 0.126$–$0.320$ (static) to $r = 0.610$–$0.650$ (77.1–77.5% direction accuracy) and outperforming 78.16 M DNA-only Wreath ($r = 0.386$, 64.3%) by +0.264 Pearson $r$. Moreover, benchmarking against a direct raw −ASCA-only baseline ($r = 0.642$, $\rho = 0.644$, 79.6% dir., $R^2 = 0.412$) confirms that ChromaMethyl adds substantial independent DNA-sequence context beyond linear ASCA pass-through: partial $r(8\text{ch} \to 1 \mid \text{ASCA}) = 0.334$ ($P = 1.1 \times 10^{-30}$; joint $R^2 = 0.477$), outperforming raw −ASCA on weak/moderate ASCA variants ($|\text{AI}| < 0.25$, $n = 534$: $r = 0.518$ vs. 0.429) and rescuing 20.1% (46/229) of sign-discordant variants.
2. **Steady-state equilibrium versus acute 24-h depletion kinetics**: Active TET-mediated demethylation and passive replication-coupled dilution operate over cell-division timescales (48–72 h+) substantially slower than rapid transcription-factor eviction. Consequently, models trained on steady-state primary tissues and tumours learn equilibrium chromatin–methylation coupling rather than instantaneous 24-h chromatin loss, as verified directly in the acute 24-h `CTCF-AID` degron control (`GSE153237`: static baseline intact at $\rho = 0.463/0.464$, +0.16 over DNA-only, whereas 24-h $\Delta$ATAC is uncoupled from 24-h $\Delta\beta$; Supplementary Fig. 10, Supplementary Table 20).

### Supplementary Note 5: External Epigenomic Baselines, Cross-Sample Variance & Input-Masking Sensitivity

1. **Per-donor DeepMethylation benchmark across 16 BRCA donors (Supplementary Table 21)**: To compare ChromaMethyl against a published sequence-plus-epigenome site-level classifier under matched domain conditions, DeepMethylation (414-bp `hg38` DNA sequence concatenated with 25 epigenomic features) was retrained per donor across 16 TCGA BRCA donors using identical chromosome splits (`chr1-11` training, `chr12-16` validation, `chr17-22` test; 20,000 CpGs per donor; binary label $\beta \geq 0.5$) rather than applying out-of-domain pretrained weights. Evaluated on the identical donors and CpGs, strict five-fold out-of-fold ChromaMethyl 5ch outperformed per-donor retrained DeepMethylation in 16/16 donors (mean AUROC 0.939 vs. 0.796; median 0.941 vs. 0.796; $\Delta = +0.143$, 95% CI 0.133–0.153; paired $t = 29.7$, $P = 9.8 \times 10^{-15}$; Wilcoxon $P = 3.1 \times 10^{-5}$).

2. **Matched `chr8` ASCA–meQTL comparison against Methven and sign/slope audit (Supplementary Table 22)**: Held-out `chr8` ASCA–meQTL pairs were lifted from GRCh38 to GRCh37/`hg19` ($n = 1{,}091$ matched pairs across all models; $n = 1{,}095$ pairs in the Methven head-consistency audit) and scored using official `Methven small` (20-kb) pretrained weights with the released DNABERT-2 embedding pipeline (200-kb `large` weights were not evaluated). Both Methven heads (`sign` binary classification and unsigned `slope` magnitude regression) were used as provided without REF/ALT sign recoding. Across the 1,095 audited pairs, Methven achieved 0.617 sign agreement with true slope direction against a 0.659 majority-class baseline, predicted-Up pairs exhibited a more negative true slope mean ($-4.72$) than predicted-Down pairs ($-1.65$), sign probability correlated weakly with true slope ($r = -0.102$, $\rho = -0.088$; forced sign inversion yields $\rho = +0.088$), and unsigned $|\text{slope}|$ showed no magnitude correlation ($r = -0.043$). On the 1,091 matched pairs, separating static versus allelic inputs shows that 0.31 M ChromaMethyl 8ch$\rightarrow$1 static ($r = 0.317$, $\rho = 0.237$, 63.2% direction accuracy) approached 78.16 M Wreath ($r = 0.384$, $\rho = 0.345$, 64.1%) and exceeded Methven ($r = -0.092$, $\rho = -0.149$, 61.6%), while conditioning on measured +ASCA lifted ChromaMethyl 8ch$\rightarrow$1 to $r = 0.650$, $\rho = 0.616$ and 77.5% direction accuracy.

3. **Cross-sample variable-CpG correlation and ATAC input-masking sensitivity (Supplementary Table 23)**: Because cross-CpG correlation partially reflects static genomic CpG-island versus gene-body structure, we computed per-CpG across-sample Pearson correlation across all 339 measured TCGA donors on the top 10% most variable CpGs ($n = 41{,}141$). ChromaMethyl 5ch achieved per-CpG across-sample Pearson $r = 0.399$, whereas DNA-only 4ch predictions are invariant across donors for any fixed CpG (zero cross-sample variance by construction, correlation undefined). To probe sensitivity to local chromatin span without retraining, we evaluated held-out BRCA donor `TCGA-A2-A0SV` (4,693 finite `chr10` CpGs across the first 10,000 windows) while zero-masking ATAC outside central $\pm 1$ kb, $\pm 2$ kb or $\pm 5$ kb (full 10-kb no-op) with 10-kb DNA held fixed. Restricting ATAC to $\pm 1$ kb or $\pm 2$ kb lowered Pearson correlation from 0.896 to 0.529 and 0.567 (MAE $0.116 \rightarrow 0.289/0.256$). Because masked inputs are out-of-distribution relative to full 10-kb training windows, this experiment measures input-masking sensitivity rather than a causal interaction radius.

4. **Corgi 524-kb technical smoke test and exclusion rationale (Supplementary Table 24)**: We verified the 524-kb RNA-conditioned sequence model `Corgi` (`corgi_model.pt`, 2.35 GB, Zenodo 18630048) on an RTX 5090 32 GB GPU with `flash-attn 2.8.3` on `chr10:1,000,000-1,524,288` for `TCGA-B1-A47N` (2,839/2,891 = 98.2% HGNC *trans*-regulator overlap; 205 finite 64-bp bins / 229 CpGs). Although Corgi's internal `atac` (channel 1) and `wgbs` (channel 21) tracks showed biologically expected inverse promoter coupling ($r = -0.223$, with ATAC peaks and WGBS dips at promoters), Corgi was excluded from the primary $\beta$-value benchmark for three structural incompatibilities: (i) its Poisson-multinomial `wgbs` channel (`clip=128, soft_clip=64, scale=1`, no sigmoid or $1 - \beta$ transform) outputs uncalibrated non-negative coverage-like values (0.48–1.15; raw Pearson $-0.365$, Spearman $-0.197$; inverted $1 - x$ Spearman $+0.197$ vs. ChromaMethyl OOF 0.382 at 64-bp bins); (ii) its `atac` channel showed near-zero alignment with our standardized 100-bp TCGA ATAC feature cache on `TCGA-B1-A47N` ($r = -0.006$, $\rho = 0.023$; $\pm 1{,}500$-bin shift scan max $r = 0.042$) and across all 169 cached TCGA donors (maximum $r = 0.125$ at row 49); and (iii) our local EN-TEx cache lacked matched RNA-seq expression required for Corgi's *trans*-regulator input.

### Supplementary Fig. 1

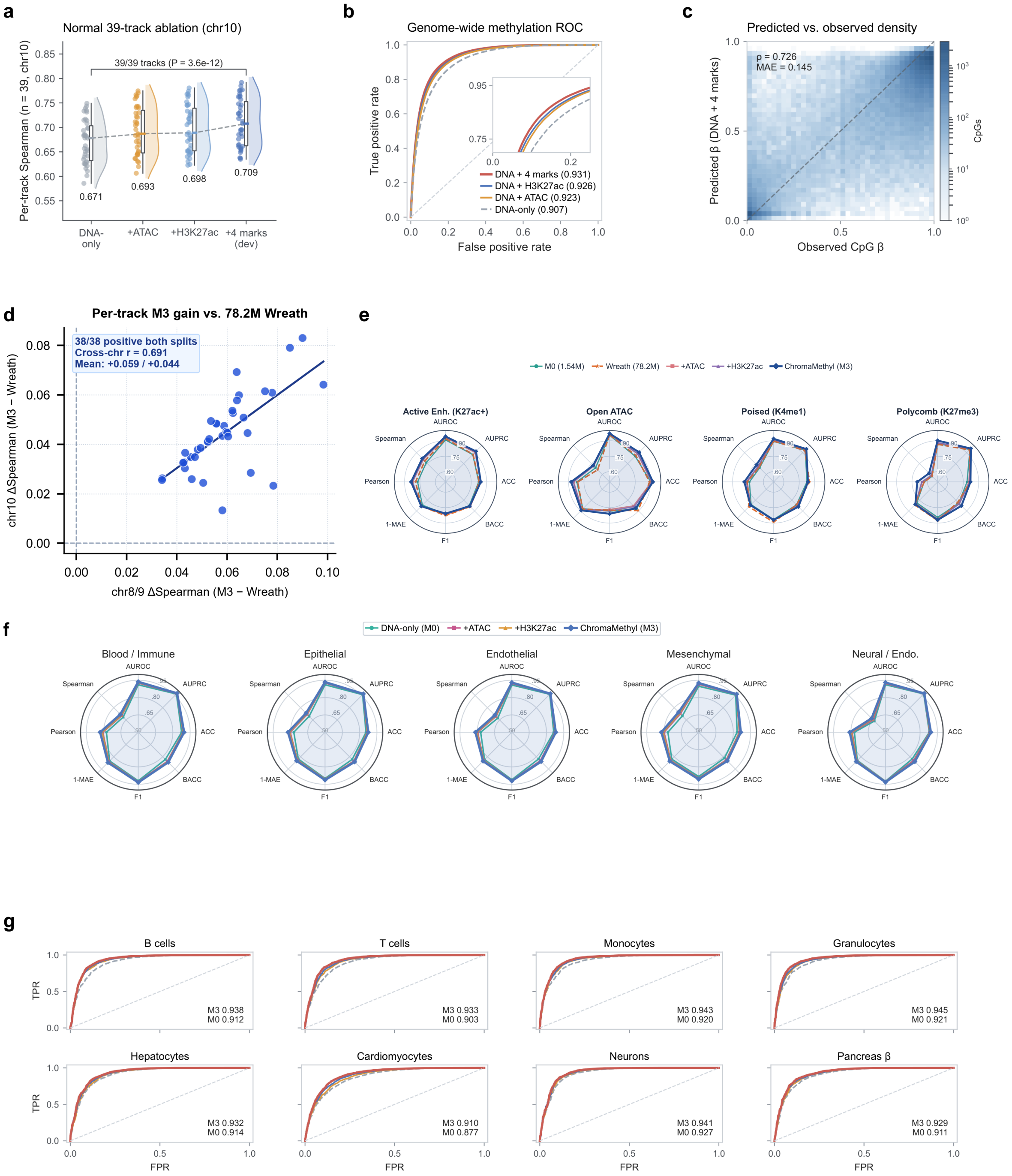



**Supplementary Fig. 1 | Normal 39-track benchmark distributions, 38-track Wreath gains, full 8-metric chromatin-state radars and 5-lineage polar radars (complements Main Fig. 2).** **a**, Per-track `chr10` Spearman raincloud distributions across 39 cell types (M0, +ATAC, +H3K27ac, +4 marks; 39/39 improved, $P < 10^{-11}$). **b**, CpG-level ROC curves ($\beta \geq 0.5$) with high-sensitivity zoom inset. **c**, Predicted versus observed CpG methylation log-density heatmap. **d**, Cross-chromosome concordance of per-track M3 gains over 78.16 M Wreath across all 38 exact-matched tracks (`chr8/9` vs. `chr10`; 38/38 positive on both splits). **e**, Full 8-metric polar radar envelopes across four regulatory chromatin states (Active Enh. K27ac+, Open ATAC, Poised K4me1, Polycomb K27me3; five arms incl. Wreath 78.2 M). **f**, Five-lineage zoomed 8-axis polar radar wall (0.50–1.00 radial scale). **g**, $2 \times 4$ per-lineage CpG-level ROC small-multiple grid.

### Supplementary Fig. 2

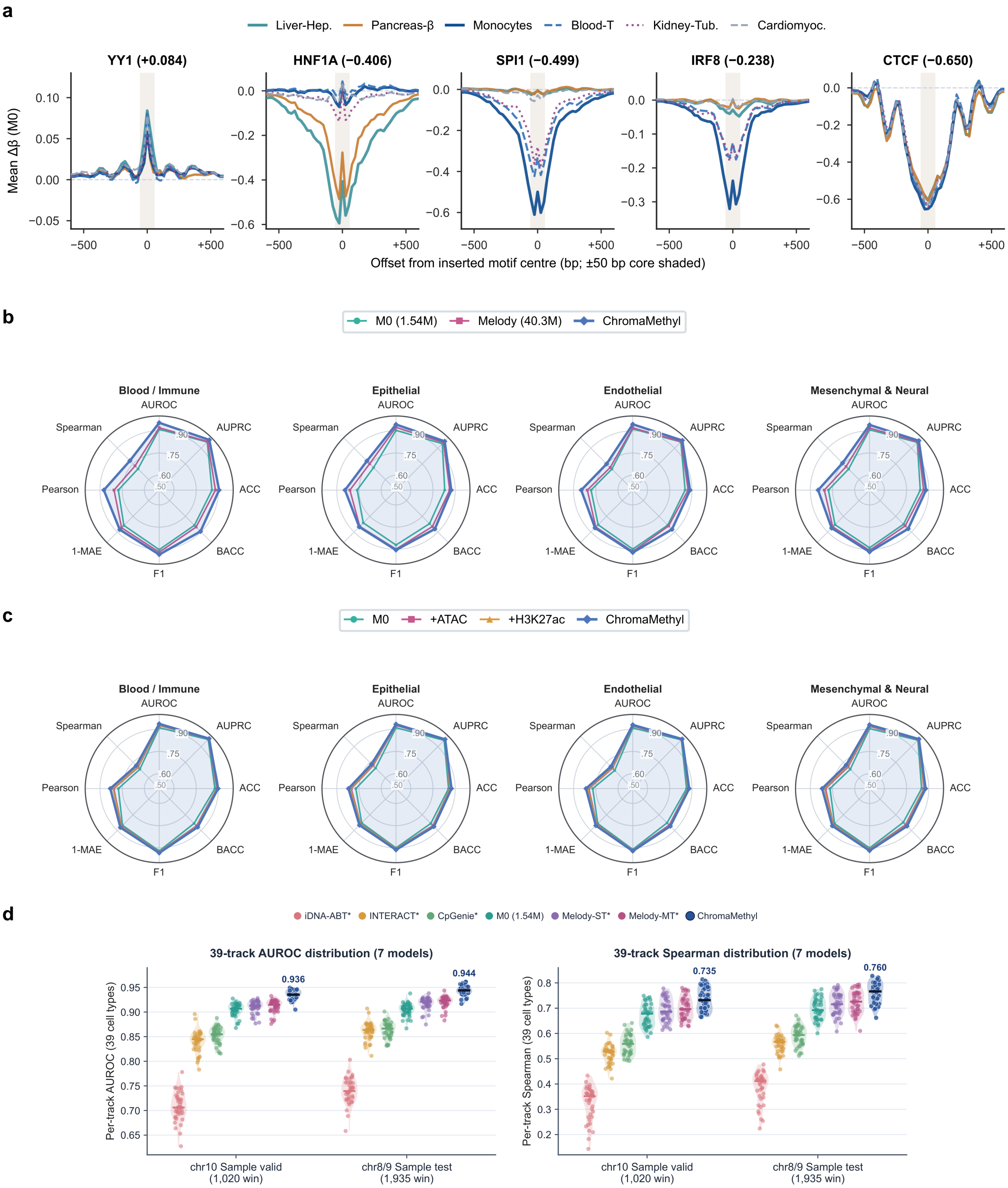



**Supplementary Fig. 2 | Directional TF spatial decay, 4-lineage `chr8/9` SOTA and `chr10` ablation polar radars and 7-model 39-track distributions (complements Main Figs. 2–3).** **a**, Directional $-600$ to $+600$ bp *in silico* motif insertion distance-decay profiles across five canonical human TFs. **b**, Four-lineage multi-metric polar radars comparing ChromaMethyl M3 against Melody and DNA-only baselines on held-out `chr8/9`. **c**, Four-lineage multi-metric polar radars across chromatin mark ablation conditions (M0, +ATAC, +H3K27ac, M3) on held-out `chr10`. **d**, Complete seven-model 39-track AUROC and Spearman distribution swarms across primary human cell types.

### Supplementary Fig. 3

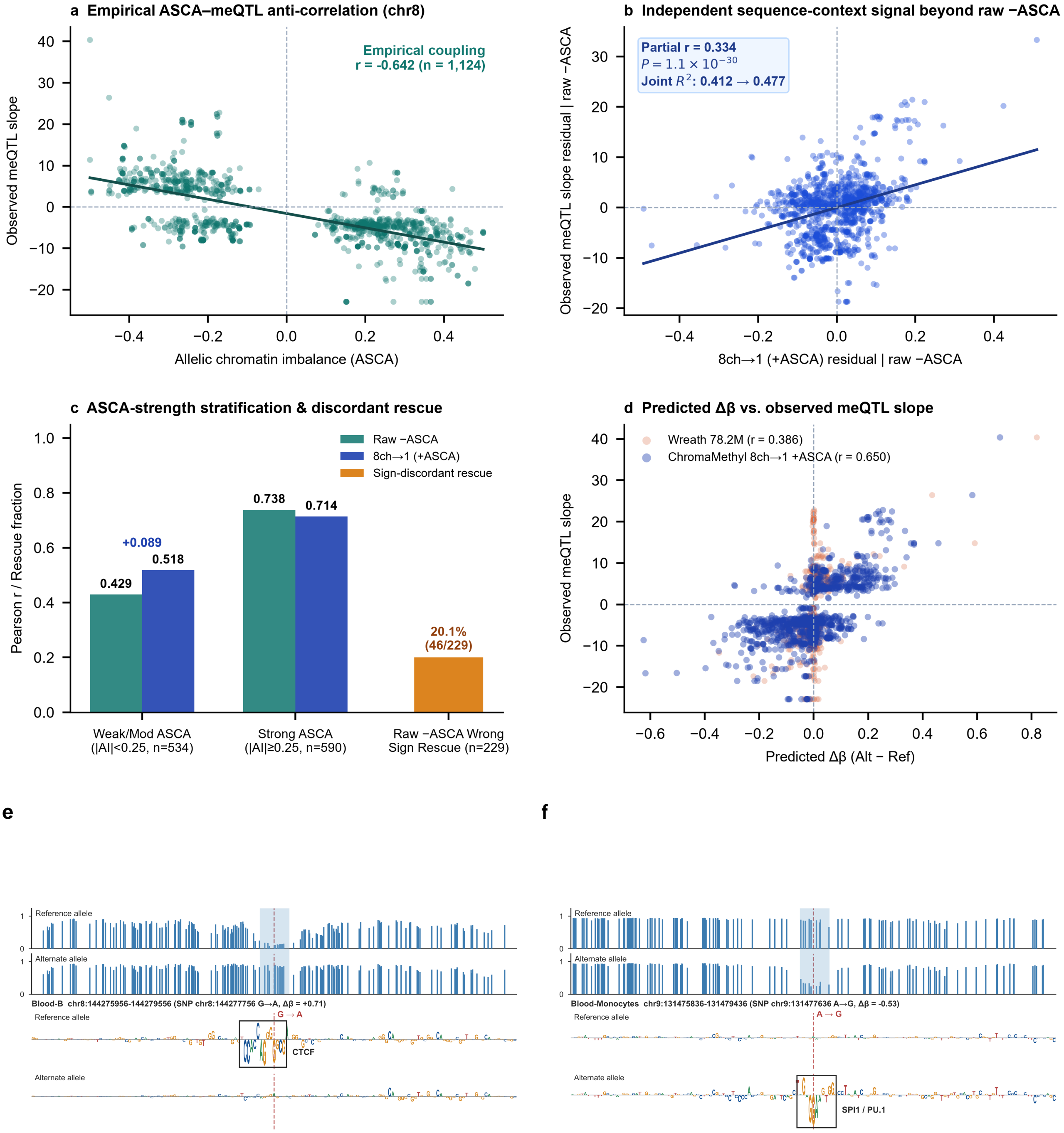


**Supplementary Fig. 3 | Held-out `chr8` ASCA–meQTL deep-dive, sequence-context added value and wide 151-bp TF variant attribution logos (complements Main Fig. 4).** **a**, Empirical ASCA allelic imbalance versus observed meQTL slope ($n = 1{,}124$ FDR $< 0.05$, $r = -0.642$). **b**, Partial-correlation residualized added value beyond raw $-$ASCA (partial $r = 0.334$, $P = 1.1 \times 10^{-30}$; joint $R^2 : 0.412 \to 0.477$). **c**, ASCA-strength stratification showing $+0.089$ Pearson $r$ gain on weak/moderate ASCA variants ($|\mathrm{AI}| < 0.25$, $n = 534$: 0.518 vs. 0.429) and 20.1% (46/229) sign-discordant rescue. **d**, Observed meQTL slope versus predicted $\Delta\beta$ (8ch$\to$1 +ASCA $r = 0.650$ vs. Wreath $r = 0.386$). **e–f**, Wide 151-bp Reference versus Alternate Integrated Gradients attribution logos for endogenous held-out `CTCF` (**e**) and `SPI1/PU.1` (**f**) variants (expanding the $\pm 24$ bp zooms in Main Fig. 4d–e).

### Supplementary Fig. 4

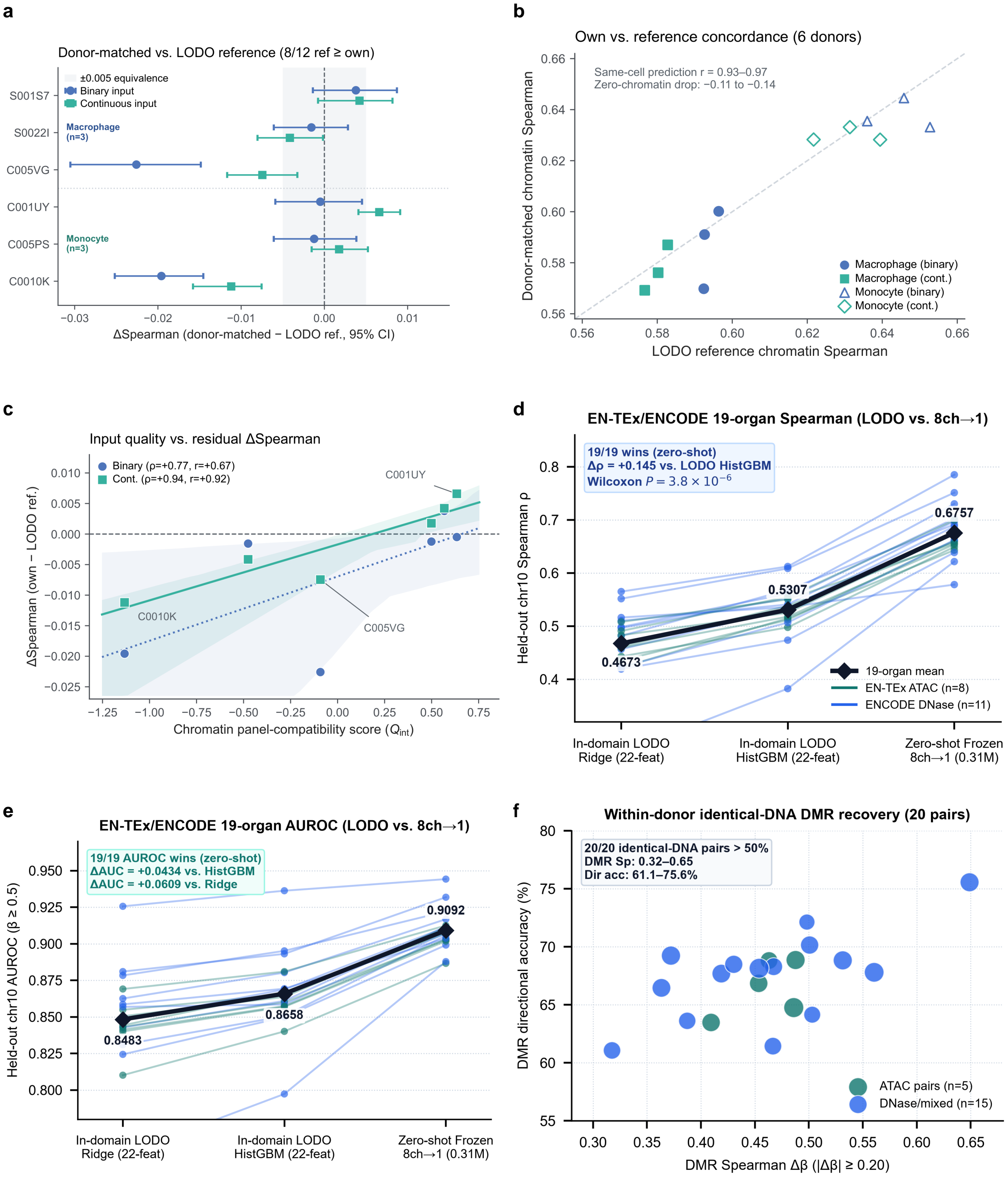


**Supplementary Fig. 4 | BLUEPRINT six-donor LODO quality sensitivity, EN-TEx/ENCODE 19-organ equal-input LODO benchmarks and 20-pair identical-DNA DMR recovery (complements Main Fig. 5a–d).** **a–b**, BLUEPRINT six-donor own versus LODO reference $\Delta$Spearman 95% CIs (**a**) and absolute Spearman scatter ($r = 0.93$–$0.97$, **b**). **c**, Label-free chromatin quality score ($Q_{\text{int}}$) versus per-donor $\Delta$Spearman ($\rho = +0.94$, 90% bootstrap CIs). **d–e**, Zero-shot frozen 0.31 M 8ch→1 ChromaMethyl versus in-domain 8-donor LODO equal-input 22-feature Ridge and HistGBM across all 19 EN-TEx ATAC-seq and ENCODE DNase-seq normal organs on held-out `chr10` in Spearman (**d**, $\Delta\rho = +0.145$, $P = 3.8 \times 10^{-6}$) and AUROC (**e**, 0.9092 vs. 0.8658/0.8483; 19/19 wins on both metrics). **f**, Within-donor identical-DNA cross-organ DMR recovery across all 20 pairs ($|\Delta\beta| \geq 0.20$; 20/20 > 50%, directional accuracy 61.1–75.6%).

### Supplementary Fig. 5

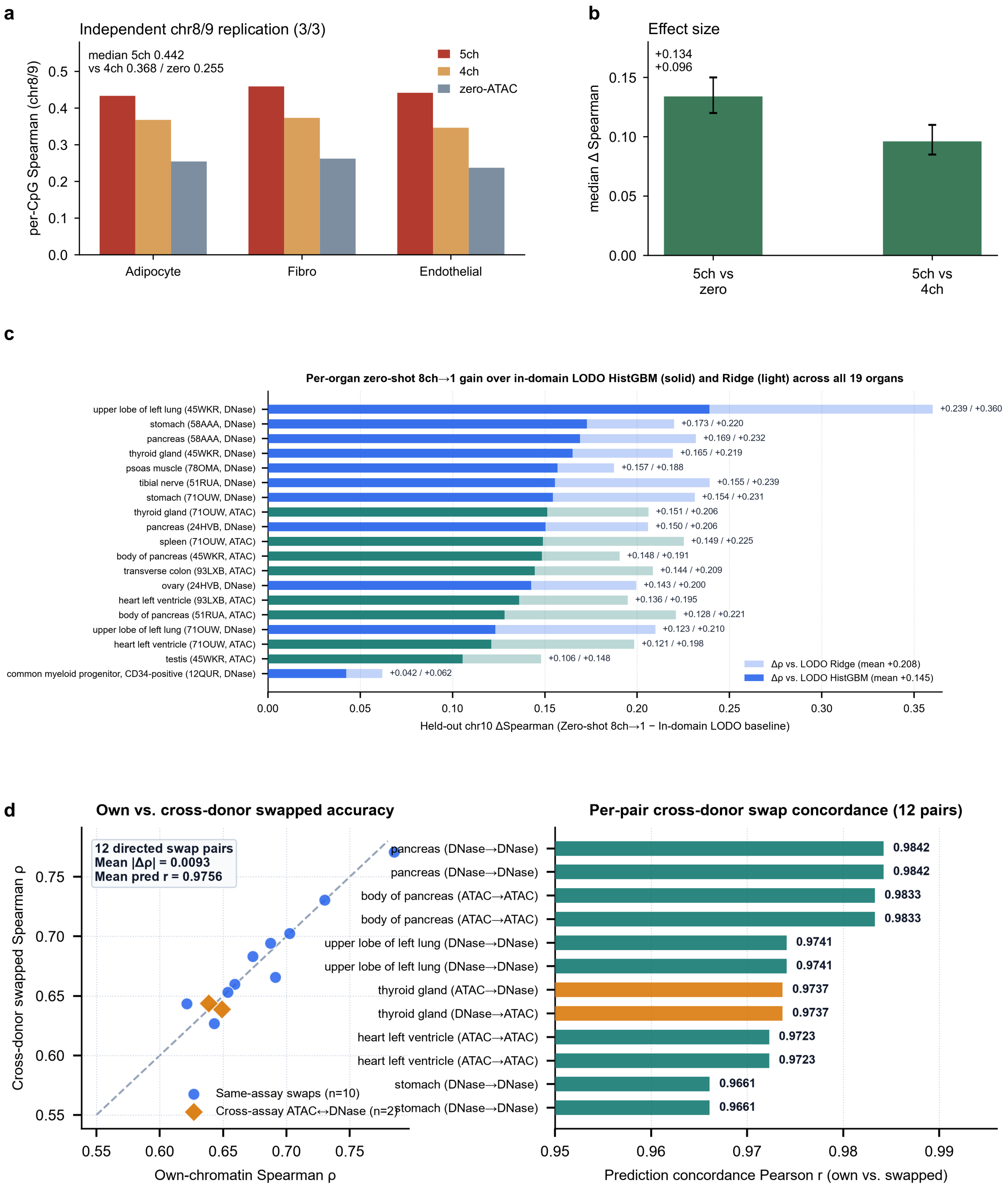


**Supplementary Fig. 5 | CATlas `chr8/9` matched-lineage replication, 19-organ per-sample LODO gain waterfall and 12-pair cross-donor swap concordance (complements Main Fig. 5a,c,e).** **a–b**, Replicated CATlas adult pseudobulk scATAC transfer on held-out `chr8/9` ($\sim$ 658,000 CpGs/track, 3/3 improved, **a**) and cross-condition effect-size summary against mismatched-truth and window-shuffled controls (**b**). **c**, Per-organ held-out `chr10` $\Delta$Spearman waterfall showing zero-shot frozen 8ch$\rightarrow$1 gains over in-domain LODO equal-input HistGBM (solid, mean +0.145) and Ridge (light, mean +0.208) across all 19 EN-TEx ATAC-seq and ENCODE DNase-seq normal organs (19/19 positive). **d**, Cross-donor same-organ chromatin swap stability across all 12 directed pairs (own vs. swapped Spearman $\rho$, mean $|\Delta\rho| = 0.0085$, and per-pair prediction Pearson $r = 0.968$–$0.985$, including cross-platform ATAC$\leftrightarrow$DNase thyroid swaps at $r = 0.974$).

### Supplementary Fig. 6

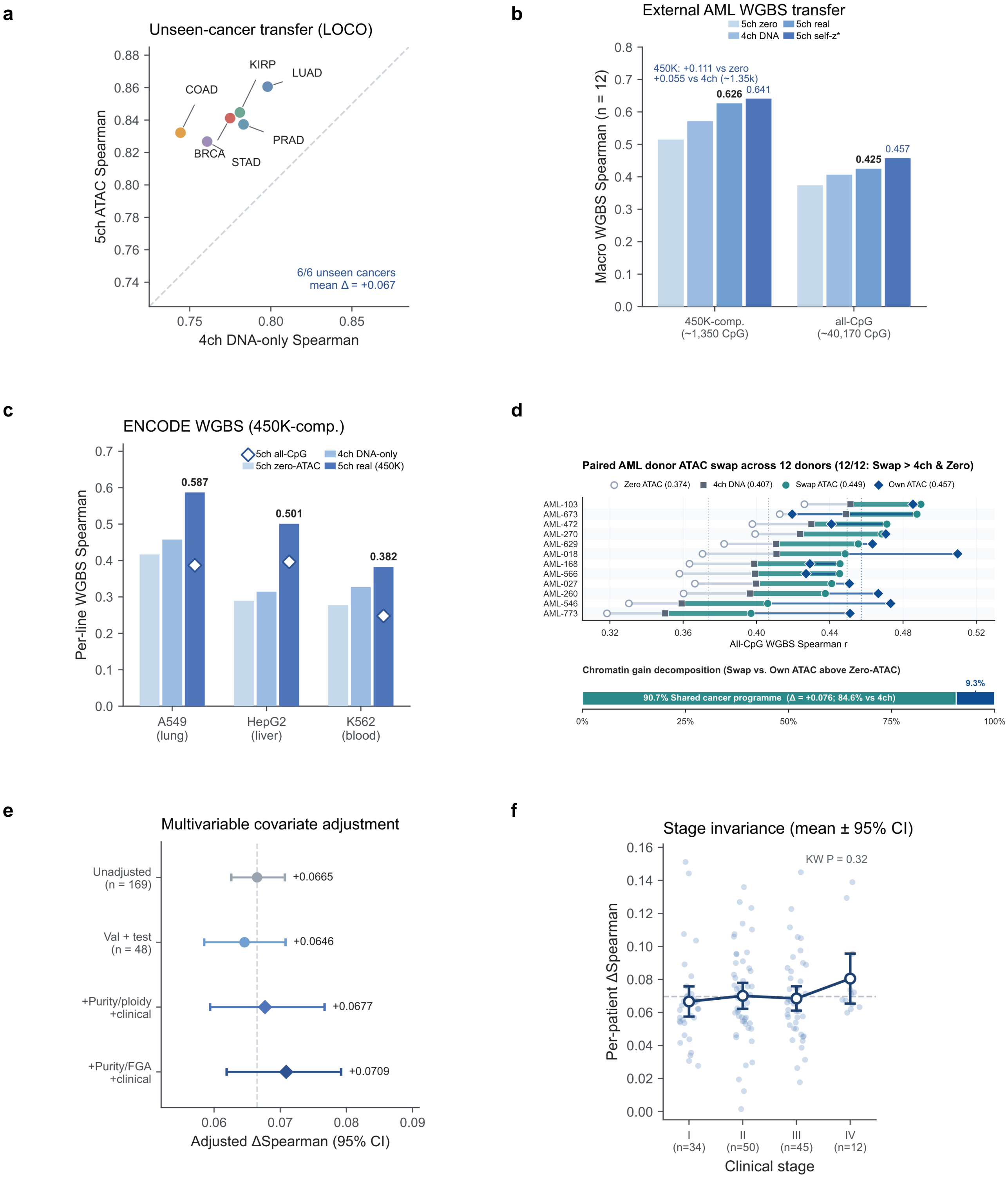



**Supplementary Fig. 6 | External WGBS sensitivity, AML donor-swap retention and TCGA multivariable clinical controls (complements Main Figs. 5g, 6c–h).** **a**, Leave-one-cancer-out (LOCO) $y = x$ diagonal scatter across six unseen cancers (6/6 improved, mean $\Delta = +0.067$). **b**, External primary AML (`GSE152136`, $n = 12$ WGBS) 450K-compatible ($0.5717 \rightarrow 0.6264$, `self-z` 0.6410) versus all-CpG sensitivity ($0.4066 \rightarrow 0.4248$). **c**, Zero-shot ENCODE A549 (0.587), HepG2 (0.501) and K562 (0.382) 450K-compatible bars with all-CpG sensitivity diamonds ($0.387, 0.396, 0.248$). **d**, External AML cross-donor ATAC-swap retention (90.7% gain retained under unrelated-donor swaps). **e**, Multivariable OLS covariate-adjusted $\Delta$Spearman (95% CI) adjusting for purity, ploidy, GISTIC FGA, stage, age and sex. **f**, Individual-patient $\Delta$Spearman across clinical stages I–IV confirming stage invariance (Kruskal–Wallis $P = 0.32$).

### Supplementary Fig. 7

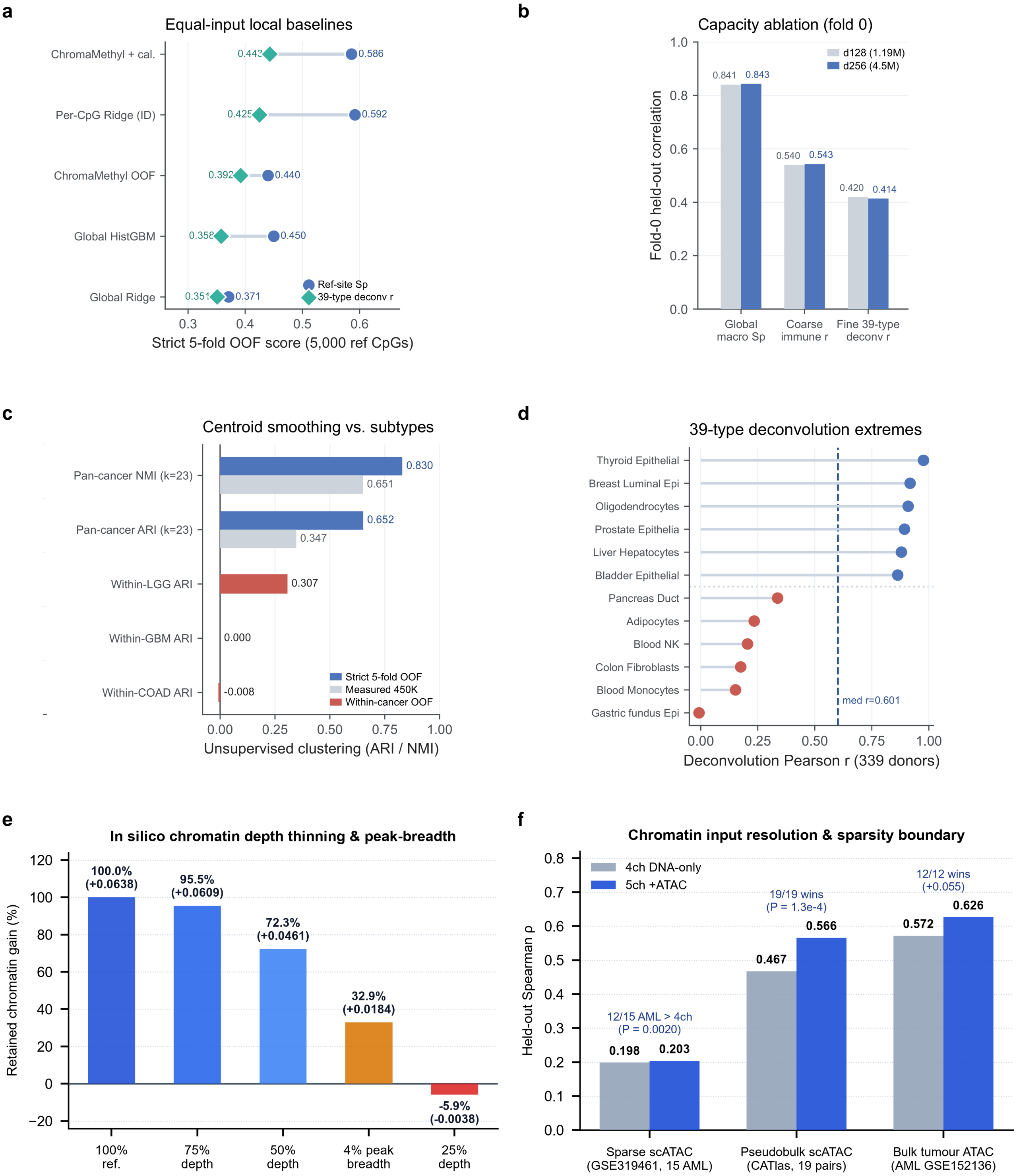


**Supplementary Fig. 7 | Strict 5-fold OOF equal-input baselines, Fold-0 capacity scaling, clustering, extreme deconvolution and chromatin depth/sparsity boundaries (complements Main Figs. 6–7).** **a**, Equal-input tabular baselines (Global Ridge, Global HistGBM, Per-CpG Ridge) versus strict 5-fold OOF across 5,000 deconvolution CpGs. **b**, Fold-0 capacity scaling ablation ($d_{\text{model}} = 128$ vs. 256, $\sim 4.5\,\text{M}$ parameters). **c**, Pan-cancer tissue clustering versus within-cancer subtype clustering (LGG, GBM, COAD; near-zero ARI in GBM/COAD). **d**, Top-6 high-fidelity versus bottom-6 regime-limited 39-type deconvolution Pearson correlations across 339 OOF tumours. **e**, *In silico* chromatin depth thinning ($100\%, 75\%, 50\%, 25\%$) and 4% peak-breadth matching (Supplementary Table 19). **f**, Chromatin resolution and sparsity boundary contrasting sparse scATAC (`GSE319461`, 15 AML: $12/15 > 4$ch, $P = 0.0020$) against pseudobulk CATlas (0.566) and bulk AML ATAC (0.626).

### Supplementary Fig. 8

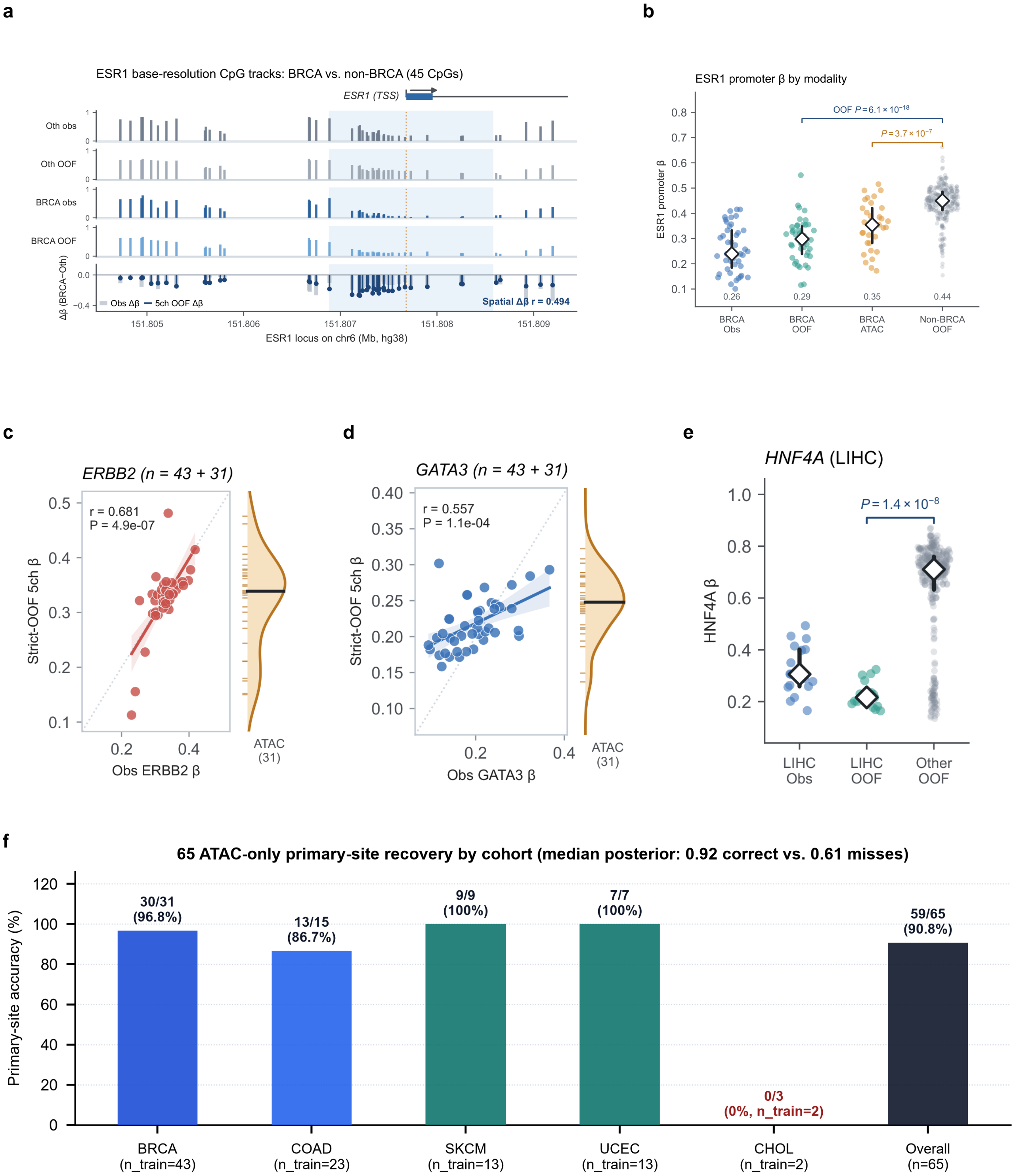



**Supplementary Fig. 8 | Expanded single-locus pan-cancer case studies (*ESR1*, *ERBB2*, *GATA3*, *HNF4A*) and 65 ATAC-only primary-site cohort breakdown (complements Main Fig. 7a–h).** **a–b**, Base-resolution stacked CpG stem tracks at *ESR1* (45 CpGs, spatial $\Delta\beta$ $r = 0.494$, **a**) and promoter $\beta$ sina-swarms across BRCA observed, OOF, ATAC-only ($n = 31$, $P = 3.7 \times 10^{-7}$) and non-BRCA OOF (**b**). **c–d**, Patient-level OOF regression and 31-donor ATAC-only KDE ridges at *ERBB2* ($r = 0.681$, **c**) and *GATA3* ($r = 0.557$, **d**). **e**, Cross-cancer *HNF4A* promoter $\beta$ sina-swarms in LIHC versus non-LIHC tumours ($P = 1.4 \times 10^{-8}$). **f**, Per-cohort primary-site classification accuracy across all 65 ATAC-only tumours ($59/65 = 90.8\%$; BRCA 30/31, COAD 13/15, SKCM 9/9, UCEC 7/7; all 3 CHOL misses reflecting its $n_{\text{train}} = 2$ training size).

### Supplementary Fig. 9

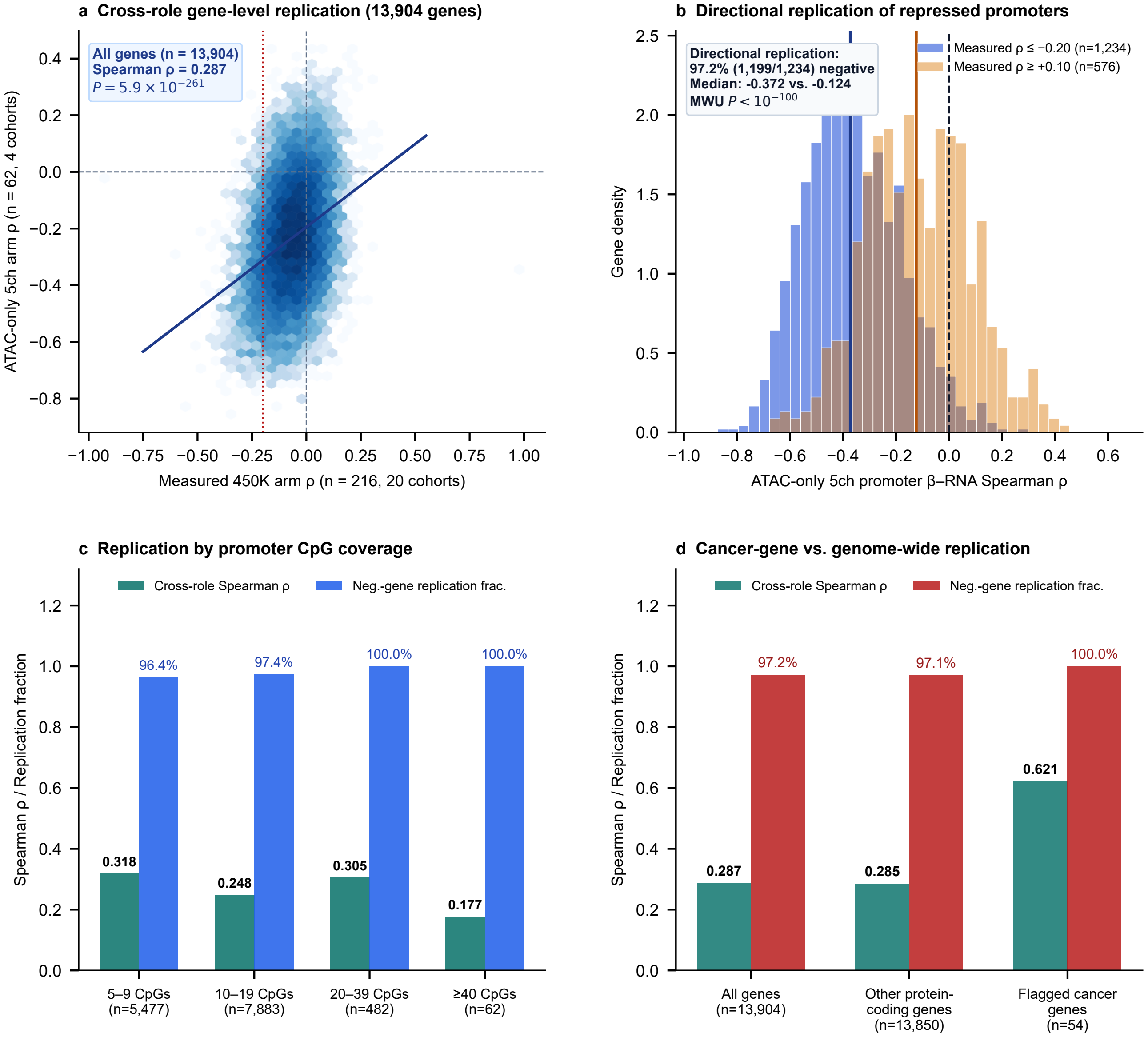


**Supplementary Fig. 9 | Cross-role 13,904-gene promoter $\beta$–RNA-seq directional replication across disjoint measured and ATAC-only cohorts (complements Main Fig. 7i–j).** **a**, Gene-level hexbin scatter comparing within-cohort mean-centered promoter methylation–expression Spearman correlations between the measured 450K arm ($n = 216$ donors, 20 non-BRCA cohorts) and the disjoint ATAC-only 5ch arm ($n = 62$ donors, BRCA/COAD/SKCM/UCEC) across all 13,904 protein-coding genes ($\geq 5$ promoter CpGs; $\rho = 0.287$, $P = 5.9 \times 10^{-261}$). **b**, Distribution of ATAC-only 5ch promoter $\beta$–RNA correlations for measured-negative genes ($\rho_{\text{meas}} \leq -0.20$, $n = 1{,}234$; 97.2% replicated negative, exact binomial $P = 1.8 \times 10^{-27}$) versus measured-positive genes ($\rho_{\text{meas}} \geq +0.10$). **c**, Cross-role correlation and negative-gene replication stratified by promoter CpG coverage (5–9, 10–19, 20–39 and $\geq 40$ CpGs). **d**, Replication concordance comparing flagged cancer genes against other protein-coding and genome-wide gene sets.

### Supplementary Fig. 10

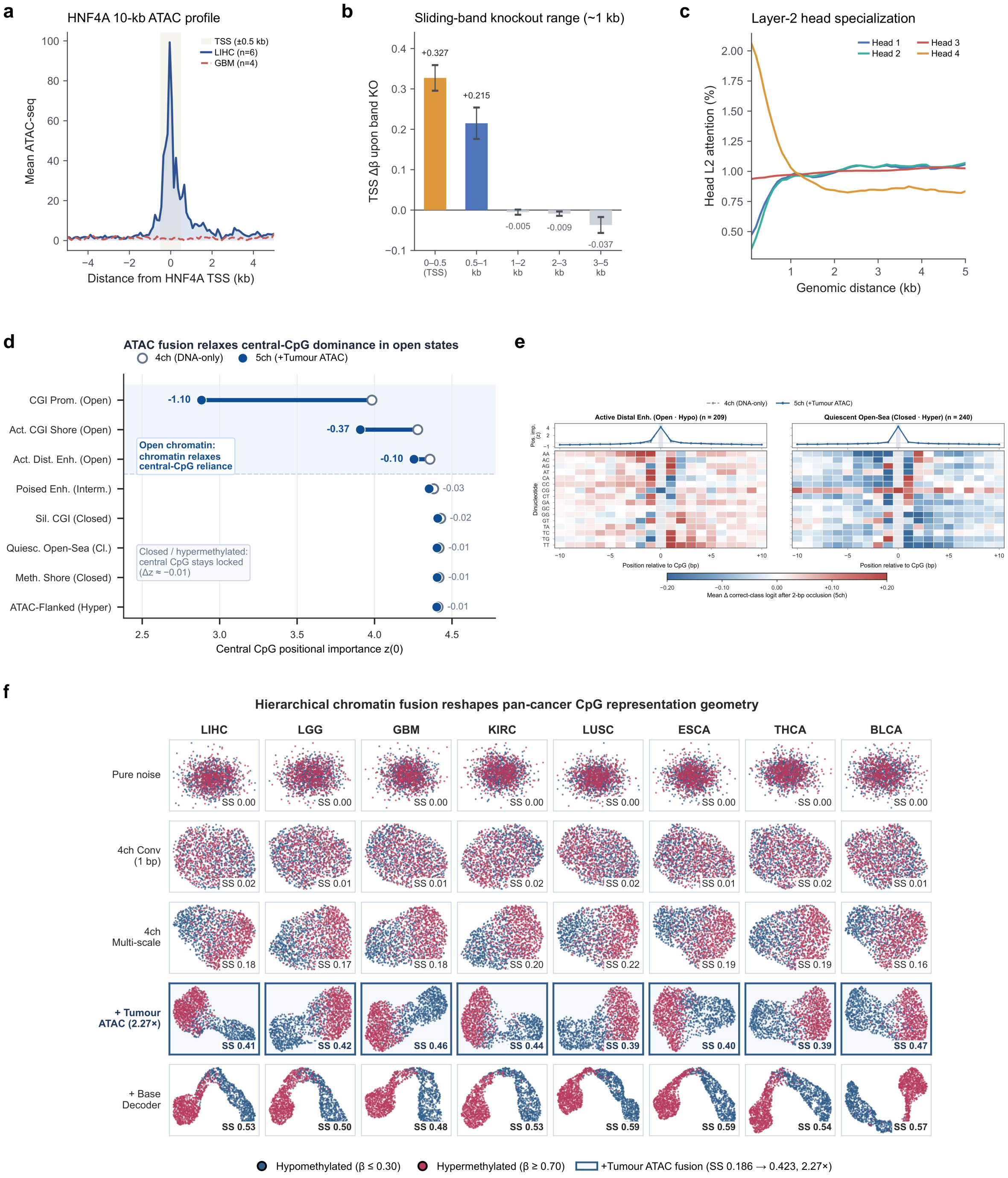



**Supplementary Fig. 10 | Frozen-checkpoint *HNF4A* sliding-band knockout, per-head L2 attention, 8-context central CpG $z(0)$ relaxation and complete 8-cancer 40-panel UMAP atlas (complements Main Fig. 8).** **a**, Real 10-kb ATAC-seq profile at *HNF4A* (`chr20:44.351-44.361 Mb`) in LIHC ($n = 6$) versus GBM ($n = 4$). **b**, Sliding-band ATAC knockout distance response isolating a sharp $\sim 1$ kb effective chromatin coupling radius (+0.327 at 0–0.5 kb TSS, +0.215 at 0.5–1 kb flank). **c**, Per-head `RegionTransformer` Layer-2 attention distance specialization across Heads 1–4. **d**, ATAC-driven central CpG $z(0)$ relaxation across all eight genomic/chromatin contexts (4ch DNA-only vs. 5ch +Tumour ATAC). **e**, Zoomed 2-bp dinucleotide occlusion polarity-reversal contrast between Open Active Distal Enhancers and Closed Quiescent Open-Sea domains. **f**, Complete 40-panel hierarchical UMAP atlas across all eight TCGA cancers (LIHC, LGG, GBM, KIRC, LUSC, ESCA, THCA, BLCA) and all five stages from Pure noise (0.000) through Base Decoder (0.541), expanding the 4-cancer × 4-stage summary in Main Fig. 8a.

### Supplementary Tables 1–4 (Core Study Benchmarks)

**Supplementary Table 1** Primary study cohorts, epigenomic assay modalities and evaluation contracts across all three validation tiers.

| Cohort / Dataset | Sample size | Assay modalities | Role & split contract |
|---|---|---|---|
| Normal reference panel (GSE186458) | 39 primary cell types (28,352 win) | WGBS + 4 chromatin marks | Train & 4 chromosome holdouts (160ch vs. M0, Wreath, Melody) |
| Zero-shot unseen cell types | 11 unseen tracks (5 tissue groups) | WGBS + 4 chromatin marks | Frozen 8ch→1 transfer (no cell embeddings) |
| EN-TEx / ENCODE normal organs | 19 samples (13 organs/prog.) | WGBS + ATAC/DNase + 3 histones | Frozen 8ch→1 zero-shot, within-donor DMR & donor swap |
| Primary BLUEPRINT myeloid (EGAD00001005199) | 6 myeloid donors | WGBS + 4 chromatin marks | Cross-donor LODO & input quality $Q_{\mathrm{int}}$ ($n = 25$ total normal) |
| GTEx WholeBlood meQTLs | 1,331 distance-stratified pairs | Static reference chromatin | Proximal ($\leq 100$ bp) vs. distal ($> 1$ kb) buffering boundary |
| Held-out `chr8` ASCA–meQTLs (Zenodo 19630321) | 1,124 FDR $< 0.05$ pairs (GRCh38) | Allele-specific ATAC + meQTL | Static vs. +ASCA chromatin conditioning vs. Wreath (78.2 M) |
| TCGA pan-cancer measured (23 cancers) | 339 primary tumours | 450K array + bulk ATAC-seq | Strict 5-fold OOF (`in_sample = false`) & 6-cancer LOCO |
| TCGA pan-cancer ATAC-only (5 cancers) | 65 primary tumours (62 paired RNA) | Bulk ATAC-seq (+ RNA-seq) | 5-fold ensemble completion (`predicted_only = true`) |
| External primary AML (GSE152136) | 12 primary AML donors | Bulk ATAC-seq + WGBS | Frozen cross-platform WGBS & donor ATAC swap (90.7%) |
| CATlas adult ATAC (GSE184462) | 111 adult tracks (19+3 pairs) | Pseudobulk scATAC vs. 39-track | Internal matched transfer (external ATAC, reference truth) |
| External blood EPIC (GSE166844) | 28 donors (60,018 `chr8/9` CpGs) | EPIC array (265 blocks) | Frozen external cross-platform EPIC validation |
| External ENCODE cancer cell lines | 3 lines (A549, HepG2, K562) | Bulk ATAC-seq + WGBS | Frozen cross-platform WGBS generalization |

**Supplementary Table 2** Normal-panel benchmark comparing ChromaMethyl M3 (1.54 M) against matched DNA-only M0, Wreath (NG 2026, 78.16 M) and Melody (NC, 40.3 M) across held-out `chr8/9` (38 matched tracks), `chr10` (38 tracks, variable-CpG contrast) and leak-free `chr5 clean` (all 39 tracks; only Bone marrow erythrocyte progenitors `GSM5652274` is absent from Wreath's 296 targets).

| | | `chr8/9` (38 matched tracks) | | | `chr10` (38 matched tracks) | | | | 39-track `chr5 clean` | |
|---|---|---|---|---|---|---|---|---|---|---|
| Model | Params (M) | Sp | AUC | MAE | Sp | AUC | MAE | Contrast $r$ | Sp | AUC |
| **ChromaMethyl M3 (4 marks)** | **1.54** | **0.7615** | **0.9433** | **0.1394** | **0.7094** | **0.9315** | 0.1452 | **0.5799** | **0.7701** | **0.9453** |
| ChromaMethyl +H3K27ac (1 mark) | 1.54 | — | — | — | 0.6984 | 0.9261 | 0.1537 | 0.5591 | — | — |
| ChromaMethyl +ATAC (1 mark) | 1.54 | — | — | — | 0.6934 | 0.9225 | 0.1559 | 0.5455 | — | — |
| Melody-MT-39 released (1M, DNA-only) | 40.30 | 0.7239 | 0.9221 | 0.1496 | — | — | — | — | — | — |
| Melody 300k fair retrain (DNA-only) | 40.30 | 0.6954 | 0.9037 | 0.1784 | — | — | — | — | 0.7127 | 0.9103 |
| Wreath (NG 2026, DNA-only) | 78.16 | 0.7028 | 0.9119 | 0.1410 | 0.6652 | 0.9048 | **0.1364** | 0.5193 | — | — |
| ChromaMethyl M0 (DNA-only control) | 1.54 | 0.6968 | 0.9065 | 0.1760 | 0.6705 | 0.9073 | 0.1666 | 0.5010 | 0.7173 | 0.9134 |
| *Full-`chr10` 20-track equal-input local chromatin control (1,355,721 CpGs $\times$ 20 tracks = 27.1 M observations, `chr7`-fitted):* | | | | | | | | | | |
| M0 (1.54 M DNA-only) | 1.54 | — | — | — | 0.6323 | 0.8935 | 0.1521 | — | — | — |
| M0 + 13-feat. local chromatin Ridge (4 marks) | 1.54 | — | — | — | 0.6348 | 0.8973 | **0.1274** | — | — | — |
| **ChromaMethyl M3 (10-kb end-to-end, 4 marks)** | **1.54** | — | — | — | **0.6796** | **0.9165** | 0.1307 | — | — | — |

**Supplementary Table 3** Cross-cohort, zero-shot normal-organ, pan-cancer OOF and independent external validation summary.

| Evaluation Regime | Scope | DNA-only / Zero | ChromaMethyl | $\Delta$Sp | MAE / Note |
|---|---|---|---|---|---|
| Zero-shot unseen cell types (8ch→1) | 11 unseen tracks | 0.6102 | **0.6529** | +0.0427 (11/11) | 0.1883 |
| EN-TEx / ENCODE normal organs (8ch→1) | 19 samples (`chr10`) | 0.5612 (ATAC) | **0.6618** (ATAC) | +0.1015 (19/19) | Identical-DNA DMRs |
| CATlas ATAC matched transfer (`chr10`) | 19 pairs, 107,139 CpGs | 0.4673 | **0.5660** | +0.0961 (19/19) | 0.1795 (internal truth) |
| TCGA 23-cancer held-out | 54 test tumours | 0.7848 | **0.8432** | +0.0584 (23/23) | 0.1337 |
| TCGA strict 5-fold OOF | 339 tumours | — | **0.8384** | — | 0.1361 (65 ATAC-only) |
| TCGA unseen cancers (LOCO) | 6/6 held-out cancers | 0.7736 | **0.8405** | +0.0669 (6/6) | 0.1332 |
| External blood EPIC (GSE166844) | 28 donors, 60,018 CpGs | 0.3473 | **0.4557** | +0.1083 | Cross-platform EPIC |
| External primary AML (GSE152136, 450K-comp.) | 12 AML donors | 0.5717 | **0.6264** | +0.0547 | self-z 0.6410; cal MAE 0.1903 |
| External ENCODE cell lines | A549 / HepG2 / K562 | 0.3660 | **0.4900** | +0.1240 (3/3) | Cross-platform WGBS |

**Supplementary Table 4** Held-out `chr8` enhancer ASCA–meQTL benchmark ($n = 1{,}124$ FDR $< 0.05$ pairs, Zenodo 19630321 lifted to GRCh38, 98.0% allele-verified).

| Model / Conditioning Regime | Pearson $r$ | Spearman $\rho$ | Direction Acc. (%) | Params (M) |
|---|---|---|---|---|
| ChromaMethyl M3 (static ref. chromatin) | 0.126 | 0.137 | 56.3 | 1.54 |
| ChromaMethyl 8ch→1 (static ref. chromatin) | 0.320 | 0.248 | 63.3 | 0.31 |
| Wreath (NG 2026, DNA-only) | 0.386 | 0.353 | 64.3 | 78.16 |
| Raw −ASCA direct baseline (empirical AI) | 0.642 | 0.644 | 79.6 | — |
| ChromaMethyl M3 (+ASCA chromatin; partial $r = 0.172$) | 0.610 | **0.619** | **77.5** | 1.54 |
| **ChromaMethyl 8ch→1 (+ASCA; partial $r = 0.334$, $P = 1.1 \times 10^{-30}$)** | **0.650** | 0.614 | 77.1 | **0.31** |
| *Weak/moderate ASCA subset ($\lvert\mathrm{AI}\rvert < 0.25$, $n = 534$):* Raw −ASCA | 0.429 | 0.330 | 71.2 | — |
| *Weak/moderate ASCA subset ($\lvert\mathrm{AI}\rvert < 0.25$, $n = 534$):* **8ch→1 (+ASCA)** | **0.518** | **0.364** | 70.6 | **0.31** |

### Supplementary Tables 5–9 (Per-Track Wreath, Normal Organs & 4-TF Structural Inventory)

**Supplementary Table 5** Full 38-track per-cell-type held-out `chr8/9` benchmark comparing ChromaMethyl M3 (1.54 M) against Wreath (NG 2026, 78.16 M), Melody-MT-39 (1M, 40.3 M) and matched DNA-only M0 (1.54 M) on identical GRCh38 CpG masks (38/38 wins; excludes Bone marrow erythrocyte progenitors `GSM5652274`, absent from Wreath's 296 targets).

| # | Primary human cell type | M3 Sp | Wreath Sp | Melody Sp | M0 Sp | $\Delta$Sp (vs. Wr) | M3 AUC | Wreath AUC | M3 MAE | Wreath MAE |
|---|---|---|---|---|---|---|---|---|---|---|
| 1 | Adipocytes | **0.8298** | 0.7742 | 0.7930 | 0.7749 | +0.0556 | 0.9499 | 0.9267 | 0.1160 | 0.1231 |
| 2 | Prostate Epithelial | **0.8233** | 0.7676 | 0.7843 | 0.7557 | +0.0557 | 0.9552 | 0.9256 | 0.1230 | 0.1346 |
| 3 | Colon Fibroblasts | **0.8221** | 0.7697 | 0.7827 | 0.7685 | +0.0524 | 0.9471 | 0.9224 | 0.1106 | 0.1225 |
| 4 | Lung Alveolar Epithelial | **0.8169** | 0.7633 | 0.7872 | 0.7528 | +0.0536 | 0.9440 | 0.9156 | 0.1370 | 0.1430 |
| 5 | Lung Bronchus Epithelial | **0.8136** | 0.7704 | 0.7853 | 0.7559 | +0.0432 | 0.9438 | 0.9190 | 0.1458 | 0.1448 |
| 6 | Tonsil Palatine Epithelial | **0.8114** | 0.7592 | 0.7863 | 0.7437 | +0.0522 | 0.9362 | 0.9081 | 0.1514 | 0.1509 |
| 7 | Skeletal Muscle | **0.8059** | 0.7479 | 0.7597 | 0.7415 | +0.0580 | 0.9362 | 0.9072 | 0.1256 | 0.1300 |
| 8 | Aorta Smooth Muscle | **0.8044** | 0.7194 | 0.7527 | 0.7308 | +0.0850 | 0.9344 | 0.8992 | 0.1313 | 0.1480 |
| 9 | Bone Osteoblasts | **0.8040** | 0.7260 | 0.7590 | 0.7329 | +0.0779 | 0.9341 | 0.8994 | 0.1405 | 0.1538 |
| 10 | Gastric fundus Epithelial | **0.8030** | 0.7365 | 0.7568 | 0.7252 | +0.0665 | 0.9513 | 0.9110 | 0.1444 | 0.1467 |
| 11 | Bladder Epithelial | **0.7950** | 0.7311 | 0.7572 | 0.7218 | +0.0639 | 0.9403 | 0.9053 | 0.1493 | 0.1543 |
| 12 | Dermal Fibroblasts | **0.7910** | 0.7263 | 0.7516 | 0.7307 | +0.0647 | 0.9406 | 0.9164 | 0.1287 | 0.1318 |
| 13 | Gallbladder Epithelial | **0.7908** | 0.7157 | 0.7461 | 0.7140 | +0.0751 | 0.9449 | 0.8980 | 0.1586 | 0.1668 |
| 14 | Epidermal Keratinocytes | **0.7830** | 0.7359 | 0.7593 | 0.7199 | +0.0471 | 0.9426 | 0.9109 | 0.1446 | 0.1439 |
| 15 | Heart Fibroblasts | **0.7785** | 0.6885 | 0.7140 | 0.6950 | +0.0900 | 0.9249 | 0.8877 | 0.1524 | 0.1655 |
| 16 | Breast Luminal Epithelial | **0.7779** | 0.7250 | 0.7493 | 0.7134 | +0.0529 | 0.9503 | 0.9203 | 0.1360 | 0.1359 |
| 17 | Pancreas Acinar | **0.7725** | 0.6741 | 0.7049 | 0.6789 | +0.0983 | 0.9387 | 0.8884 | 0.1527 | 0.1686 |
| 18 | Cortex Neuron | **0.7683** | 0.7046 | 0.7369 | 0.7230 | +0.0637 | 0.9560 | 0.9329 | 0.1042 | 0.1117 |
| 19 | Fallopian Epithelial | **0.7681** | 0.7186 | 0.7434 | 0.7127 | +0.0494 | 0.9444 | 0.9156 | 0.1508 | 0.1449 |
| 20 | Small int Epithelial | **0.7653** | 0.7049 | 0.7326 | 0.6920 | +0.0604 | 0.9396 | 0.9022 | 0.1595 | 0.1544 |
| 21 | Aorta Endothel | **0.7638** | 0.7050 | 0.7202 | 0.7060 | +0.0588 | 0.9424 | 0.9132 | 0.1429 | 0.1401 |
| 22 | Ovary Epithelial | **0.7511** | 0.6889 | 0.7167 | 0.6838 | +0.0621 | 0.9385 | 0.9044 | 0.1651 | 0.1647 |
| 23 | Blood T CD3 | **0.7480** | 0.6697 | 0.6782 | 0.6551 | +0.0783 | 0.9583 | 0.9084 | 0.1132 | 0.1250 |
| 24 | Colon Right Epithelial | **0.7437** | 0.7096 | 0.7311 | 0.6882 | +0.0341 | 0.9249 | 0.9037 | 0.1711 | 0.1540 |
| 25 | Kidney Tubular Endothel | **0.7405** | 0.6950 | 0.7072 | 0.6898 | +0.0456 | 0.9472 | 0.9210 | 0.1357 | 0.1310 |
| 26 | Breast Basal Epithelial | **0.7392** | 0.6967 | 0.7122 | 0.6834 | +0.0425 | 0.9441 | 0.9185 | 0.1543 | 0.1436 |
| 27 | Pancreas Duct | **0.7330** | 0.6733 | 0.6863 | 0.6639 | +0.0596 | 0.9489 | 0.9138 | 0.1346 | 0.1401 |
| 28 | Blood B | **0.7234** | 0.6654 | 0.6670 | 0.6396 | +0.0580 | 0.9557 | 0.9160 | 0.1250 | 0.1281 |
| 29 | Thyroid Epithelial | **0.7206** | 0.6606 | 0.6888 | 0.6537 | +0.0600 | 0.9469 | 0.9143 | 0.1299 | 0.1346 |
| 30 | Oligodendrocytes | **0.7195** | 0.6853 | 0.6999 | 0.6761 | +0.0342 | 0.9428 | 0.9272 | 0.1319 | 0.1222 |
| 31 | Liver Hepatocytes | **0.7191** | 0.6509 | 0.6874 | 0.6549 | +0.0681 | 0.9470 | 0.9091 | 0.1396 | 0.1410 |
| 32 | Blood NK | **0.7185** | 0.6491 | 0.6619 | 0.6369 | +0.0694 | 0.9612 | 0.9152 | 0.1129 | 0.1231 |
| 33 | Blood Granulocytes | **0.7171** | 0.6712 | 0.6807 | 0.6515 | +0.0459 | 0.9572 | 0.9270 | 0.1277 | 0.1253 |
| 34 | Pancreas Delta | **0.7084** | 0.6652 | 0.6897 | 0.6640 | +0.0432 | 0.9358 | 0.9134 | 0.1451 | 0.1373 |
| 35 | Pancreas Alpha | **0.7059** | 0.6576 | 0.6857 | 0.6618 | +0.0483 | 0.9389 | 0.9155 | 0.1419 | 0.1313 |
| 36 | Blood Monocytes | **0.6998** | 0.6493 | 0.6561 | 0.6310 | +0.0505 | 0.9603 | 0.9303 | 0.1251 | 0.1244 |
| 37 | Pancreas Beta | **0.6962** | 0.6533 | 0.6742 | 0.6545 | +0.0429 | 0.9344 | 0.9098 | 0.1452 | 0.1359 |
| 38 | Heart Cardiomyocyte | **0.6636** | 0.6013 | 0.6235 | 0.6000 | +0.0623 | 0.9058 | 0.8810 | 0.1940 | 0.1820 |
| | **Macro Mean (38/38 wins)** | **0.7615** | 0.7028 | 0.7239 | 0.6968 | **+0.0587** | **0.9433** | 0.9119 | **0.1394** | 0.1410 |

**Supplementary Table 6** Full 38-track per-cell-type held-out `chr10` benchmark comparing ChromaMethyl M3 (1.54 M) against Wreath (NG 2026, 78.16 M) and matched DNA-only M0 (1.54 M) on identical `chr10` CpG masks (38/38 wins even though `chr10` lies in Wreath's training split; excludes `GSM5652274`, absent from Wreath's 296 targets).

| # | Primary human cell type | M3 Sp | Wreath Sp | M0 Sp | $\Delta$Sp (vs. Wr) | M3 AUC | Wreath AUC | M3 MAE | Wreath MAE |
|---|---|---|---|---|---|---|---|---|---|
| 1 | Adipocytes | **0.7918** | 0.7434 | 0.7491 | +0.0484 | 0.9418 | 0.9175 | 0.1220 | 0.1240 |
| 2 | Colon Fibroblasts | **0.7849** | 0.7440 | 0.7436 | +0.0409 | 0.9399 | 0.9140 | 0.1153 | 0.1212 |
| 3 | Lung Alveolar Epithelial | **0.7767** | 0.7272 | 0.7391 | +0.0495 | 0.9346 | 0.9078 | 0.1426 | 0.1405 |
| 4 | Prostate Epithelial | **0.7762** | 0.7277 | 0.7313 | +0.0484 | 0.9431 | 0.9169 | 0.1284 | 0.1291 |
| 5 | Tonsil Palatine Epithelial | **0.7752** | 0.7341 | 0.7334 | +0.0411 | 0.9290 | 0.9064 | 0.1531 | 0.1436 |
| 6 | Lung Bronchus Epithelial | **0.7689** | 0.7322 | 0.7345 | +0.0366 | 0.9392 | 0.9170 | 0.1473 | 0.1383 |
| 7 | Skeletal Muscle | **0.7645** | 0.7210 | 0.7141 | +0.0435 | 0.9197 | 0.8991 | 0.1338 | 0.1290 |
| 8 | Bone Osteoblasts | **0.7627** | 0.7018 | 0.7169 | +0.0609 | 0.9207 | 0.8932 | 0.1550 | 0.1573 |
| 9 | Aorta Smooth Muscle | **0.7625** | 0.6834 | 0.7081 | +0.0791 | 0.9218 | 0.8875 | 0.1442 | 0.1557 |
| 10 | Gastric fundus Epithelial | **0.7572** | 0.7064 | 0.7147 | +0.0508 | 0.9364 | 0.9069 | 0.1459 | 0.1407 |
| 11 | Dermal Fibroblasts | **0.7482** | 0.6883 | 0.6979 | +0.0599 | 0.9296 | 0.9009 | 0.1372 | 0.1354 |
| 12 | Heart Fibroblasts | **0.7461** | 0.6630 | 0.6833 | +0.0831 | 0.9126 | 0.8737 | 0.1631 | 0.1717 |
| 13 | Bladder Epithelial | **0.7411** | 0.6833 | 0.6987 | +0.0578 | 0.9245 | 0.8918 | 0.1562 | 0.1536 |
| 14 | Epidermal Keratinocytes | **0.7333** | 0.6985 | 0.6936 | +0.0349 | 0.9312 | 0.9043 | 0.1471 | 0.1374 |
| 15 | Gallbladder Epithelial | **0.7285** | 0.6670 | 0.6843 | +0.0615 | 0.9353 | 0.8975 | 0.1586 | 0.1556 |
| 16 | Breast Luminal Epithelial | **0.7281** | 0.6859 | 0.6853 | +0.0422 | 0.9423 | 0.9152 | 0.1374 | 0.1305 |
| 17 | Aorta Endothel | **0.7235** | 0.6760 | 0.6831 | +0.0475 | 0.9295 | 0.9053 | 0.1490 | 0.1404 |
| 18 | Cortex Neuron | **0.7182** | 0.6489 | 0.6781 | +0.0693 | 0.9434 | 0.9191 | 0.1085 | 0.1080 |
| 19 | Fallopian Epithelial | **0.7126** | 0.6739 | 0.6821 | +0.0386 | 0.9347 | 0.9112 | 0.1544 | 0.1368 |
| 20 | Pancreas Acinar | **0.7078** | 0.6437 | 0.6624 | +0.0641 | 0.9116 | 0.8752 | 0.1675 | 0.1681 |
| 21 | Small int Epithelial | **0.6957** | 0.6525 | 0.6570 | +0.0432 | 0.9272 | 0.8963 | 0.1630 | 0.1441 |
| 22 | Ovary Epithelial | **0.6943** | 0.6406 | 0.6555 | +0.0537 | 0.9278 | 0.8984 | 0.1687 | 0.1596 |
| 23 | Kidney Tubular Endothel | **0.6877** | 0.6527 | 0.6522 | +0.0349 | 0.9318 | 0.9150 | 0.1448 | 0.1263 |
| 24 | Colon Right Epithelial | **0.6852** | 0.6596 | 0.6503 | +0.0257 | 0.9192 | 0.8970 | 0.1678 | 0.1414 |
| 25 | Breast Basal Epithelial | **0.6814** | 0.6488 | 0.6450 | +0.0326 | 0.9376 | 0.9163 | 0.1532 | 0.1319 |
| 26 | Blood T CD3 | **0.6761** | 0.6529 | 0.6416 | +0.0233 | 0.9359 | 0.9054 | 0.1244 | 0.1169 |
| 27 | Pancreas Duct | **0.6649** | 0.6197 | 0.6295 | +0.0452 | 0.9365 | 0.9060 | 0.1438 | 0.1371 |
| 28 | Thyroid Epithelial | **0.6636** | 0.6188 | 0.6213 | +0.0448 | 0.9311 | 0.9009 | 0.1420 | 0.1318 |
| 29 | Blood Granulocytes | **0.6614** | 0.6353 | 0.6259 | +0.0260 | 0.9456 | 0.9229 | 0.1313 | 0.1153 |
| 30 | Oligodendrocytes | **0.6599** | 0.6336 | 0.6253 | +0.0263 | 0.9266 | 0.9123 | 0.1430 | 0.1200 |
| 31 | Blood B | **0.6583** | 0.6449 | 0.6249 | +0.0134 | 0.9348 | 0.9076 | 0.1338 | 0.1217 |
| 32 | Pancreas Delta | **0.6558** | 0.6254 | 0.6395 | +0.0304 | 0.9314 | 0.9129 | 0.1471 | 0.1273 |
| 33 | Liver Hepatocytes | **0.6547** | 0.6100 | 0.6299 | +0.0447 | 0.9333 | 0.9041 | 0.1410 | 0.1332 |
| 34 | Pancreas Alpha | **0.6521** | 0.6142 | 0.6347 | +0.0379 | 0.9278 | 0.9083 | 0.1449 | 0.1265 |
| 35 | Blood NK | **0.6488** | 0.6203 | 0.6107 | +0.0285 | 0.9417 | 0.9082 | 0.1235 | 0.1149 |
| 36 | Pancreas Beta | **0.6378** | 0.6050 | 0.6161 | +0.0328 | 0.9262 | 0.9028 | 0.1511 | 0.1276 |
| 37 | Heart Cardiomyocyte | **0.6373** | 0.5846 | 0.5857 | +0.0527 | 0.9125 | 0.8808 | 0.1956 | 0.1767 |
| 38 | Blood Monocytes | **0.6350** | 0.6105 | 0.6015 | +0.0245 | 0.9476 | 0.9260 | 0.1307 | 0.1157 |
| | **Macro Mean (38/38 wins)** | **0.7094** | 0.6652 | 0.6705 | **+0.0442** | **0.9315** | 0.9048 | 0.1452 | 0.1364 |

**Supplementary Table 7** Zero-shot held-out `chr10` performance across all 19 EN-TEx ATAC-seq (8) and ENCODE DNase-seq (11) five-modality normal human organs using frozen cell-type-agnostic 8ch→1 ChromaMethyl (0.31 M) benchmarked against in-domain 8-donor leave-one-donor-out (LODO) equal-input 22-feature Ridge and HistGBM (19/19 wins over both equal-input baselines, paired Wilcoxon $P = 3.8 \times 10^{-6}$; $n = 25$ total normal donors including 6 BLUEPRINT donors).

| # | Donor ID | Tissue / Organ | Assay | Zero $\rho$ | LODO Ridge | LODO HistGBM | CM 8ch→1 | $\Delta$ vs. HGB | CM AUC | CM MAE |
|---|---|---|---|---|---|---|---|---|---|---|
| 1 | `ENCDO058AAA` | stomach | DNase | 0.6703 | 0.5649 | 0.6122 | **0.7849** | +0.1727 | 0.9318 | 0.1803 |
| 2 | `ENCDO424HVB` | ovary | DNase | 0.6296 | 0.5516 | 0.6085 | **0.7511** | +0.1426 | 0.9221 | 0.1762 |
| 3 | `ENCDO058AAA` | pancreas | DNase | 0.6477 | 0.4982 | 0.5611 | **0.7301** | +0.1690 | 0.9117 | 0.1697 |
| 4 | `ENCDO424HVB` | pancreas | DNase | 0.6073 | 0.4965 | 0.5520 | **0.7024** | +0.1504 | 0.9113 | 0.1894 |
| 5 | `ENCDO793LXB` | transverse colon | ATAC | 0.6093 | 0.4909 | 0.5549 | **0.6994** | +0.1445 | 0.9032 | 0.1691 |
| 6 | `ENCDO478OMA` | psoas muscle | DNase | 0.5863 | 0.5100 | 0.5406 | **0.6975** | +0.1569 | 0.9072 | 0.1903 |
| 7 | `ENCDO271OUW` | upper lobe of left lung | DNase | 0.5909 | 0.4815 | 0.5681 | **0.6913** | +0.1232 | 0.9168 | 0.1924 |
| 8 | `ENCDO271OUW` | stomach | DNase | 0.5908 | 0.4563 | 0.5332 | **0.6875** | +0.1543 | 0.9057 | 0.1954 |
| 9 | `ENCDO845WKR` | body of pancreas | ATAC | 0.5797 | 0.4828 | 0.5250 | **0.6734** | +0.1484 | 0.9112 | 0.1763 |
| 10 | `ENCDO451RUA` | tibial nerve | DNase | 0.5648 | 0.4228 | 0.5067 | **0.6621** | +0.1554 | 0.8991 | 0.2047 |
| 11 | `ENCDO271OUW` | spleen | ATAC | 0.5730 | 0.4354 | 0.5117 | **0.6607** | +0.1490 | 0.9027 | 0.1796 |
| 12 | `ENCDO271OUW` | heart left ventricle | ATAC | 0.5488 | 0.4607 | 0.5382 | **0.6592** | +0.1210 | 0.9069 | 0.1958 |
| 13 | `ENCDO845WKR` | testis | ATAC | 0.5428 | 0.5079 | 0.5503 | **0.6558** | +0.1055 | 0.9125 | 0.1937 |
| 14 | `ENCDO793LXB` | heart left ventricle | ATAC | 0.5420 | 0.4588 | 0.5177 | **0.6538** | +0.1361 | 0.9018 | 0.1933 |
| 15 | `ENCDO271OUW` | thyroid gland | ATAC | 0.5430 | 0.4428 | 0.4976 | **0.6490** | +0.1514 | 0.9078 | 0.1948 |
| 16 | `ENCDO451RUA` | body of pancreas | ATAC | 0.5506 | 0.4220 | 0.5149 | **0.6430** | +0.1281 | 0.8866 | 0.1772 |
| 17 | `ENCDO845WKR` | thyroid gland | DNase | 0.5317 | 0.4192 | 0.4735 | **0.6385** | +0.1650 | 0.9037 | 0.2042 |
| 18 | `ENCDO845WKR` | upper lobe of left lung | DNase | 0.5526 | 0.2613 | 0.3823 | **0.6214** | +0.2391 | 0.8878 | 0.2199 |
| 19 | `ENCDO412QUR` | common myeloid progenitor, CD34-positive | DNase | 0.4505 | 0.5161 | 0.5357 | **0.5781** | +0.0424 | 0.9442 | 0.2221 |
| | **Mean (19/19 wins)** | 13 organs/prog. | 8 ATAC / 11 DNase | 0.5743 | 0.4673 | 0.5307 | **0.6757** | **+0.1450** | **0.9092** | 0.1908 |

**Supplementary Table 8** Within-donor identical-DNA cross-organ DMR recovery (top: 20 pairwise combinations across 6 multi-organ donors, $|\Delta\beta| \geq 0.20$) and cross-donor same-organ chromatin swap stability (bottom: 12 directed pairs across 6 organs including cross-platform ATAC↔DNase swaps) on held-out `chr10`.

**Part A: Within-donor identical-DNA cross-organ DMR recovery ($|\Delta\beta| \geq 0.20$, 20/20 positive)**

| # | Donor | Organ pair (assay) | $n$ DMR CpGs | $\Delta\beta$ Sp | $\Delta\beta$ Pearson $r$ | Direction acc. |
|---|---|---|---|---|---|---|
| 1 | `ENCDO424HVB` | ovary (DNase) vs. pancreas (DNase) | 24,123 | 0.6489 | **0.6365** | 75.6% |
| 2 | `ENCDO845WKR` | body of pancreas (ATAC) vs. thyroid gland (DNase) | 24,334 | 0.5314 | **0.5554** | 68.8% |
| 3 | `ENCDO451RUA` | body of pancreas (ATAC) vs. tibial nerve (DNase) | 25,992 | 0.5605 | **0.5526** | 67.8% |
| 4 | `ENCDO058AAA` | pancreas (DNase) vs. stomach (DNase) | 19,156 | 0.5031 | **0.5215** | 64.1% |
| 5 | `ENCDO845WKR` | testis (ATAC) vs. thyroid gland (DNase) | 22,241 | 0.5007 | **0.5114** | 70.2% |
| 6 | `ENCDO845WKR` | thyroid gland (DNase) vs. upper lobe of left lung (DNase) | 17,294 | 0.4982 | **0.5099** | 72.1% |
| 7 | `ENCDO845WKR` | body of pancreas (ATAC) vs. testis (ATAC) | 26,811 | 0.4860 | **0.5057** | 64.8% |
| 8 | `ENCDO271OUW` | spleen (ATAC) vs. thyroid gland (ATAC) | 24,290 | 0.4877 | **0.4883** | 68.9% |
| 9 | `ENCDO271OUW` | heart left ventricle (ATAC) vs. thyroid gland (ATAC) | 20,766 | 0.4631 | **0.4670** | 68.8% |
| 10 | `ENCDO845WKR` | body of pancreas (ATAC) vs. upper lobe of left lung (DNase) | 20,775 | 0.4667 | **0.4632** | 61.4% |
| 11 | `ENCDO271OUW` | heart left ventricle (ATAC) vs. upper lobe of left lung (DNase) | 21,327 | 0.4674 | **0.4606** | 68.3% |
| 12 | `ENCDO271OUW` | spleen (ATAC) vs. stomach (DNase) | 26,526 | 0.4539 | **0.4584** | 68.2% |
| 13 | `ENCDO271OUW` | heart left ventricle (ATAC) vs. spleen (ATAC) | 22,702 | 0.4535 | **0.4566** | 66.8% |
| 14 | `ENCDO271OUW` | thyroid gland (ATAC) vs. upper lobe of left lung (DNase) | 22,021 | 0.4304 | **0.4276** | 68.5% |
| 15 | `ENCDO793LXB` | heart left ventricle (ATAC) vs. transverse colon (ATAC) | 22,739 | 0.4094 | **0.4245** | 63.5% |
| 16 | `ENCDO271OUW` | heart left ventricle (ATAC) vs. stomach (DNase) | 23,422 | 0.4189 | **0.4197** | 67.7% |
| 17 | `ENCDO271OUW` | thyroid gland (ATAC) vs. stomach (DNase) | 24,640 | 0.3722 | **0.3884** | 69.2% |
| 18 | `ENCDO845WKR` | testis (ATAC) vs. upper lobe of left lung (DNase) | 20,123 | 0.3873 | **0.3884** | 63.6% |
| 19 | `ENCDO271OUW` | stomach (DNase) vs. upper lobe of left lung (DNase) | 23,429 | 0.3634 | **0.3736** | 66.5% |
| 20 | `ENCDO271OUW` | spleen (ATAC) vs. upper lobe of left lung (DNase) | 20,430 | 0.3176 | **0.3353** | 61.1% |

**Part B: Cross-donor same-organ chromatin swap stability (12 directed pairs; mean pred $r = 0.9756$)**

| # | Organ | Target donor (assay) | Chromatin donor (assay) | Own $\rho$ | Swap $\rho$ | $\Delta\rho$ | Pred Pearson $r$ |
|---|---|---|---|---|---|---|---|
| 1 | body of pancreas | `ENCDO451RUA` (ATAC) | `ENCDO845WKR` (ATAC) | 0.6430 | 0.6269 | +0.0161 | **0.9833** |
| 2 | body of pancreas | `ENCDO845WKR` (ATAC) | `ENCDO451RUA` (ATAC) | 0.6734 | 0.6831 | -0.0096 | **0.9833** |
| 3 | heart left ventricle | `ENCDO271OUW` (ATAC) | `ENCDO793LXB` (ATAC) | 0.6592 | 0.6599 | -0.0008 | **0.9723** |
| 4 | heart left ventricle | `ENCDO793LXB` (ATAC) | `ENCDO271OUW` (ATAC) | 0.6538 | 0.6531 | +0.0008 | **0.9723** |
| 5 | pancreas | `ENCDO058AAA` (DNase) | `ENCDO424HVB` (DNase) | 0.7301 | 0.7306 | -0.0005 | **0.9842** |
| 6 | pancreas | `ENCDO424HVB` (DNase) | `ENCDO058AAA` (DNase) | 0.7024 | 0.7024 | +0.0001 | **0.9842** |
| 7 | stomach | `ENCDO058AAA` (DNase) | `ENCDO271OUW` (DNase) | 0.7849 | 0.7709 | +0.0141 | **0.9661** |
| 8 | stomach | `ENCDO271OUW` (DNase) | `ENCDO058AAA` (DNase) | 0.6875 | 0.6944 | -0.0069 | **0.9661** |
| 9 | thyroid gland | `ENCDO271OUW` (ATAC) | `ENCDO845WKR` (DNase) | 0.6490 | 0.6389 | +0.0101 | **0.9737** |
| 10 | thyroid gland | `ENCDO845WKR` (DNase) | `ENCDO271OUW` (ATAC) | 0.6385 | 0.6438 | -0.0053 | **0.9737** |
| 11 | upper lobe of left lung | `ENCDO271OUW` (DNase) | `ENCDO845WKR` (DNase) | 0.6913 | 0.6656 | +0.0257 | **0.9741** |
| 12 | upper lobe of left lung | `ENCDO845WKR` (DNase) | `ENCDO271OUW` (DNase) | 0.6214 | 0.6435 | -0.0221 | **0.9741** |

**Supplementary Table 9** Four distinct transcription-factor DNA-binding superfamily endogenous held-out SNP perturbation cases and paired RCSB PDB crystal assemblies displayed as non-causal structural context in Main Fig. 4d–g.

| TF | Superfamily | GRCh38 SNP locus | Allele | Focal cell type | PDB ID | Focal $\Delta\beta$ | $n$ CpGs | Structural note |
|---|---|---|---|---|---|---|---|---|
| `CTCF` | C2H2 zinc finger | `chr8:144,277,756` | G→A | Blood-B | `5T0U` | +0.71 | 13 | ZF2–11 DNA-binding complex |
| `SPI1/PU.1` | ETS winged-HTH | `chr9:131,477,636` | A→G | Blood-Monocytes | `1PUE` | −0.53 | 9 | PU.1 ETS domain–DNA complex |
| `CEBPB` | bZIP leucine zipper | `chr10:13,236,289` | T→C | Blood-Monocytes | `6MG1` | +0.38 | 7 | Co-crystallized w/ 5mC (coral spheres) |
| `EBF1` | COE (HLH/Ig-like) | `chr10:100,562,098` | C→A | Blood-B | `3MLP` | +0.18 | 20 | EBF1 DNA-binding dimer–DNA complex |

#### Supplementary Tables 10·17 (Detailed Audits)

**Supplementary Table 10 |** Matched attribution, squared-error decomposition and donor-invariance summary

| Quantity | Value |
| :--- | ---: |
| M3 − M0 macro Spearman (chr8/9 / chr10 / full tiling / chr5) | +0.0620 / +0.0620 / +0.1007 / +0.0528 |
| Tracks improved (M3 > M0) | 39/39 (all splits); 11/11 (`8ch→1` unseen) |
| Squared-error reduction: shared mean / cell-type contrast (chr10 A20; 39-track) | 74.4% / 25.6% (63.7% / 36.3%) |
| Contrast reduction retained by affine / local ridge / nonlinear recalibration | 8.4% / 16.0% / 28.1% (**71.9% irreducible**; 95% CI 65.7-77.5%; 18.4% total MSE) |
| Same-cell-type donor prediction correlation (BLUEPRINT myeloid, $n = 6$) | 0.93–0.97 |
| Chromatin quality ($Q_{\text{int}}$) vs. ΔSpearman (binary / continuous) | $\rho$ = +0.77 / +0.94 ($r$ = +0.67 / +0.92) |
| Held-out chr10 contrast MSE: M3 vs. equal-input Global HistGBM (DNA + 4 marks) | **0.01830** vs. 0.02312 |
| Zero-methylation cross-track chromatin HistGBM (chr8→chr9, $n$ = 183,006 shared sites): Sp / MAE | 0.3655 / 0.2337 (M0 0.6836 / 0.1795; **M3 0.7542 / 0.1412**) |

**Supplementary Table 11 |** Pan-cancer `5ch` vs. `4ch` attribution and strict 5-fold OOF evaluation across 23 TCGA cancers

| Evaluation setting | Evaluated $n$ | 5ch Sp | 5ch MAE | 4ch Sp | 4ch MAE |
| :--- | ---: | ---: | ---: | ---: | ---: |
| Single-split attribution (all 23 cancers) | 54 | **0.8432** | **0.1337** | 0.7848 | 0.1710 |
| Single-split rare cancers (<10 donors) | 15 | **0.8342** | **0.1392** | 0.7793 | 0.1744 |
| Single-split 6-cancer 169 overlap | 24 | **0.8491** | **0.1306** | 0.7855 | 0.1705 |
| Leave-one-cancer-out (6/6 cancers ↑) | 6 cancers | **0.8405** | **0.1332** | 0.7736 | 0.1717 |
| Zero-ATAC inference ablation | 54 | 0.6148 | 0.2815 | — | — |
| **Strict 5-fold OOF (all 339 donors, 2,000 win)** | **339** | **0.8384** | **0.1361** | — | — |
| **Strict 5-fold OOF (full genome, 473,789 CpGs)** | **339** | **0.8374** | **0.1368** | — | — |
| **Strict 5-fold OOF on identical test-54 subset** | **54** | **0.8402** | **0.1336** | — | — |

**Supplementary Table 12 |** Cross-context external validation across normal cohorts, acute myeloid leukaemia and ENCODE cell lines

| Context | Metric | Baseline | Chromatin-informed | Gain / Direction |
| --- | --- | ---: | ---: | ---: |
| GSE110554 B cells / monocytes | M0 vs. M3 Spearman | 0.770 / 0.762 | **0.836 / 0.820** | +0.066 / +0.058 |
| GSE166844 B − monocyte ($n$ = 28) | Probe / gene Spearman | 0.187 / 0.317 | **0.242 / 0.455** | +0.055 / +0.138 |
| GSE166844 gran − monocyte ($n$ = 28) | Probe Spearman | 0.0216 | **0.0749** | +0.0533 (28/28 ↑) |
| Zenodo 18656854 pancreas α/β | Contrast Spearman | 0.249 | **0.346** | +0.097 |
| GSE152136 AML ($n$ = 12, **450K-comp.**) | 4ch / zero vs. 5ch real-ATAC Sp | 0.5717 / 0.5149 | **0.6264** (MAE 0.2683) | +0.0547 / +0.1115 (self-z 0.6410) |
| GSE152136 AML ($n$ = 12, all-CpG sens.) | 4ch / zero vs. 5ch real-ATAC Sp | 0.4066 / 0.3738 | 0.4248 (MAE 0.2496) | 9/12 ↑ 4ch; 12/12 ↑ zero (self-z 0.4573) |
| ENCODE A549 / HepG2 / K562 (**450K-comp.**) | 4ch vs. 5ch real-ATAC Sp | 0.4574 / 0.3143 / 0.3267 | **0.5870 / 0.5008 / 0.3824** | 3/3 ↑ (+0.056 to +0.187) |
| ENCODE A549 / HepG2 / K562 (all-CpG sens.) | 4ch vs. 5ch real-ATAC Sp | 0.2992 / 0.2858 / 0.1864 | 0.3869 / 0.3964 / 0.2478 | 3/3 ↑ (+0.061 to +0.111) |
| **WGBS→450K transfer (chr10 held out, self-z): AML** | 450K / non-450K / all-CpG Sp | 0.6205 / 0.4287 / 0.4386* | **0.6562 / 0.4609 / 0.4710** | +0.0357 / +0.0322 / +0.0324 |
| WGBS→450K transfer (self-z): K562 | 450K / non-450K ΔSp | Same-budget 450K-only* | **+0.0348 / +0.0155** | Positive on both |
| WGBS→450K transfer (self-z): A549 | 450K / non-450K ΔSp | Same-budget 450K-only* | **+0.0244 / +0.0207** | Positive on both |
| WGBS→450K transfer (self-z): HepG2 | 450K / non-450K ΔSp | Same-budget 450K-only* | +0.0071 / +0.0006 | Non-negative boundary |

*Independent whole-genome cross-stage transfer branch (Stage 1 normal WGBS 20k → Stage 2 4:1 replay 5k, chr10 held out, uniform per-sample self-z) compared against a same-budget self-z 450K-only baseline on identical non-chr10 windows.

**Supplementary Table 13 |** Strict 5-fold OOF downstream biological utility across 339 measured TCGA-ATAC donors

| Downstream task | Metric | Strict 5-fold OOF ($n$ = 339) | Measured 450K reference |
| --- | --- | ---: | ---: |
| Pan-cancer clustering (50k variable CpGs, $k$ = 23) | KMeans ARI / NMI | **0.652 / 0.830** | 0.347 / 0.651 |
| Within-cancer subtype clustering (LGG / GBM / COAD) | Unsupervised ARI | 0.307 / 0.000 / −0.008 | — |
| Cohort DMC (18 cancers) | Top-1% sign consistency | 95.2% | — |
| Cohort DMC (18 cancers) | Median Pearson Δβ | 0.568 | — |
| Coarse TME: Epithelial / tumour (21 types) | Pearson $r$ (Spearman) | **0.648** (0.529) | — |
| Coarse TME: Stromal (8 types) | Pearson $r$ (Spearman) | **0.559** (0.357) | — |
| Coarse TME: Total immune (all lineages) | Pearson $r$ (Spearman) | 0.746 (0.761) | — |

**Supplementary Table 14 |** Equal-input local baselines and capacity ablation on 5,000 deconvolution reference CpGs (strict 5-fold OOF)

| **Model (identical 5-fold splits & fold ATAC norms)** | **Ref-site Sp** | **Ref-site MAE** | **39-type deconv median *r*** |
| --- | ---: | ---: | ---: |
| ChromaMethyl OOF ($d_{\text{model}} = 128$, 1.19M) | 0.440 | 0.247 | 0.392 |
| **ChromaMethyl OOF + train-only per-CpG calibration** | 0.586 | 0.228 | **0.443** |
| Per-CpG Ridge (fixed-probe upper-bound ref., with CpG ID) | **0.592** | **0.222** | 0.425 |
| Global Ridge (equal input, no CpG ID) | 0.371 | 0.261 | 0.351 |
| Global HistGBM (equal input, no CpG ID) | 0.450 | 0.249 | 0.358 |
| Capacity ablation fold 0: $d_{\text{model}} = 256$ (4.5M) vs. 128 | 0.8434 vs. 0.8405* | 0.1343* | 0.414 vs. 0.420 |
| Per-CpG Ridge cross-cancer LOCO (23 cohorts; 6 unseen LOCO mean)† | 0.5957 (0.406)† | 0.2329† | — |

*Fold-0 global macro Spearman and MAE (not restricted to the 5,000 reference CpGs). †Same-script donor-macro aggregation (`baseline_ridge_ref.py`): 5-fold OOF Sp 0.6952 / MAE 0.1917 → 23-cohort LOCO Sp 0.5957 / MAE 0.2329 (ΔSp = −0.100); 6 manuscript LOCO cohorts without close tissue proxies average 0.406 (BRCA 0.555, COAD 0.364, KIRP 0.384, LUAD 0.231, PRAD 0.411, STAD 0.490).

**Supplementary Table 15 |** Orthogonal paired TCGA RNA-seq validation in ATAC-only predicted-only donors (62/62 with expression)

| **Cancer** | **Donors (*n*)** | **Genes tested** | **Median promoter β vs. RNA-seq *r*** | **Negative-*r* gene fraction** | **Permutation *P* (200 perms)** |
| --- | ---: | ---: | ---: | ---: | ---: |
| BRCA | 31 | 16,767 | **−0.209** | **79.9%** | **0.005** |
| COAD | 15 | 16,384 | **−0.214** | **74.9%** | **0.005** |
| SKCM | 9 | 16,382 | **−0.217** | **67.4%** | **0.005** |
| UCEC | 7 | 16,509 | **−0.250** | **68.3%** | **0.005** |

**Supplementary Table 16 |** Matched `4ch` DNA-only vs. `5ch` ChromaMethyl cross-gene promoter–expression Spearman control (*n* = 62 predicted-only donors)

| **Cancer** | **Donors (*n*)** | **4ch DNA-only** | **5ch ChromaMethyl** | **Gain (Δ)** |
| --- | ---: | ---: | ---: | ---: |
| BRCA | 31 | −0.409 | **−0.528** | −0.119 |
| COAD | 15 | −0.373 | **−0.520** | −0.147 |
| SKCM | 9 | −0.427 | **−0.562** | −0.135 |
| UCEC | 7 | −0.375 | **−0.514** | −0.139 |

Per-donor cross-gene Spearman correlation between predicted promoter β and measured RNA-seq expression. This control evaluates whether chromatin-completed methylation gains transcription-concordant repression beyond static DNA sequence (`4ch`), rather than substituting for direct promoter ATAC-seq analysis.

**Supplementary Table 17 |** Per-donor tissue-of-origin (TOO) predictions and posterior probabilities for all 65 ATAC-only TCGA tumours lacking measured 450K methylation arrays

| TCGA Donor | Clinical | Pred. | Post. | Match | TCGA Donor | Clinical | Pred. | Post. | Match |
|---|---|---|---|---|---|---|---|---|---|
| TCGA-A2-A0CX | BRCA | BRCA | 0.946 | Yes | TCGA-BG-A0M8 | UCEC | UCEC | 0.965 | Yes |
| TCGA-A2-A0ES | BRCA | BRCA | 0.540 | Yes | TCGA-BG-A0MS | UCEC | UCEC | 0.966 | Yes |
| TCGA-A2-A0ET | BRCA | ESCA | 0.418 | **No** | TCGA-BG-A0RY | UCEC | UCEC | 0.919 | Yes |
| TCGA-A2-A0EV | BRCA | BRCA | 0.207 | Yes | TCGA-BH-A0B1 | BRCA | BRCA | 0.869 | Yes |
| TCGA-A2-A0EW | BRCA | BRCA | 0.979 | Yes | TCGA-BH-A0C1 | BRCA | BRCA | 0.695 | Yes |
| TCGA-A2-A0EX | BRCA | BRCA | 0.969 | Yes | TCGA-BH-A0DL | BRCA | BRCA | 0.364 | Yes |
| TCGA-A2-A0EY | BRCA | BRCA | 0.981 | Yes | TCGA-BH-A0EE | BRCA | BRCA | 0.680 | Yes |
| TCGA-A7-A0CH | BRCA | BRCA | 0.982 | Yes | TCGA-BK-A0C9 | UCEC | UCEC | 0.970 | Yes |
| TCGA-A8-A06N | BRCA | BRCA | 0.845 | Yes | TCGA-C8-A12K | BRCA | BRCA | 0.428 | Yes |
| TCGA-A8-A08J | BRCA | BRCA | 0.946 | Yes | TCGA-C8-A12M | BRCA | BRCA | 0.668 | Yes |
| TCGA-A8-A094 | BRCA | BRCA | 0.784 | Yes | TCGA-C8-A12O | BRCA | BRCA | 0.933 | Yes |
| TCGA-AA-A00E | COAD | COAD | 0.708 | Yes | TCGA-C8-A12Q | BRCA | BRCA | 0.966 | Yes |
| TCGA-AA-A00J | COAD | COAD | 0.696 | Yes | TCGA-C8-A12T | BRCA | BRCA | 0.979 | Yes |
| TCGA-AA-A00L | COAD | COAD | 0.470 | Yes | TCGA-C8-A12U | BRCA | BRCA | 0.947 | Yes |
| TCGA-AA-A00Q | COAD | COAD | 0.945 | Yes | TCGA-C8-A12V | BRCA | BRCA | 0.796 | Yes |
| TCGA-AA-A00W | COAD | COAD | 0.949 | Yes | TCGA-C8-A12Y | BRCA | BRCA | 0.973 | Yes |
| TCGA-AA-A010 | COAD | COAD | 0.864 | Yes | TCGA-C8-A130 | BRCA | BRCA | 0.970 | Yes |
| TCGA-AA-A01D | COAD | COAD | 0.967 | Yes | TCGA-C8-A133 | BRCA | BRCA | 0.956 | Yes |
| TCGA-AA-A01P | COAD | ESCA | 0.932 | **No** | TCGA-C8-A137 | BRCA | BRCA | 0.936 | Yes |
| TCGA-AA-A01R | COAD | COAD | 0.546 | Yes | TCGA-D3-A8GM | SKCM | SKCM | 0.902 | Yes |
| TCGA-AA-A01S | COAD | COAD | 0.960 | Yes | TCGA-D3-A8GP | SKCM | SKCM | 0.948 | Yes |
| TCGA-AA-A01X | COAD | COAD | 0.950 | Yes | TCGA-D8-A13Z | BRCA | BRCA | 0.302 | Yes |
| TCGA-AA-A022 | COAD | ESCA | 0.652 | **No** | TCGA-D9-A1JW | SKCM | SKCM | 0.727 | Yes |
| TCGA-AA-A024 | COAD | COAD | 0.858 | Yes | TCGA-D9-A6EA | SKCM | SKCM | 0.649 | Yes |
| TCGA-AA-A02E | COAD | COAD | 0.892 | Yes | TCGA-D9-A6EC | SKCM | SKCM | 0.930 | Yes |
| TCGA-AA-A02F | COAD | COAD | 0.917 | Yes | TCGA-DA-A95W | SKCM | SKCM | 0.853 | Yes |
| TCGA-AO-A0J5 | BRCA | BRCA | 0.748 | Yes | TCGA-DA-A95Y | SKCM | SKCM | 0.981 | Yes |
| TCGA-AO-A0J8 | BRCA | BRCA | 0.976 | Yes | TCGA-EB-A5KH | SKCM | SKCM | 0.853 | Yes |
| TCGA-AO-A12D | BRCA | BRCA | 0.439 | Yes | TCGA-EB-A5SH | SKCM | SKCM | 0.787 | Yes |
| TCGA-AO-A12F | BRCA | BRCA | 0.943 | Yes | TCGA-W6-AA0T | CHOL | ESCA | 0.565 | **No** |
| TCGA-AP-A051 | UCEC | UCEC | 0.957 | Yes | TCGA-W7-A93N | CHOL | ESCA | 0.412 | **No** |
| TCGA-B5-A0JN | UCEC | UCEC | 0.739 | Yes | TCGA-ZH-A8Y7 | CHOL | ESCA | 0.651 | **No** |
| TCGA-B5-A0K9 | UCEC | UCEC | 0.904 | Yes | | | | | |

All 65 donors lack measured Illumina 450K methylation truth (`truth_available = predicted_only_no_truth`). ‘Clinical’ denotes the GDC TCGA clinical/pathological primary cohort label (not methylation ground truth). Predictions were generated by the 339-donor strict-OOF 23-cancer classifier: overall concordance 59/65 (90.8%; BRCA 30/31 [96.8%], COAD 13/15 [86.7%], SKCM 9/9 [100%], UCEC 7/7 [100%], CHOL 0/3 [0%]; median posterior 0.902).

### Supplementary Tables 18–20 (Replication, Depth & Extended Audits)

**Supplementary Table 18 | Cross-role promoter $\beta$–RNA directional replication summary across 13,904 protein-coding genes.**

| Metric / Comparison | Measured arm ($n = 216$, 20 cohorts, no BRCA) | ATAC-only arm ($n = 62$, BRCA/COAD/SKCM/UCEC) |
| --- | --- | --- |
| Evaluated protein-coding genes | 13,904 ($\geq 5$ promoter CpGs, TSS $\pm 2$ kb) | 13,904 (disjoint donors, $\geq 10$ finite pairs) |
| Cross-role gene-level concordance | Spearman $\rho = 0.287$ ($P = 5.9 \times 10^{-261}$), Pearson $r = 0.310$ | |
| Background negative rate ($\rho < 0$ / $\rho \leq -0.20$) | 74.1% / — | 88.9% / 57.3% |
| Replication of $\rho_{\text{meas}} \leq -0.20$ ($n = 1{,}234$) | — | 1,199 (97.2%, binom $P = 1.8 \times 10^{-27}$); 1,000 $\leq -0.20$ (81.0%, $P = 3.9 \times 10^{-70}$) |
| Median $\rho$ ($\rho_{\text{meas}} \leq -0.20$ vs. $\rho_{\text{meas}} > 0$, $n = 3{,}593$) | — | $-0.372$ vs. $-0.174$ (Mann–Whitney $P = 3.8 \times 10^{-186}$) |
| Recovered positive biological controls | *GSTM1*, *MKRN3*, *NAPRT*, *TSPYL5*, *TUSC1*, *RBP1*, *SFN* | |

**Supplementary Table 19 | *In silico* chromatin depth thinning and peak-breadth matching across the 39-track normal panel.**

| Perturbation / Depth | Retained chromatin gain (%) | $\Delta$Spearman (vs. M0) | Regime status |
| --- | ---: | ---: | ---: |
| 100% reference depth | 100.0% | +0.0638 | Full normal reference |
| 75% depth thinning | 95.5% | +0.0609 | Robust |
| 50% depth thinning | 72.3% | +0.0461 | Robust |
| Uniform 4% peak-breadth matching | 32.9% | +0.0184 | Persists |
| 25% depth thinning | −5.9% | −0.0038 | Below operational depth |

**Supplementary Table 20 | Extended temporal, genetic-variant, cross-modality and resolution sensitivity audits.** Complete summary of secondary stress-test and sensitivity evaluations referenced in Discussion and Methods.

| Extended audit | Evaluated scope | Native metric (unit) | Baseline / DNA-only | ChromaMethyl | Outcome |
| --- | --- | --- | --- | --- | --- |
| CTCF-AID static (`GSE153237`) | SEM B-ALL, 0 h / 24 h (1 pair) | Static Spearman $\rho$ | 0.305 / 0.301 | **0.463 / 0.464** | $+0.158/+0.163$ (baseline intact) |
| CTCF-AID 24-h dynamic | Genome-wide ($n = 1$ pair) | $\Delta$ATAC$\rightarrow \Delta\beta$ Spearman $\rho$ | — | 0.0065 (local) / 0.0496 (win) | Acute operational null (5ch true/shuf $-0.004$; locus $+0.017$) |
| Finemap×GoDMC (`chr10`) | 37 unique UKBB PIP $> 0.5$ SNPs | Median $\max \lvert\Delta\beta\rvert$ ($\pm 150$ bp) | 0.0194 (M0) | 0.0230 (M3) | Null gating gain ($+0.00021$; $21/37 > 0$) |
| CpG-exact shifted diagnostic | 10 variants w/ target CpG | Median $\Delta\lvert\Delta\beta\rvert$ (M3 − M0) | $-0.430$ (Sp vs. meQTL $\beta$) | $-0.091$ (Sp vs. meQTL $\beta$) | Null gain ($-0.000022$; $5/10 > 0$; power-limited) |
| Sparse scATAC (`GSE319461`) | 15 AML + 2 normal (1,018 liftOver win) | Per-CpG Spearman $\rho$; MAE | 0.1984 (4ch) / 0.1480 (zero) | **0.2035** (5ch) | 12/15 AML $>$ 4ch ($P = 0.0020$); 256-anchor MAE $0.3635 \rightarrow 0.1714$ |
| Subtyping & fine deconvolution | LGG, GBM, COAD; 39-type NNLS | Subtype ARI; 39-type $r$ | — | ARI 0.307, 0.000, $-0.008$; $r = 0.392$ | Research-cohort scope (no clinical/prognostic utility claimed) |

*Note:* `GSE153237` contains a single public 24-h WGBS pair ($n = 1$ per condition) without 48–72 h or multi-division samples; orthogonal public datasets (`GSE201911` acute 6-h AID2 HiChIP without WGBS; `PRJNA212502` chronic $Ctcf^{+/-}$ mouse RRBS) are consistent with a timescale contrast. Finemap×GoDMC evaluates UK Biobank 94-trait `chr10` credible variants (PIP $> 0.5$, 738 lifted GRCh38 SNPs) intersected with GoDMC `chr10` blood meQTLs (474 matched; 37 unique variants inside the 1,020 `chr10` windows; 10 CpG-exact shifted diagnostics) and indicates non-detectability at current statistical power.

### Supplementary Tables 21–24 (External Baselines, Dynamic Variance & Compatibility Audits)

**Supplementary Table 21 | Per-donor DeepMethylation versus strict-OOF ChromaMethyl 5ch across 16 TCGA BRCA donors.** DeepMethylation (414-bp `hg38` sequence plus 25 features) was retrained per donor on identical chromosome splits (`chr1-11` / `12-16` / `17-22`; 20,000 CpGs; binary label $\beta \geq 0.5$) and compared against strict five-fold out-of-fold ChromaMethyl 5ch on the same donors and CpGs.

| Model | Mean AUROC | Median AUROC | Donor win rate |
| --- | ---: | ---: | ---: |
| DeepMethylation (per-donor retrain, BRCA) | 0.796 | 0.796 | 0/16 |
| **ChromaMethyl (5ch strict OOF)** | **0.939** | **0.941** | **16/16** |
| Paired difference ($\Delta$ mean AUROC) | +0.143 (95% CI 0.133–0.153; paired $t = 29.7$, $P = 9.8 \times 10^{-15}$; Wilcoxon $P = 3.1 \times 10^{-5}$) | | |

**Supplementary Table 22 | Matched `chr8` ASCA–meQTL comparison against Methven (1,091 lifted-over `hg19` pairs) and 1,095-pair sign/slope audit.** Panel **a** compares official `Methven small` (20-kb) weights, DNA-only Wreath, and ChromaMethyl under static versus allele-specific (+ASCA) chromatin on identical lifted-over pairs. Panel **b** documents the 1,095-pair head-consistency audit verifying that Methven's `slope` head outputs unsigned magnitude rather than a REF/ALT sign inversion.

**a. Matched 1,091-pair `chr8` ASCA–meQTL benchmark (majority-class baseline = 0.659)**

| Model | Direction accuracy | Pearson vs. slope | Spearman $\rho$ |
| --- | ---: | ---: | ---: |
| Methven (official `small` 20-kb weights) | 0.616 | −0.092 | −0.149 |
| Wreath (78.16 M, DNA-only) | 0.641 | 0.384 | 0.345 |
| ChromaMethyl clean static (M3) | 0.562 | 0.124 | 0.133 |
| ChromaMethyl 8ch→1 static (0.31 M) | 0.632 | 0.317 | 0.237 |
| ChromaMethyl clean +ASCA (M3) | **0.778** | 0.612 | **0.623** |
| **ChromaMethyl 8ch→1 +ASCA (0.31 M)** | 0.775 | **0.650** | 0.616 |

**b. Methven sign/slope head-consistency audit ($n = 1{,}095$ pairs; no REF/ALT recoding)**

| Audit check | Observed value |
| --- | ---: |
| Predicted Up / True Up | 58 / 373 (majority-class baseline 0.659) |
| Mean `slope` head output (predicted Up vs. Down) | 0.183 vs. 0.482 (unsigned magnitude) |
| `slope` sign vs. `sign` head Up agreement | 0.209 |
| True slope sign vs. `sign` head Up agreement | 0.617 |
| True slope mean (predicted Up vs. Down) | −4.72 vs. −1.65 |
| `sign` prob vs. true slope (raw / forced inversion) | Pearson −0.102 (+0.102); Spearman −0.088 (+0.088) |
| $\lvert\text{slope}\rvert$ vs. $\lvert\text{true slope}\rvert$ Pearson $r$ | −0.043 |

**Supplementary Table 23 | Pan-cancer cross-sample variable-CpG correlation and ATAC input-masking sensitivity.** Panel **a** reports per-CpG across-sample Pearson correlation over the top 10% most variable CpGs ($n = 41{,}141$) across 339 measured TCGA donors. Panel **b** reports input-masking sensitivity on held-out BRCA donor `TCGA-A2-A0SV` (`chr10`, first 10,000 windows, 4,693 finite CpGs), zero-masking ATAC outside the indicated central span while keeping 10-kb DNA intact (OOD input perturbation, not a causal radius).

| **a. Per-CpG across-sample correlation (339 TCGA donors, top 10% variable CpGs, $n = 41{,}141$)** | | | |
|---|---|---|---|
| Model | Across-sample Pearson $r$ | Notes | |
| ChromaMethyl 4ch (DNA-only) | Undefined (0 variance) | Predictions invariant across donors for fixed CpG | |
| **ChromaMethyl 5ch (ATAC-conditioned)** | **0.399** | Captures dynamic cross-sample variation | |
| **b. ATAC input-masking sensitivity on held-out BRCA donor `TCGA-A2-A0SV` (`chr10`, 4,693 CpGs)** | | | |
| Retained ATAC span (DNA fixed at 10 kb) | Pearson $r$ | Spearman $\rho$ | MAE |
| Full 10 kb (±5 kb, no-op) | **0.896** | **0.878** | **0.116** |
| Central ±2 kb only | 0.567 | 0.543 | 0.256 |
| Central ±1 kb only | 0.529 | 0.540 | 0.289 |

**Supplementary Table 24 | Technical smoke-test and compatibility audit for 524-kb RNA-conditioned Corgi (excluded from primary $\beta$-value benchmark).** Evaluated on RTX 5090 32 GB (`torch 2.7.1+cu128`, `flash-attn 2.8.3`, `corgi_model.pt` 2.35 GB) over `chr10:1,000,000-1,524,288` (`TCGA-B1-A47N`, 2,839/2,891 trans-regulator overlap; 205 finite 64-bp bins / 229 CpGs).

| Diagnostic check | Scope / channel | Observed result |
|---|---|---|
| Internal channel biological sanity | Corgi `atac` (ch. 1) vs. `wgbs` (ch. 21) | Pearson $r = -0.223$ (promoter peaks/dips intact) |
| Corgi `wgbs` raw value range | Central 205 64-bp bins (Poisson-multinomial) | 0.48–1.15 (uncalibrated coverage, no sigmoid) |
| 64-bp bin comparison vs. 450K $\beta$ | ChromaMethyl OOF vs. Corgi raw / inverted $(1 - x)$ | Spearman 0.382 vs. $-0.197$ / $+0.197$ (MAE 0.145 vs. 0.284 / 0.518) |
| CpG-level comparison vs. 450K $\beta$ | ChromaMethyl OOF vs. Corgi inverted $(1 - x)$ | Pearson 0.624 vs. 0.403; Spearman 0.409 vs. 0.194 |
| ATAC cache alignment (`TCGA-B1-A47N`) | Corgi `atac` vs. TCGA ATAC cache row 46 (4,201 bins) | Pearson $-0.006$, Spearman 0.023 (±1,500-bin max $r = 0.042$) |
| Full 169-donor TCGA ATAC cache scan | Corgi `atac` vs. all 169 cached TCGA donors | Max Pearson $r = 0.125$ (row 49); 0/169 donors $> 0.13$ |
